# Orthopoxvirus in a Bronze Age human

**DOI:** 10.64898/2026.12.17.774904

**Authors:** Jackson Emanuel, Barbara Mühlemann, Lasse Vinner, Derek J. Smith, Christian Drosten, Eske Willerslev, Martin Sikora, Terry C. Jones

## Abstract

We reconstruct an orthopoxvirus (OPV) genome, OPV-RISE254, using sequencing data obtained from a ∼4,000 year old human bone, originating from a Middle Bronze Age settlement in modern Hungary. OPV-RISE254 is phylogenetically intermediate between ectromelia virus (ECTV), the causative agent of mousepox, and two OPVs recently identified in Italy. Similar to the phylogenetically basal Italian viruses, OPV-RISE254 has at least 37 intact genes that are absent, fragmented, or truncated in ECTV. The higher number of active genes compared to ECTV and the lack of a human-like APOBEC3 genome editing pattern argue against long-term specialization in either a rodent or human host. OPV-RISE254 is currently the earliest OPV infection detected in any animal, pre-dating the earliest known variola virus infections by ∼2,500 years.

## Introduction

Among the 13 member species of the orthopoxvirus (OPV) genus, only two are known to regularly infect and transmit between humans: variola virus (VARV) and monkeypox virus (MPXV), the causative agents of smallpox and mpox, respectively. Several others have caused spillover infections in humans, including vaccinia virus (VACV), cowpox virus (CPXV), camelpox virus, Akhmeta virus, OPV-Abatino, and Borealpox virus (formerly known as Alaskapox virus and AK2015) (*1–5*). Serological and experimental evidence suggests that wild rodents are natural reservoirs for a variety of orthopoxviruses, including MPXV, CPXV, Akhmeta virus, OPV-Abatino, and Borealpox virus (*1*, *6–10*).

Ectromelia virus (ECTV) forms a clade within the OPV genus. First identified in 1930, ECTV is the causative agent of mousepox, and frequently leads to high mortality in colonies of laboratory mice (*11*). For several decades, the virus was only found in such settings, and was subject to research prohibitions in the United States from 1954 until around 1980 due to concerns regarding laboratory contamination (*12*, *13*). The only known wild isolates of ECTV were obtained from a field mouse (likely *Mus musculus domesticus* or *M. musculus musculus*) in Krefeld, Germany in 2008 (*14*) and a wild rat (*Rattus rattoides*) in Guangdong province, China in 2009 (*15*). Human infection with ECTV has been suggested in the context of seasonal erythromelalgia outbreaks in China (*16–18*), but this remains unconfirmed (**Supplementary text**). The two OPVs genetically most similar to ECTV fall phylogenetically between CPXV and ECTV. These were isolated from samples from a macaque sanctuary in Lazio, Italy in 2015 (NC_055231.1; here OPV-Abatino) (*7*, *19*) and from a domestic cat in Tuscany, Italy in 2017 (sample ID Italy_09/17; here OPV-Tuscany) (*20*). Tonkean macaques and the cat infected in the Italian cases exhibited severe disease and skin lesions. Additionally, in 2005 and 2007, two cat-to-human OPV infections in Friuli, Italy, were reported, although only sequences from two genes are available (*21*).

In an earlier study we screened high-throughput shotgun sequencing data from skeletal and dental remains of 1,867 humans living in Eurasia and the Americas between ∼31,630 and ∼150 ya for the presence of VARV (*22*). One individual (RISE254), recovered from the Bronze Age Százhalombatta-Földvár Tell settlement in modern Hungary, had sequencing reads with high nucleotide (nt) identity against ECTV. Archeological evidence and calibrated 14C dating indicates that RISE254 died ∼4,000 years ago, around the beginning of the Vatya culture (present in the region from ∼4,000 to 3,500 years ago) (*23*). The RISE254 postcranial bone was recovered in the absence of a skeleton or other sample material, so no information regarding possible skeletal pathology could be obtained. The endogenous genome DNA showed that RISE254 was male, though his age at the time of death is unknown (*23*). RISE254 was also infected with Hepatitis B virus (*24*).

Here we describe the near-complete OPV genome sequence (OPV-RISE254) recovered from RISE254, providing evidence that an ancient OPV, with a profile of intact genes most similar to modern OPV-Abatino and OPV-Tuscany, was capable of causing human infection. The genome provides a calibration point for the dating of the most-recent common ancestor of modern ECTV and raises questions about gene content and host specialisation of orthopoxviruses.

## Results

In an earlier study, we performed whole-genome sequencing (WGS) on two libraries prepared from separate DNA extractions of RISE254 sample material (*23*). The 345,232,260 DNA sequencing reads (**table S1**) were matched against the viral genomes from the National Center for Biotechnology Information (NCBI) RefSeq collection using Bowtie2 (version 2.5.5) (*25*). This revealed 4,085 reads whose best match was CPXV Brighton Red (at that time NC_003663.1) and, surprisingly, 4,077 reads whose best match was the ECTV reference sequence (ECTV-Moscow; NC_004105.1).

Given the rodent host-specificity of ECTV, we suspected the matching OPV reads might stem from sample contamination, either due to wild rodent activity before the sample was collected or due to laboratory contamination during DNA isolation. We thus screened reads from both original WGS libraries for matches against all 18,211 mitochondrial DNA (mtDNA) sequences from NCBI, a collection which includes mtDNA genomes from at least 360 rodent species from 146 genera (**Supplementary materials**). No rodent-specific mtDNA was found. Library 1 yielded 859,795 reads that best matched *Homo sapiens* mtDNA, covering 99% of the mtDNA genome with median and mean coverage depths of 2,169 and 3,748 respectively (**table S2**). Library 2 yielded 105 reads best-matching the *Homo sapiens* mtDNA genome, covering just 26% of the genome (**table S3**). To additionally confirm the absence of rodent DNA, we screened for reads matching the nuclear genome of humans and those of four rodents: house mouse, brown rat, red squirrel, and bank vole (**Supplementary materials**). The count of reads exclusively matching any of the rodent genomes were consistently at least 126x lower than those exclusively matching the human genome. Among reads matching both the human genome and one or more rodent genomes, the number matching the rodent genome better than they matched with human was a factor of 60 lower (**table S4**), and these were likely off-target matches (see **Discussion**).

Capture libraries enriched for a broad range of viral genome sequences produced from the original sequencing libraries were also available (*24*) (**Supplementary materials**). The combined sequence data from the original and the viral capture libraries comprised 430,536,322 reads. bowtie2 was used to match reads against a selection of 31 OPV genomes (**Supplementary materials**, **table S5**). Importantly, the selection includes the OPV-Abatino genome, published in 2023, subsequent to our initial ECTV finding. The original WGS reads contained 15,958 matches (4,381 when deduplicated by sequence), corresponding to 0.005% of the WGS reads. The full set of RISE254 reads, including from capture, resulted in 1,414,236 matches (129,425 when de-duplicated by sequence), corresponding to 1.639% of all reads from capture and 0.329% of reads overall. Reads best matched OPV-Abatino with alignment scores that were generally better than those for the same reads against the ECTV-Moscow or CPXV-BR references.

Given a sufficient number of reads, a *sine qua non* for claims of ancient DNA authenticity is the presence of a characteristic DNA damage pattern due to DNA deamination. This pattern was clear in RISE254 sequencing reads matching both the human mtDNA and host genomes (**fig. S1A, S1B**). When aligned against the final OPV-RISE254 consensus (described below), the 1,389,479 matching reads showed a clear damage pattern at the 5’ but not the 3’ end (due to viral DNA molecules having lengths typically exceeding the 75-80 nt read length) (**fig. S1C**). Corresponding DNA insert length distributions are shown in **figs. S1D, S1E**, and **S1F**.

### Obtaining an OPV-RISE254 consensus genome

To obtain an OPV-RISE254 consensus, we used an iterative approach. In each iteration, a consensus was called following a mapping of all FASTQ reads against the reference from the previous iteration, with OPV-Abatino used as the reference in the first iteration. Three iterations were required for convergence (**Supplementary materials**). We checked all reads matching CPXV-BR beyond those matching OPV-Abatino to check whether any regions of the CPXV-BR genome were additionally matched. Interestingly, RISE254 reads well matched the inverted terminal repeat (ITR) sequences at both termini of the CPXV-BR genome. Therefore, a composite OPV-RISE254 consensus was arrived at, based on ∼9,000 nt of CPXV-BR ITR-matching sequences at either end of the genome and a 207,122 nt core from the iterated consensus based on the OPV-Abatino reference. Other than the ITR regions, there were 335 reads that matched CPXV-BR that did not match our OPV-RISE254 consensus. We confirmed that the majority of these reads (276/335; 82.4%) did not match any gene present in CPXV-BR but not in OPV-Abatino, instead they matched intergenic regions (**table S6**). Following the above steps, all FASTQ reads were mapped to the iterated consensus sequence and the mapping was carefully inspected manually, ensuring that soft-clipped read regions were appropriately mapped, including in low-complexity regions. This resolved clearly incorrect all-N regions (i.e., spanned by matching soft-clipped reads) due to the reference alignment, and a small number of ambiguous nt calls were adjusted as a result. The iterated OPV-RISE254 consensus genome was thus consolidated from an original length of 225,176 nt (including 9,493 ambiguous calls) to a length of 224,239 nt (with 9,062 ambiguities), suggestive of approximately 96% genome coverage. This consensus was used for all subsequent genetic and phylogenetic analysis.

The OPV-RISE254 consensus was annotated using the orthopoxvirus gene (OPG) nomenclature of Senkevich et al. (*26*), resulting in 231 annotated putative ORFs, of which 211 could be assigned to one of the 216 reference OPGs. The remaining 20 ORFs, mostly redundant ITR copies, matched no reference OPG. As expected, synteny was strictly preserved across the OPGs, except in the ITR regions, where the existence of paralogs introduced some degree of ambiguity.

### Screening SRA for additional ECTV genomes

To identify additional genomes related to OPV-RISE254, we used Logan Search (*27*) to search for previously undetected ECTV/Italian OPV/OPV-RISE254-like virus genome sequences in the Sequence Read Archive (SRA) (*28*). Details regarding the query sequences, which were selected in an effort to exclude CPXV-BR hits, are provided in **table S7**. ECTV-matching reads were found in BioProject PRNJA996898, which comprises a collection of human lung carcinoma samples from Shanghai Chest Hospital from 2023. ECTV-matching reads were subsequently mapped (using bowtie2 with the --very-sensitive-local option) to a database made from the ECTV-ERPV (JQ410350.1) reference and a consensus was called using iVar (*29*). All PRNJA996898 reads were matched against the NCBI mtDNA database, confirming the absence of rodent mtDNA (**table S8**), with overall species matches similar to those of RISE254 (**table S2**).

### Recombination analysis

We performed recombination analysis of OPV-RISE254 with RDP5 (*30*). Although 29 putative recombination events were identified, RDP5 states that it cannot be excluded that they arose from evolutionary processes other than recombination and the recombinant sequence may have been misidentified (i.e. one of the identified parents may have itself been the recombinant) (**table S9**).

### Phylogenetic analysis

Thirty-one OPV genomes, including three closely-related CPXV sequences (*31*), CPXV-BR, the Italian OPV, 13 ECTV sequences, and a broad range of other Old and New World OPV was selected for comparison with OPV-RISE254 (**table S5**). Aligned using MAFFT (*32*), the OPV-RISE254 full genome best matches OPV-Tuscany (96.4% nt identity) and then OPV-Abatino (93.4%), and matches ECTV genomes with nt identities of ∼87–89%. A well-conserved 102kb region from the center of the alignment, spanning OPG 48 to OPG 151, was extracted for phylogenetic inference, as in Smithson et al. (*33*). In that central 102 kb region, OPV-RISE254 best matches the ECTV sequences (∼90%) with the Italian OPVs matched slightly less well (∼98.5%) (**table S10, Digital supplement**). Subsequent phylogenetic analysis was conducted both on the 102kb core genome region and the whole genome using IQ-TREE (*34*) v.3.1.3 (**Supplementary materials**). Nucleotide substitution models with the highest Bayesian information criterion (BIC) scores were identified using ModelFinder (*35*) (**table S11**). Using both the 102kb core genome region and the full genome, maximum likelihood phylogenetic analyses placed OPV-RISE254 sequence as a sibling of ECTV, with the two forming a sister clade to OPV-Abatino (**Fig. 1, S2**). We also inferred maximum likelihood phylogenetic trees based on the available partial sequences (OPG 185) of the Friuli OPVs (ITA1_PG and ITA2_BC). The two sequences are placed basal to the ECTV/OPV-RISE254/OPV-Abatino/OPV-Tuscany clade (**fig. S3**). ECTV-Shanghai grouped closely with the other Asian-lineage ECTVs in all trees.

**Figure 1.**
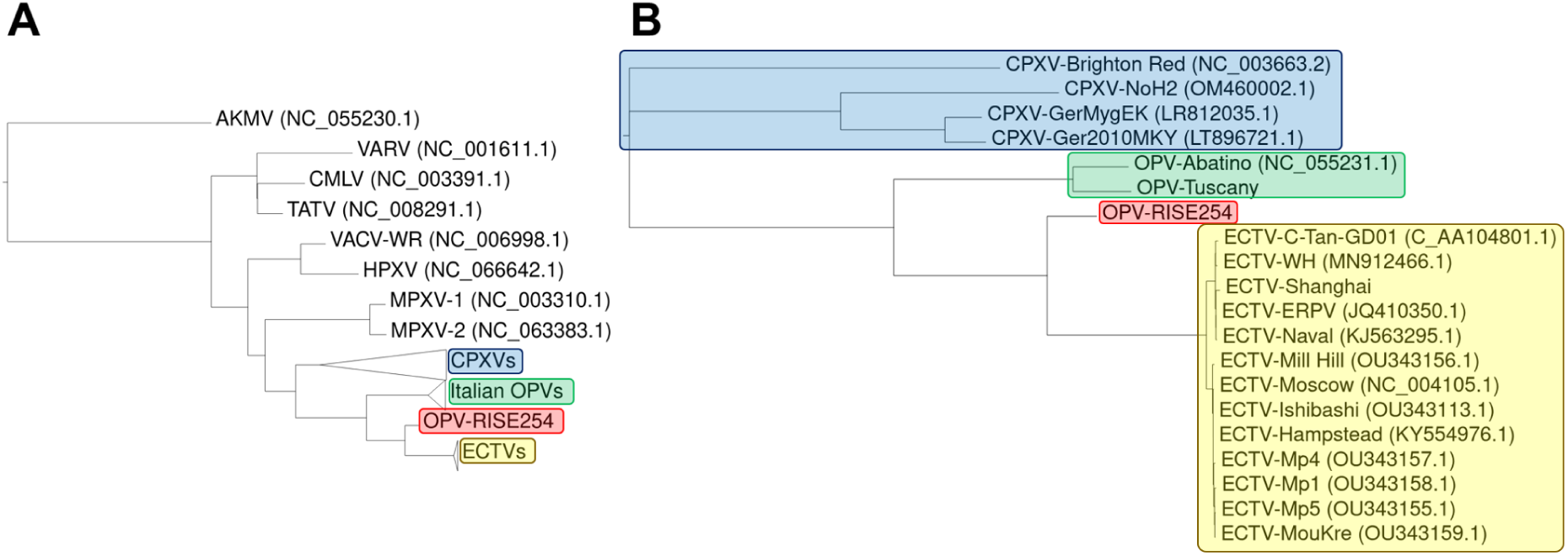
Maximum likelihood phylogenetic trees showing the placement of OPV-RISE254 consensus sequence within the Old World OPVs. OPV-RISE254 is intermediate between the Italian OPVs and the ECTV clade. Two phylogenies are presented: one comprising all the Old World OPVs in **table S5**, rooted on Akhmeta virus (AKMV) (A); one comprising CPXVs, ECTVs, Italian OPVs, and OPV-RISE254 only (B). The phylogenies were constructed with IQ-TREE (v.3.1.3), using the K3Pu+F+R3 substitution model as identified by ModelFinder. Highlighted are the Italian orthopoxviruses (green), OPV-RISE254 (red), ECTVs (yellow), and CPXVs (blue). Within the phylogeny in B, all branches outside the ECTVs have 100/100 SH-aLRT/UFBoot support values, indicating that tree topology around OPV-RISE254 is well-defined. These phylogenies are based on the 102kb central genome region, spanning OPG 48 to OPG 151.

### Gene loss analysis

Among OPVs, host specialisation may be associated with a reduction in active genes, caused by inactivating mutations affecting ORF integrity or genomic deletions. We therefore analysed the gene status of OPV-RISE254. All Old World OPVs in **table S5** were included in this analysis, except for ECTV-C-Tan-GD01, which lacked an annotated genome. BRPV (MN240300.1) and VACV-MVA (U94848.1) were additionally included. Gene status was verified according to the criteria of Hendrickson et al. (*36*) using the 216 reference OPGs specified in Senkevich et al. (*26*), which include two suffixed genes, OPG 10a and 188a. OPV-RISE254 has 191 intact OPGs, 12 with uncertain status due to missing sequencing coverage of either the start or stop codon (OPG 2, 6, 16, 17, 36, 68, 159, 184, 198, 211, 212, and 213), and 13 apparent inactivations (OPG 7, 10a, 11, 21, 30, 44, 47, 183, 194, 203, 207, 208, 214). Inactivation of OPGs 21 and 203 is however only supported by single sequencing reads. The intact gene count of OPV-RISE254 is intermediate among the OPVs (**Fig. 2**). For comparison, OPV-Abatino, ECTV-Moscow, and VARV have 206, 172, and 159 intact OPGs, respectively. An overview of the OPG status in OPV-RISE254, OPV-Abatino, OPV-Tuscany, selected ECTVs, and VARV is given in **Fig. 3**. A Venn diagram categorizing inactivations in OPV-RISE254, ECTV strains, and VARV is given in **Fig. 4**. Details regarding individual OPG status for all 29 OPVs (including the OPVs in **table S5** with the exception of three New World OPVs which exhibited greater divergence) are available in **Digital supplement** data files.

**Figure 2.**
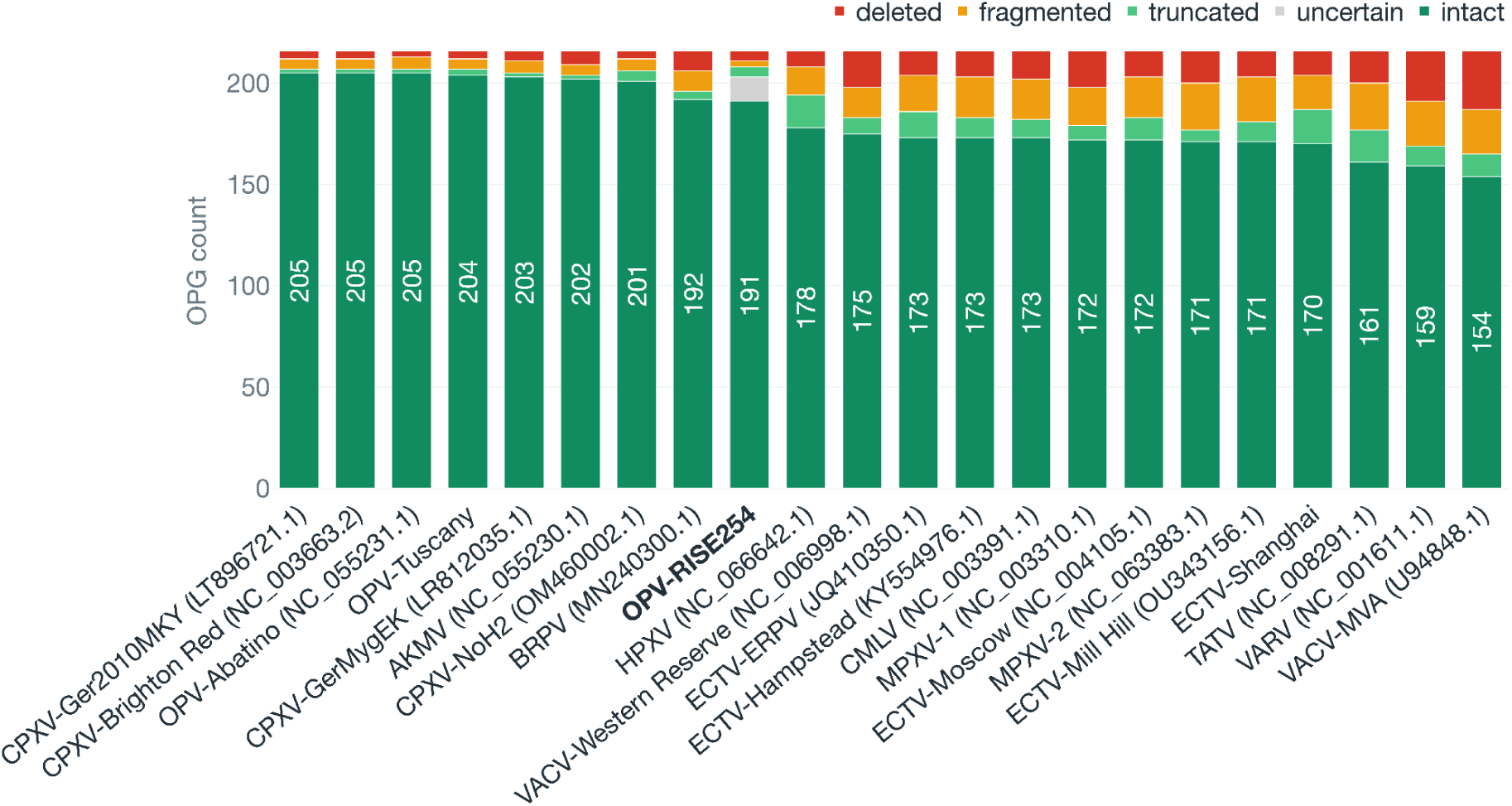
Gene loss profile of the Old World OPVs. Although OPV-RISE254 is monophyletic with ECTV, it retains a higher number of intact genes. Gene status was evaluated as intact, truncated (intact 5’ end, but <80% length of the reference OPG), fragmented (disrupted 5’ end or frameshift mutation), or deleted (absence of a putative homolog), according the the criteria specified in Hendrickson et al. (*36*) using the 216 reference OPGs specified in Senkevich et al. (*26*). Due to incomplete sequencing coverage of OPV-RISE254, the status of certain genes could not be verified and were marked uncertain.

**Figure 3.**
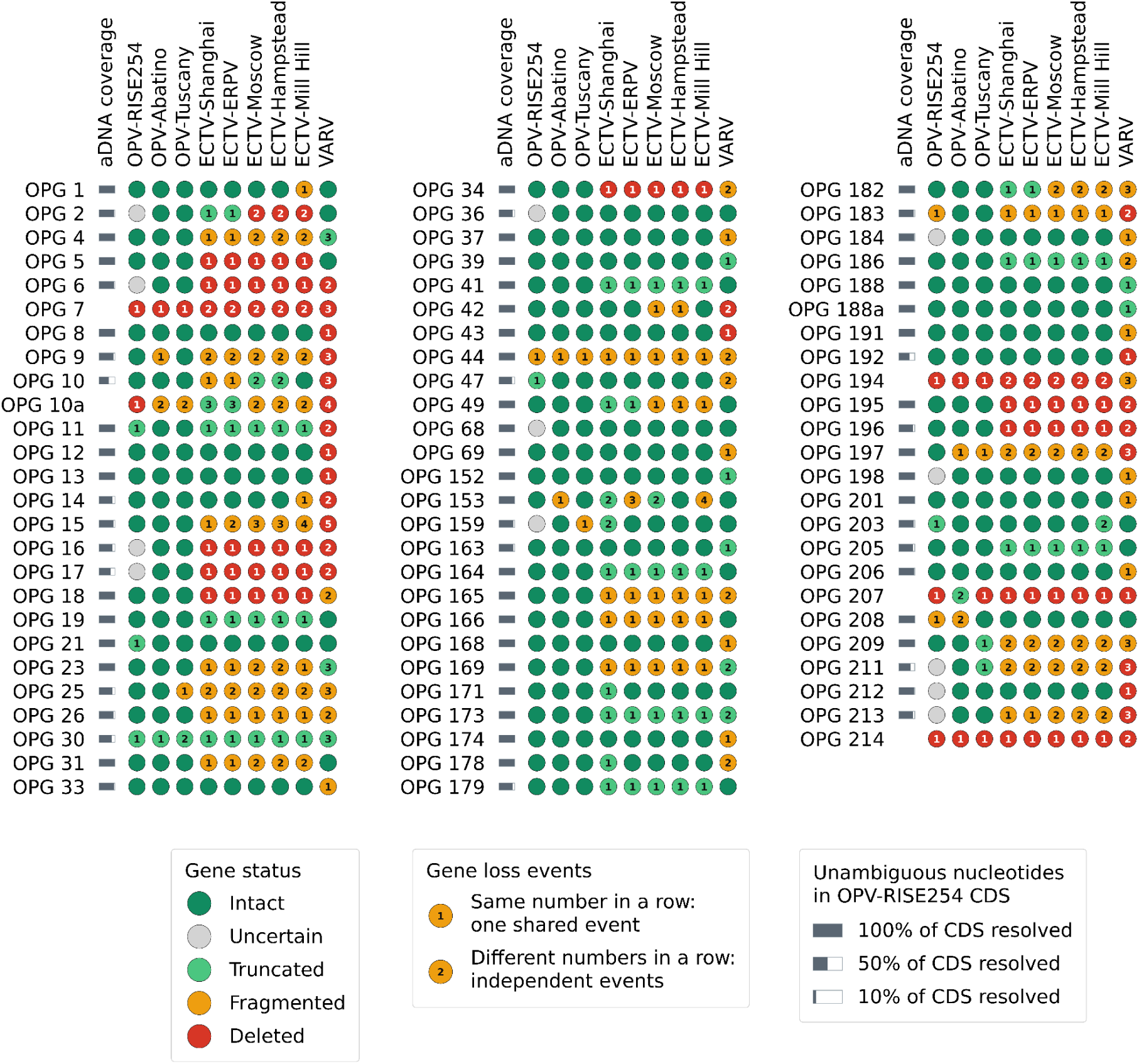
Gene status in OPV-RISE254. Gene status was evaluated as intact, truncated (intact 5’ end, but <80% length of the reference OPG), fragmented (disrupted 5’ end or frameshift mutation), or deleted (absence of a putative homolog), according the the criteria specified in Hendrickson et al. (*36*) using the 216 reference OPGs specified in Senkevich et al. (*26*). Due to incomplete sequencing coverage of OPV-RISE254, the status of ten genes could not be verified and were marked uncertain. Sequencing coverage is defined by the fraction of unambiguous nucleotide characters in the CDS of the OPV-RISE254 consensus with regard to the length of the OPV-RISE254 CDS or, in cases where a start or a stop codon could not be identified, the OPG CDS reference. Independent losses within single genes are indicated numerically. Note that OPGs 89, 104, 152, and 175, categorized as inactivated in ECTV in Fig. 4, are not marked as inactivated here because those inactivations are found in ECTV strains not included above. OPGs intact among all depicted viruses were omitted from this figure.

**Figure 4.**
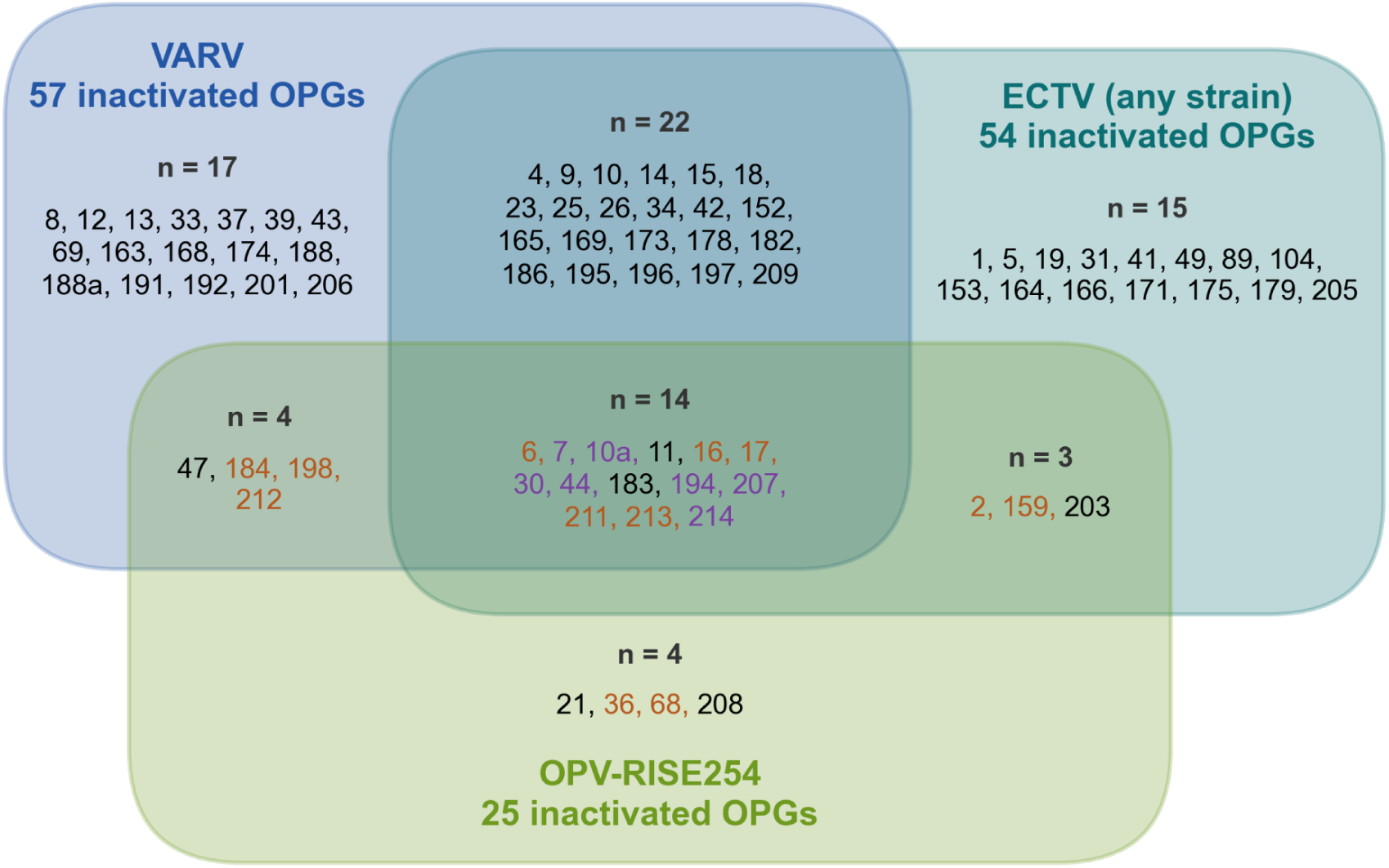
Gene inactivations in OPV-RISE254, ECTV, and VARV. The Venn diagram shows the specificities and commonalities of inactivated genes, with their counts and OPG numbers, where inactivation is defined by having a “deleted,” “fragmented,” “truncated,” or “uncertain” status according to the criteria in Hendrickson et al. (***36***). Inactivations in any strain of ECTV are included because an activation in even one strain indicates that a gene is dispensable in at least one ECTV context. Brown OPG numbers indicate inactivations that are uncertain in OPV-RISE254. Purple OPG numbers indicate inactivations presumably already present in the most-recent common ancestor of OPV-Tuscany, OPV-Abatino, OPV-RISE254, and ECTV. Note that OPGs 89, 104, 152, and 175, categorized as inactivated in ECTV, are not marked as inactivated in Fig 3. because the inactivations are found in ECTV strains not included in that figure.

ECTV-Shanghai was annotated using the ECTV-Moscow genome as a reference and 170 intact OPGs were identified. OPG status in ECTV-Shanghai is largely identical to ECTV-ERPV, with the exception of OPG 159, 171, and 178, where ECTV-Shanghai has unique truncations (**Fig. 3**).

### Substitution rate and tMRCA

Using TempEst (v1.5.3), a clear temporal signal could be observed using regression of root-to-tip distances in the maximum likelihood tree and sampling dates (**fig. S4**). To evaluate the nt substitution rate and estimate time to the most recent common ancestor (tMRCA) of relevant OPV clades, a series of Bayesian Evolutionary Analysis Sampling Trees (*37*) (BEAST2, v.2.7.7) runs were performed using four sets of MAFFT-aligned OPV genome cores as input: ECTVs, Italian OPVs, and OPV-RISE254; ECTVs and Italian OPVs; ECTVs and OPV-RISE254; ECTVs only (**Supplementary materials**). Both Bayesian skyline and coalescent constant population models were considered. For comparison, runs were performed with high (σ=1.5) and low (σ=1.0) standard deviations for the clock rate prior. Posterior clock rates varied somewhat depending on the set of sequences examined, but did not substantially change depending on the population model or the clock rate prior standard deviation that was used.

As expected, the inclusion of OPV-RISE254 significantly narrowed the 95% highest density posterior interval (HDPI) of the clock rate and tMRCA, as the inclusion of an ancient sample greatly constrained the range of possible clock rates. Among all sequence sets and parameters tested, clock rate 95% HDPIs were between 4.64E-7 and 2.17E-6 substitutions per site per year, and 95% HDPIs for the tMRCA of the ECTV clade ranged from 167 to 640 years ago. The tip-dated maximum clade credibility (MCC) tree from the Bayesian skyline and high standard deviation clock rate prior model is depicted as an example (**Fig. 5**). Other BEAST output, including MCC trees and key posterior values are presented (**fig. S5, S6; table S12; Digital supplement**).

**Figure 5.**
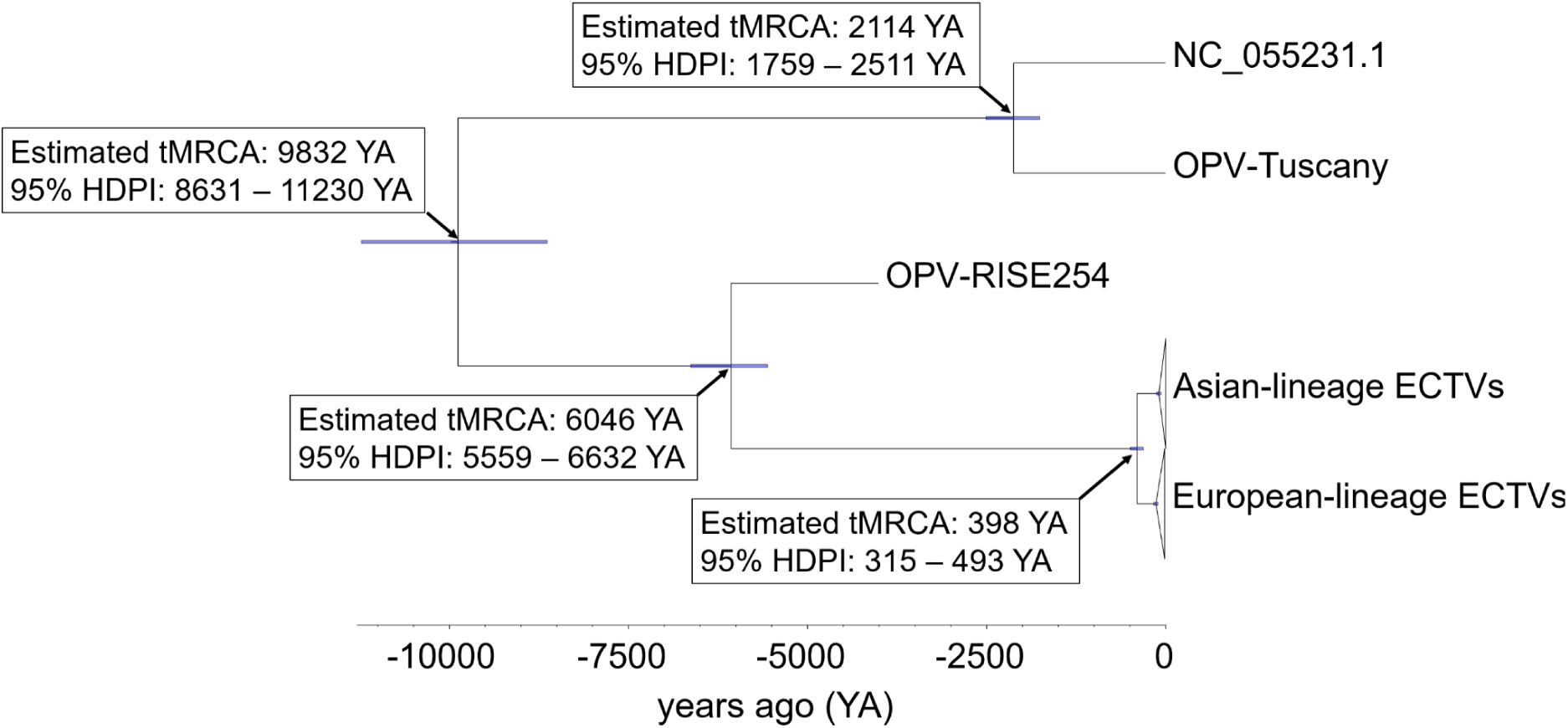
Phylogenetic tree showing divergence times between key OPV lineages estimated using BEAST. The mean estimated date of the most recent common ancestor (tMRCA) and the 95% highest density posterior interval (HDPI) are indicated for key internal nodes in the phylogeny. This is the MCC tree from the Bayesian skyline and high standard deviation clock rate prior model obtained using BEAST on MAFFT-aligned 102kb central genome cores of OPV-Abatino, OPV-Tuscany, OPV-RISE254, and the ECTVs.

An additional check was performed to confirm that the ancient sampling date of OPV-RISE254 could be recovered on the basis of a BEAST run, where a uniform distribution of 1–8,000 years ago was specified as the prior. This yielded a posterior mean age of 3,647 years ago and a 95% HDI of 1,732–6,394 years ago (**Digital supplement**), which provides further evidence against the possibility of modern contamination and is consistent with the RISE254 sample age determined by 14C dating (4,017 years ago) (*24*).

### Nucleotide substitution frequency analysis

It has previously been shown that OPV cross-species spillover may result in distinct nucleotide changes in the OPV genome due to host-specific APOBEC3 activity (*38*, *39*). To evaluate the frequency of nt substitutions across the Old World OPVs, ancestral sequence reconstruction using RAxML-ng (*40*) (v.1.2.2) was performed. Frequency of single nt substitutions (A>C, A>G, etc.) and nt substitutions given the immediate upstream or downstream context (AA>AC, AA>AG, etc.) were quantified. For every node in the phylogeny, substitution frequencies were calculated with regard to the root and the immediate parental node, accounting for genome composition. Substitution frequencies were then divided by either the root-to-node path length (“per root” comparison) or single branch length (“per branch” comparison), where path/branch length is specified in substitutions per site. Per root substitution frequencies are presented as heatmaps (**fig. S7**). The most frequent substitutions among all OPVs were C>T and G>A (for single nucleotides) and CG>TG and CG>CA (for dinucleotides). To examine whether individual branches exhibited higher than expected frequencies of APOBEC3 signature substitutions, per branch substitution frequencies were visualized in scatter plots (**fig. S8**). For APOBEC3 signature dinucleotide substitutions (TC>TT and GA>AA), linear regressions were made based on VARV (NC_001611.1), horsepox virus (NC_066642.1; HPXV), and an outbreak strain of MPXV-MA001 (ON563414.3), which are expected to be targets of host-specific APOBEC3-editing (*38*, *41*, *42*). For comparison, linear regressions were made on all other OPVs to visualize baseline TC>TT and GA>AA substitution frequency. As expected, VARV, HPXV, and MPXV-MA001 all exhibited an especially high rate of APOBEC3 signature dinucleotide substitutions (TC>TT and GA>AA). OPV-RISE254 did not exhibit evidence of an APOBEC3 editing signature, exhibiting substitution frequencies comparable to OPV-Abatino and ECTV-Moscow (**fig. S8**).

## Discussion

It is generally accepted that OPVs with broad host ranges have an intact gene profile similar to cowpoxviruses, and that those that evolve to specialize in narrower host ranges lose genes no longer required to antagonize the reduced range of innate host responses they encounter (*36*). The reduction in intact gene count in viruses that are apparently specialized to single host species is evident in e.g., camelpox virus, taterapox virus, vaccinia virus MVA, modern VARV, and (with two known host species) ECTV (**Fig. 2**).

### OPV-RISE254 gene profile

Our study highlights related gene inactivation patterns, but in the context of a more diverse OPV clade containing viruses that collectively infect multiple hosts. The clade (**Fig. 1**) contains the sub-clade of all ECTV sequences, a sub-clade of the recent OPV-Abatino and OPV-Tuscany genomes from Italy, and OPV-RISE254. The variation in intact gene counts among these viruses suggests differences in host specialization. ECTV genomes have at least 32 deleted, truncated, or fragmented ORFs as compared to OPV-Abatino, suggesting that ECTV lost the need to express certain gene products during an evolutionary process of specialization in rodent hosts. The high intact gene count in OPV-Abatino (206 genes), OPV-Tuscany (204 genes), and OPV-RISE254 (at least 191 genes intact, plus 12 of undetermined status), similar to that of CPXV-BR (205 genes) (**Fig. 2**), suggests that these viruses have retained a relatively broad host range, given that there is evidence for OPV-Abatino infection in macaques and rodents, OPV-Tuscany infection in a cat, and OPV-RISE254 infection in a human.

#### Distinguishing features

Two features of the OPV-RISE254 gene profile distinguish it from the other OPVs in the clade it shares with the Italian OPVs and the ECTVs. First, OPG 197 is intact in OPV-RISE254, encoding a CPXV-like intact N-terminal domain, whereas OPV-Abatino, OPV-Tuscany, and ECTVs all contain unique gene-inactivating mutations. Second, OPGs 21 and 47 are apparently inactivated in OPV-RISE254 (truncated due to premature stop codons) but are intact in the Italian OPVs and all ECTVs. Similarly, OPG 203 is also truncated in OPV-RISE254 but intact in the Italian OPVs and ECTVs, with the exception of an apparently independent truncation in ECTV-Mill Hill.

#### Possible functional interpretation

Although no experimental characterization of OPV-RISE254 has been conducted, its genomic features are suggestive of several phenotypic traits. Unlike OPV-Abatino, ECTV-ERPV, and ECTV-Mill Hill genomes, OPV-RISE254 has a fully intact OPG 153 (VACV-Cop A26L). As suggested by Mavian et al. (*14*), presence of OPG 153 is believed to be indicative of a V+ phenotype, suggesting that OPV-RISE254 virions may have been present in A-type inclusion bodies. The truncation of OPG 47 (VACV-COP F3L) in OPV-RISE254 is of interest, because its deletion is associated with smaller lesion size and reduced virulence in a mouse model of VACV infection (*43*). Similarly, truncation of OPG 21 (host range factor p28) is unique to OPV-RISE254. Deletion of host range factor p28 in ECTV is associated with attenuated virulence in mice, ostensibly by limiting replication in macrophages and subsequent spread to the liver (*44*). Taken together, the truncation of OPG 21 and 47 imply that OPV-RISE254 has attenuated virulence in mice compared to ECTV, without excluding the possibility that OPV-RISE254 can replicate in a rodent host.

Loss of OPG 183 (CrmC) in OPV-RISE254 is shared with ECTV via an identical nt deletion resulting in a frameshift, suggesting this was an early feature of the clade that gave rise to ECTV. OPG 183 is a tumor necrosis factor (TNF) receptor homolog that is secreted to compete with TNF binding to the cellular receptor. CrmC lacks the chemokine-binding (SECRET) domain of OPG 2 (CrmB) and OPG 212 (CrmD) (*45*). The status of CrmB, CrmD, and OPG 213 (CrmE) is uncertain in OPV-RISE254, and it cannot be excluded that OPV-RISE254 may entirely lack functional TNF receptor homologs. Deletion of CrmC in VACV has been associated with reduced virulence in mice and rabbits (*46*). Similarly, CrmB, CrmD, and CrmE are virulence factors that in various OPVs have been shown to be dispensable for virus replication (*47–49*). Truncation, fragmentation, or deletion of CrmB and CrmE is characteristic of ECTV (**Fig. 3**), so it is plausible that the uncertain status in OPV-RISE254 is due to deletion of CrmB and CrmE on the genomic level, rather than lack of sequencing coverage.

#### Possible host specificity

It is interesting to compare the intact gene profile of OPV-RISE254 with that of ECTV and to consider the history of OPV-RISE254 since these viruses last shared a common ancestor, ∼6,000 years ago (**Fig. 5**). Assuming their common ancestor had a broad host range at the time of divergence, we can consider whether there is evidence for subsequent specialization of OPV-RISE254, and, if so, if that might have taken place in humans or resulted in adaptations consistent with human host specialization. To do so, we can compare the OPV-RISE254 gene profile to those of the basal OPV-Abatino/OPV-Tuscany clade and to those of the apparently specialized OPV: ECTV in mouse/rat and VARV in humans.

Compared to ECTV: OPV-RISE254 and ECTV had their MRCA an estimated ∼6,000 years ago (**Fig. 5**). ECTV inactivated ∼47 genes during that period (**Fig. 4**), assuming genes intact in either OPV-RISE254 or any ECTV were also intact in their MRCA, as is supported by the many also-intact genes in OPV-Abatino and OPV-Tuscany (**Fig. 3**). If OPV-RISE254 was also in the process of mouse/rat specialization, we would expect that it would also tolerate inactivation of many of these same genes. In the first ∼2,000 years following the estimated divergence of OPV-RISE254 from its MRCA with ECTV, three of those ∼47 genes (OPG 11, 183, 203) were definitely inactivated, with seven others of uncertain status (OPG 2, 6, 16, 17, 159, 211, 213) (**Fig. 4**). While this may qualitatively feel like a low total, the multiple uncertainties mentioned above make it practically impossible to calculate probabilities of gene inactivation counts over that period. For example, OPV-RISE254 may also have been on a path of specialization in mouse/rat, but with the process beginning some (completely unknown) time later than it did in ECTV. Suggestions of OPV-RISE254 mouse/rat specialization based only on inactivations in common with ECTV are weakened by the fact that seven of the (at most) ten genes inactivated OPV-RISE254 mentioned above are also inactivated in VARV (**Fig. 4**).

Compared to VARV: Two gene profile aspects in common between OPV-RISE254 and VARV differ from ECTV and make it plausible that the gene profile in OPV-RISE254 is related to adaptation to a human host. Of the five most-terminal genes, four (OPG 1, 2, 3, 5) are intact in VARV and at least four (OPG 1, 3, 4, 5) are also intact in OPV-RISE254. In contrast, ECTV genomes have two to four of these OPGs fragmented or deleted. These genes may be beneficial or required in human infections but unnecessary in a mouse/rat host. Regarding inactivations, of the 57 OPGs fragmented or deleted in VARV (*22*), ten (OPG 7, 10a, 11, 30, 44, 47, 183, 194, 207, 214) are inactivated in OPV-RISE254, apparently through independent gene loss events, and eight are uncertain (OPG 6, 16, 17, 184, 198, 211, 212, 213) (**Fig. 4**). Four of these eleven (OPG 47, 184, 198, 212) are intact in ECTV, OPV-Abatino, and OPV-Tuscany, suggestive of convergent evolution between OPV-RISE254 and VARV. Thus, up to 18 of the 57 inactivations of VARV are also inactivated in OPV-RISE254, many of them independently. While these numbers could be interpreted as suggesting convergent evolution with VARV, they must be balanced against the fact that 14 of these 18 genes are also inactivated in ECTV.

Absent laboratory confirmation, inferences regarding possible host specialization in OPV-RISE254 based on commonalities in gene inactivation with ECTV or VARV must remain highly speculative due to many important uncertainties. These include: the 36 inactivations shared by ECTV and VARV; the host history of these viruses; the host specificity and functions of their genes individually and in combination, including gene paralogs and possible functional redundancies; when specializations began and in which host(s); the possible fitness impact(s) of gene inactivations; or the possible function of partial gene products.

### APOBEC editing

Human OPVs exhibit a high frequency of TC>TT and GA>AA substitutions, and evidence indicates these changes may be due to the cytidine deamination activity of human APOBEC3 enzymes, particularly APOBEC3F (*38*, *39*). Our analysis of the Old World OPVs suggests that C>T and G>A substitutions occur at higher frequencies than other nt substitutions, with the highest rates occurring among the CG>CA and CG>TG dinucleotides, consistent with hydrolytic deamination of CG motifs. This pattern was expected and largely consistent across the entire Old World OPV phylogeny (**fig. S7**). Regarding the APOBEC3-specific signature of TC>TT and GA>AA substitutions, VARV, HPXV, and MPXV-MA001 had distinctly higher than expected rates (**fig. S8**), suggestive of host-specific APOBEC3 activity. Similar to humans, horses have an expanded set of APOBEC3 genes, and equine APOBEC3 has been shown to exhibit antiviral cytidine deaminase activity (*42*). OPV-RISE254 exhibited TC>TT and GA>AA substitution frequencies typical of the OPVs (**fig. S7**), which suggests that it likely did not circulate extensively in humans or horses prior to the RISE254 infection.

### Argument against rodent contamination

Due to the genetic similarity of OPV-RISE254 sequencing reads to rodent-infecting ECTV, we initially suspected rodent contamination of the ancient sample. However, mtDNA analysis showed an absence of rodent DNA. Although small numbers of reads do match rodent host genome DNA (**table S4**), the complete absence of mtDNA matches suggests that these matches are off-target. Off-target matches likely stem from three sources: 1) transcription misincorporation during sample preparation or sequencing error, 2) damage to *Homo sapiens* DNA resulting in sequencing reads that have slight differences from the human genome, and 3) the bowtie2 algorithm breaking ties arbitrarily when reads match multiple references equally well. Supporting this, over half a million reads match the mtDNA of three other *Homo* species at least as well as they match *Homo sapiens* mtDNA (**tables S2, S3**). As these species were long-extinct, the matches are clearly off-target. Consistent with this, mtDNA matches for the same three non-*sapiens Homo* species were found among the modern BioProject PRNJA996898 reads (**table S8**). Given these mtDNA and host genome results, we consider that the RISE254 sample was not contaminated by rodent DNA and that its viral nucleic acids therefore do not have a rodent origin.

### Spillover or endemicity in humans?

The postcranial bone sample material and its abundance of ancient OPV DNA (inferred from the number of RISE254 sequencing reads and the viral genome coverage) suggests that the RISE254 infection was viremic. Consistent with this, the 0.005% of RISE254 WGS sequencing reads matching our broad OPV database is similar to the 0.006% median in our earlier study in which 11 of 13 VARV infections were clearly viremic, being based on ancient DNA from tooth samples (*22*). Although we know RISE254 died while infected with Hepatitis B virus (*24*), we do not know if that was an acute or chronic infection, and his general immune competence at time of death is completely unknown. Absent additional information, we cannot infer the epidemiological characteristics of OPV-RISE254. The infection may have been a rare spillover (as occurs with modern CPXV); the virus may have caused frequent zoonoses, perhaps with short human-to-human transmission chains (as with MPXV prior to 2017 (*50*)); or the virus might have been endemic. Based on the small amount of available data, plausible arguments can be made either way.

Several factors could be interpreted as suggesting that the virus was not endemic in humans. First, no other ECTV-like DNA was detected in other samples from the same study site, nor in one just a few kilometres away (*23*). More broadly, no ECTV-like viral reads were found in any sample in our earlier screening of sequencing data from remains of 1,313 humans living mainly in Eurasia during the last 37,000 years (*51*). Nor were any similar viral sequences found in any ancient DNA study in our screening of the SRA. Second, the high gene count of OPV-RISE254 argues against long-term host specialization. Third, based on the rapid accumulation of APOBEC3 substitutions in MPXV over a period of ∼5 years, the absence of evidence of APOBEC3 editing argues against sustained human-to-human transmission having produced the OPV-RISE254 genome.

However, there are ways in which these facts could also be consistent with endemicity, as, for example, if the following two conditions were the case. First, that infections with the OPV-RISE254 virus were acute and non-lethal. Such infections could be endemic yet leave no trace of viral DNA in bone or tooth if none of the sampled humans happened to die with viral DNA in circulation or trapped in sample material. This is apparently typical, given that the vast majority of DNA viruses have not been found in our screening of 1,313 human aDNA samples across a broad spatiotemporal range (*51*) or published in any aDNA study. Second, that the RISE254 infection occurred early in a human transmission chain. The genome of a CPXV-like zoonotic rodent virus from near the beginning of what then became an endemic human disease would be expected to have a high intact gene count and no evidence of human-like APOBEC3 editing.

While evidence of host specialization could strongly inform an opinion regarding spillover versus endemicity, it is currently not possible to draw a conclusion regarding particular host specificity, if any, of the OPV-RISE254 virus. The absence of the additional 37 gene inactivations seen in ECTV argues against long-term mouse/rat adaptation and the lack of a human-like APOBEC3 editing pattern argues against long-term human adaptation.

## Conclusion

Since the cessation of vaccination against smallpox after eradication of VARV in 1980, global population immunity against OPVs has substantially declined. The historical impact of smallpox and the recent emergence of clade I and II MPXV strains with sustained human-to-human transmission make OPV zoonosis a subject of high concern. Here we report a ∼4,000 year old ancient OPV infection and the recovery of its almost-complete genome. The high intact gene count of the virus is consistent with the potential of a broader host range than those identified for VARV or ECTV. Two recent OPVs discovered in Italy with similarly high intact gene counts caused severe disease in a cat and macaques, and one asymptomatic human infection (*52*). Rodents are generally considered to be the reservoir hosts of OPVs. Considering their global distribution, their large number (∼2,600) of species (*53*), and the paucity of poxvirus surveillance in wildlife, it is likely that many rodent poxviruses remain unknown (*54*). This was illustrated in 2015/16 with the discovery of a poxvirus circulating in squirrels in central Berlin, Germany, with a genome that could not be assigned to any known poxvirus genus (*55*). Further, Molluscum contagiosum, an endemic human virus, perfectly illustrates how an apparently distant poxvirus can establish itself in the human population. As these various examples demonstrate, the risk of zoonotic spillover and possible subsequent endemicity of poxviruses should not be discounted. RISE254, currently the earliest identified OPV infection detected in any animal and pre-dating the earliest known VARV infections by ∼2,500 years (*22*), establishes that an OPV capable of infecting humans was already circulating in the Bronze Age.

## Acknowledgements

We thank Professor Nicola Decaro (University of Bari) for kindly providing the genome sequence for their Italy_09/17 sample, referred to in this work as OPV-Tuscany.

## Funding

This research was partly supported by the German Federal Ministry of Education and Research (BMBF) (8040701710, 8064701703), and the EU Hera project DURABLE (101102733) to CD. The DURABLE project is co-funded by the European Union, under the EU4Health Programme (EU4H). The Lundbeck Foundation GeoGenetics Centre is supported by grants from the Lundbeck Foundation (R302-2018-2155 and R155-2013-16338), the Novo Nordisk Foundation (NNF18SA0035006), the Wellcome Trust (214300), the Carlsberg Foundation (CF18-0024), the Danish National Research Foundation (DNRF94, DNRF174), the University of Copenhagen (KU2016 programme) and Ferring Pharmaceuticals A/S to EW, and by grants from the Lundbeck Foundation (R491-2024-1351), the Novo Nordisk Foundation (NNF25SA0103965), and the Independent Research Fund Denmark (3103-00141B) to MS.

## Authors contributions

JE: Data curation, Formal analysis, Methodology, Software, Validation, Visualization, Writing – original draft, Writing – review & editing; BM: Formal analysis, Methodology, Validation, Visualization, Writing – original draft, Writing – review & editing; LV: Data curation, Writing – review & editing; DJS: Methodology; CD: Funding acquisition, Resources; EW: Conceptualization, Funding acquisition, Resources; MS: Data curation, Methodology, Funding acquisition; TCJ: Data curation, Formal analysis, Methodology, Software, Supervision, Validation, Visualization, Writing – original draft, Writing – review & editing.

## Competing interests

All authors declare no competing interests.

## Data, code, and materials availability

Data and code used in the production of this manuscript will be available at https://github.com/VirologyCharite/OPV-RISE254-publication upon publication.

## Supplementary Materials

Supplementary materials for **Orthopoxvirus in a Bronze Age human** Jackson Emanuel, Barbara Mühlemann, Lasse Vinner, Derek J. Smith, Christian Drosten, Eske Willerslev, Martin Sikora, Terry C. Jones.

## Materials and Methods

### Sequencing read details and initial processing

Whole-genome sequencing (WGS) was performed on two libraries prepared from two DNA extractions of a postcranial bone sample from the RISE254 skeletal remains (*23*). Capture libraries enriched for viral genome sequences from each WGS library were also sequenced, as described (*23*, *24*). AdapterRemoval (*56*) (version v3.0.0-38e6a81 with default parameters) was used to trim adapter sequences and to remove resultant sequences of 15 nt or shorter. This processing resulted in 430,536,322 DNA reads (**table S1**).

### Mitochondrial DNA analysis

To compare the levels of ancient DNA matching human and non-human hosts, we used bowtie2 (*25*) (version 2.5.5 with `--very-sensitive-local -N 1` arguments) to match the original WGS sequencing reads against the National Center for Biotechnology Information (NCBI) mitochondrial DNA (mtDNA) reference genomes (18,211 sequences, downloaded December 13, 2025). To enumerate the number of rodent mtDNA genomes in the NCBI collection, the sequence identifiers of the mtDNA sequences were compared to the NCBI taxonomy database (*57*) using Claude Code (*58*), resulting in identification of 146 rodent genera, representing 360 species. The mtDNA scan showed 278,055 reads that best matched one rodent, *Neotomodon alstoni* (Mexican volcano mouse). The large number of reads was initially of interest because ECTV viruses infect rodents and we expected to find evidence of rodent contamination. However the match proved spurious. The *N. alstoni* mtDNA genome coverage is just 1%, and all matching reads have high identity with a 20 nt sequence (CAAGCAGAAGACGGCATACG) that perfectly matches mRNA sub-sequences from a diverse variety of organisms (not shown). There were no other rodent mtDNA genome matches with coverage breadth of at least 1% (**table S2, S3**).

### Sequencing read genome mapping

All original FASTQ reads were mapped against a database of 31 OPVs (all OPVs in **table S5** except for OPV-RISE254 itself). Mapping was done with bowtie2 (version 2.5.5), using its --very-sensitive-local and -N 1 arguments. 1,414,236 reads matching OPV were produced in this step. After removing duplicated reads based on identical sequences, these were further reduced to 129,425 unique read sequences.

### Consensus sequence generation

The iterated consensus method described in the main text was performed using bowtie2 (version 2.5.5 with --very-sensitive and -N 1 arguments) and iVar (*29*) (version 1.4.4), with the iterations controlled by a Python script written by Claude Sonnet 5 (model ID claude-sonnet-5), from Anthropic’s Claude 5 family, available at (*59*).

### Recombination analysis

To investigate potential recombination events, OPV-RISE254, OPV-Abatino (NC_055231.1), CPXV (NC_003663.2), and ECTV-Moscow (NC_004105.1) were analyzed using RDP5 (v5.76) (*30*). In total, 47 putative recombination events were identified by having significant p- or bootstrap support values for two or more of the seven methods used by RDP5 (RDP, GENECONV, Bootscan, Maxchi, Chimaera, SiSscan, and 3seq), but it cannot be determined on the basis of the sequences that are available whether the recombination signals reflect genuine recombination or other evolutionary processes. Moreover, for all recombination events, it is possible the recombinant was misspecified (i.e. one of the identified parents may have been the recombinant). The 29 events not flagged as false positives by RDP5 using the default settings are reported in **table S9**.

### Genome alignment

To make phylogenetic trees, MAFFT (*32*) (v.7.505, run with no command-line arguments) alignments of relevant subsets of the following OPV sequences (including all available ECTV sequences) were made. Alignments were made both for the 102kb region at the center of the genome, spanning OPG 48 (RISE254_043) to OPG 151 (RISE254_147) as in Smithson et al. (*33*), as well as for entire genomes.

### Phylogeny

For each set of sequences specified in **table S11**, the nucleotide substitution model with the highest Bayesian Information Criterion was identified using IQ-TREE (*34*) (v.3.1.3) ModelFinder (*35*). The outgroup was specified as in **table S11**. To obtain the maximum likelihood phylogeny, the following command was used: iqtree -s <.fasta file containing relevant subset of sequences as in Table X2> -redo -m <MODEL as in table S11> -alrt 1000 -bb 1000 --seed 338170 -o <OUTGROUP as in table S11>. For all Old World OPVs, the phylogenetic trees resulting from the 102kb genome core (**fig. 1**) and the whole genome (**fig. S2**) are presented.

We estimated divergence times and clock rate using Bayesian Evolutionary Analysis Sampling Trees (BEAST2) (*37*). To investigate the temporal signal, we plotted the year of sample origin against root-to-tip distance extracted from the maximum likelihood trees generated in IQ-TREE in TempEst (v1.5.3). A variety of trees comprising members of the Italian OPV/OPV-RISE254/ECTV clade were examined and confirmed to exhibit temporal signals in TempEst. The slope of the linear regression from plotting year of sample origin and root-to-tip divergence gives an indication of the nucleotide substitution rate and this was used as a prior clock rate specification in BEAST. Each tree was made using either Bayesian skyline or constant population model, and a lognormal distribution using either a low (σ=1.0) or high (σ=1.5) standard deviation for the clock rate prior. A strict molecular clock was assumed in all cases. Model specifications are provided as .xml files (**Digital supplement**). Key posterior values are reported for all BEAST runs, alongside published values for the ECTV sequences (*14*) (**table S12**).

### Gene loss

As stated in the main text, OPG status in 29 selected OPVs, including OPV-RISE254 and ECTV-Shanghai, was verified according to the criteria of Hendrickson et al. (*36*) using the 214 reference OPGs specified in Senkevich et al. (*26*). OPGs were labeled as intact, truncated, fragmented, deleted, or uncertain in each OPV genome. OPG status was determined using a hierarchical approach. First, OPGs were searched for in existing CDS feature annotations. In case no matches were found, a tblastn search for reference OPG-matching ORFs was performed, as sometimes OPGs were apparently present, but unannotated. Python scripts used to designate OPG status were generated with the assistance of Claude Code (using Claude Sonnet 5.0 and Opus 5.0). All tab-separated value file outputs were subject to manual review for accuracy and are provided (**Digital supplement**).

### Ancestral sequence reconstruction for dinucleotide frequency analysis

To contextualize the putative nucleotide substitution frequencies that gave rise to OPV-RISE254, nucleotide substitution frequencies were calculated for each node in the phylogeny comparing them either to their immediate parent (branch-specific) or to the root of the phylogeny (root-specific) as inferred by ancestral sequence reconstruction. Specifically, following MAFFT alignment and identification of a substitution model using IQ-TREE (v.3.1.3) to generate a tree file, ancestral sequence reconstruction of the Old World OPVs was conducted using iqtree3 -s central_102kb_region_phylogeny/OldWorldOPVs_align.fasta -t central_102kb_region_phylogeny/OldWorldOPVs_align.fasta.treefile -m K3Pu+F+R3 --ancestral --seed 338170 -o NC_055230 --prefix asr. Ancestral sequence reconstruction was performed on all Old World OPV reference sequences, all available full-genome ECTV sequences (with the exception of Hampstead Egg due to its passage history), OPV-Abatino, OPV-Tuscany, OPV-RISE254, and MPXV–MA001 (ON563414.3), an MPXV sequence known to exhibit substitutions consistent with APOBEC3-editing (*38*) using RAxML-ng (*40*) (v.1.2.2). Frequency of single nucleotide substitutions (A>C, A>G, etc.) and nucleotide substitutions given the immediate upstream context (AA>AC, AA>AG, etc.) were quantified via Python scripts that were generated with the assistance of Claude Code (Claude Sonnet 4.6/5.0 and Opus 4.7). For every node in the phylogeny, substitution frequencies were calculated with regard to the root and the immediate parental node, accounting for genome composition of the reference sequence. Substitution frequencies were then divided by the root-to-node path length (“per root” comparison) or single branch length (“per branch” comparison).

### Use of Artificial Intelligence (AI) tools

Claude Code (various versions, from 2.1.13 to 2.1.351) was used to assist in the analysis of gene loss and APOBEC analysis and in the preparation of figures 2, 3, 4, S5-S8. Claude Code was also used to identify rodent genomes in the NCBI mtDNA reference collection and to iterate OPV-RISE254 consensus calling, both as described above. No manuscript or supplementary text was generated by or edited with the assistance of any AI tool.

## Supplementary text

### Ectromelia infections in humans

Ectromelia virus (ECTV), the causative agent of mousepox, is believed to circulate among wild rodents and might pose a spillover risk to humans. However, many questions regarding the wildlife reservoir(s) and zoonotic potential of ECTV remain unresolved.

An orthopoxvirus, later named Erythromelalgia-related poxvirus (ECTV-ERPV; MN912466.1), was detected in six respiratory samples during a 1987 erythromelalgia outbreak in China, though causality was not suggested (*16*). In 2012, genetic sequencing showed that

ECTV-ERPV was actually an ECTV strain with 99.8% identity to ECTV-Naval (KJ563295.1) (*17*). Replication in humans and the possible relationship with erythromelalgia were both regarded as uncertain (*17*). A 2015 meta-analysis of 46 outbreak studies argued convincingly that erythromelalgia outbreaks were caused by thermoregulatory dysfunction due to rapid, large temperature fluctuations (*60*).

Of historical interest, the Laigret-Durand typhus vaccine strain, which was reportedly used to inoculate 220,000 people in French Tunisia (*61*), was later found to have been contaminated with ECTV (*62*). Most doses of the Laigret-Durand vaccine were not inactivated prior to use, suggesting that many people may have unknowingly been given infectious ECTV via the subcutaneous route. Although no ill effects were reported following this mass vaccination, ECTV infection in humans has not been rigorously evaluated.

## Supplementary figures

**Figure S1.**
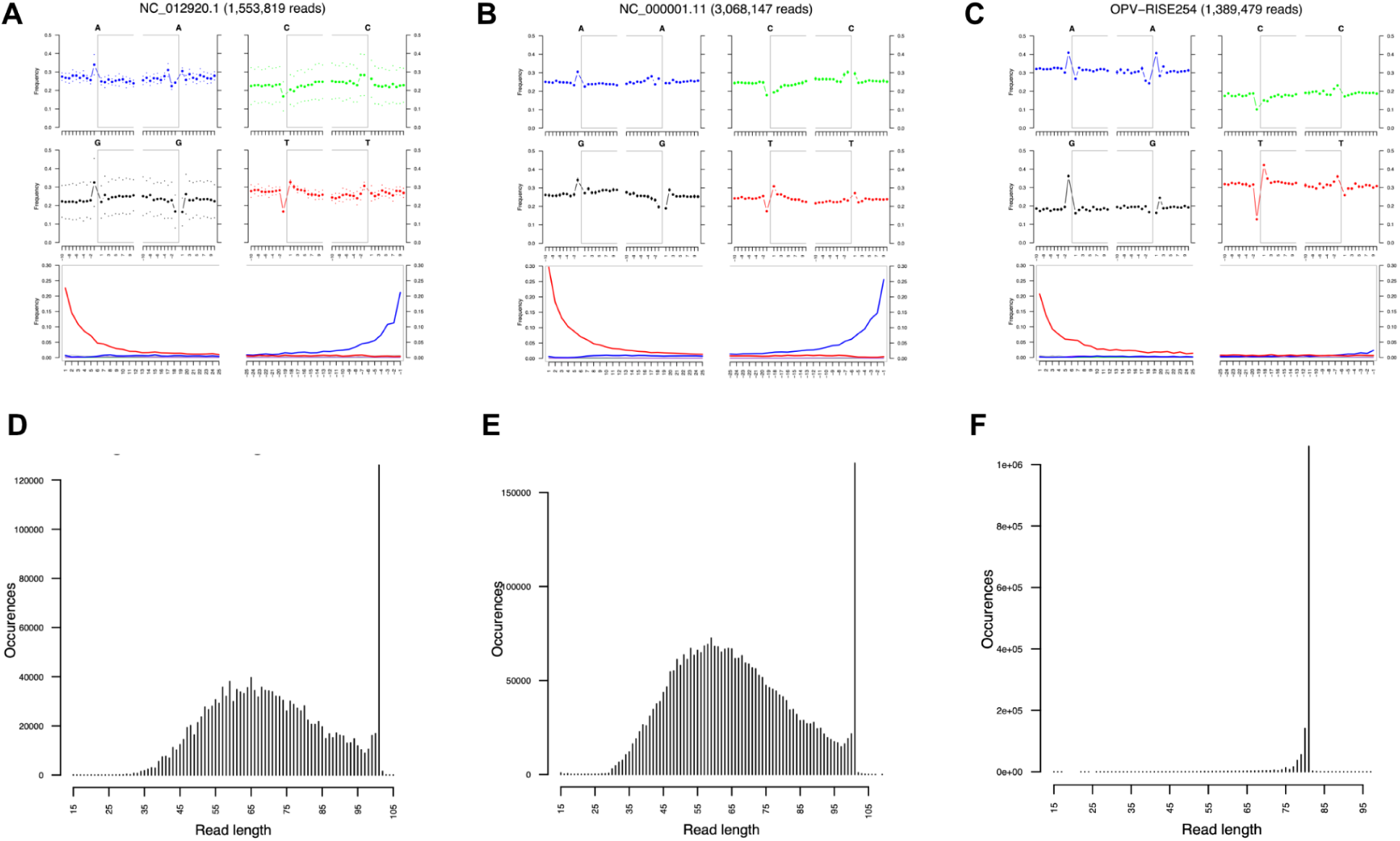
DNA damage patterns and insert length distributions. Ancient DNA shows characteristic 5’ C->T and 3’ G->A damage patterns due to nucleotide misincorporation that results from cytosine deamination (*63*). **A)** Whole-genome sequencing (WGS) reads from Library 1 and 2 mapped against the human mitochondrial DNA genome (accession NC_012920.1). **B)** As in A, but mapped against human chromosome 1 (accession NC_000001.11). **C)** WGS and viral capture reads mapped against the consensus sequence of OPV-RISE254. **D, E, F)** the sequenced DNA insert length distributions corresponding to A, B, and C respectively. **F** explains why 3’ G->A damage does not appear in C, because the capturing sequencing read length (75-80 nucleotides) was typically shorter than the (unknown) length of viral DNA molecules and the sequencing was single-ended. Damage plots were made with mapDamage2 (version 2.3.3) (*64*).

**Figure S2.**
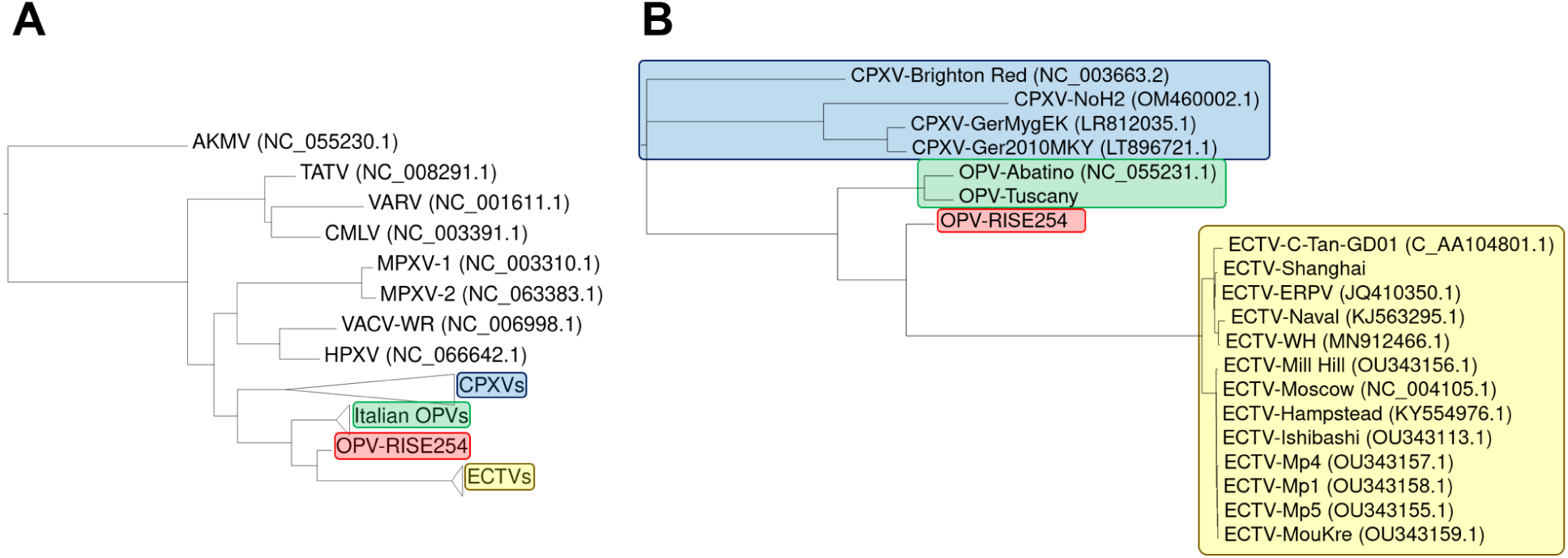
Full-genome maximum likelihood phylogenetic tree showing the placement of OPV-RISE254 consensus sequence within the Old World OPVs. OPV-RISE254 is intermediate between the Italian OPVs and the ECTV clade (ECTVs). Two phylogenies are presented: one comprising all the Old World OPVs in **table S5**, rooted on Akhmeta virus (AKMV) (**A**); one comprising CPXVs, ECTVs, Italian OPVs, and OPV-RISE254 only (**B**). The phylogenies were constructed with IQ-TREE (v.3.1.3), using the K3Pu+F+R2 substitution model, as identified by ModelFinder. Highlighted are the Italian orthopoxviruses (green), OPV-RISE254 (red), ECTVs (yellow), and CPXVs (blue). Within the phylogeny in B, all branches outside the Asian-lineage and European-lineage ECTV clades have 100/100 SH-aLRT/UFBoot support values, indicating that tree topology around OPV-RISE254 is well-defined and that the split between Asian- and European-lineage ECTV is unambiguous. These phylogenies are based on whole genome sequences.

**Figure S3.**
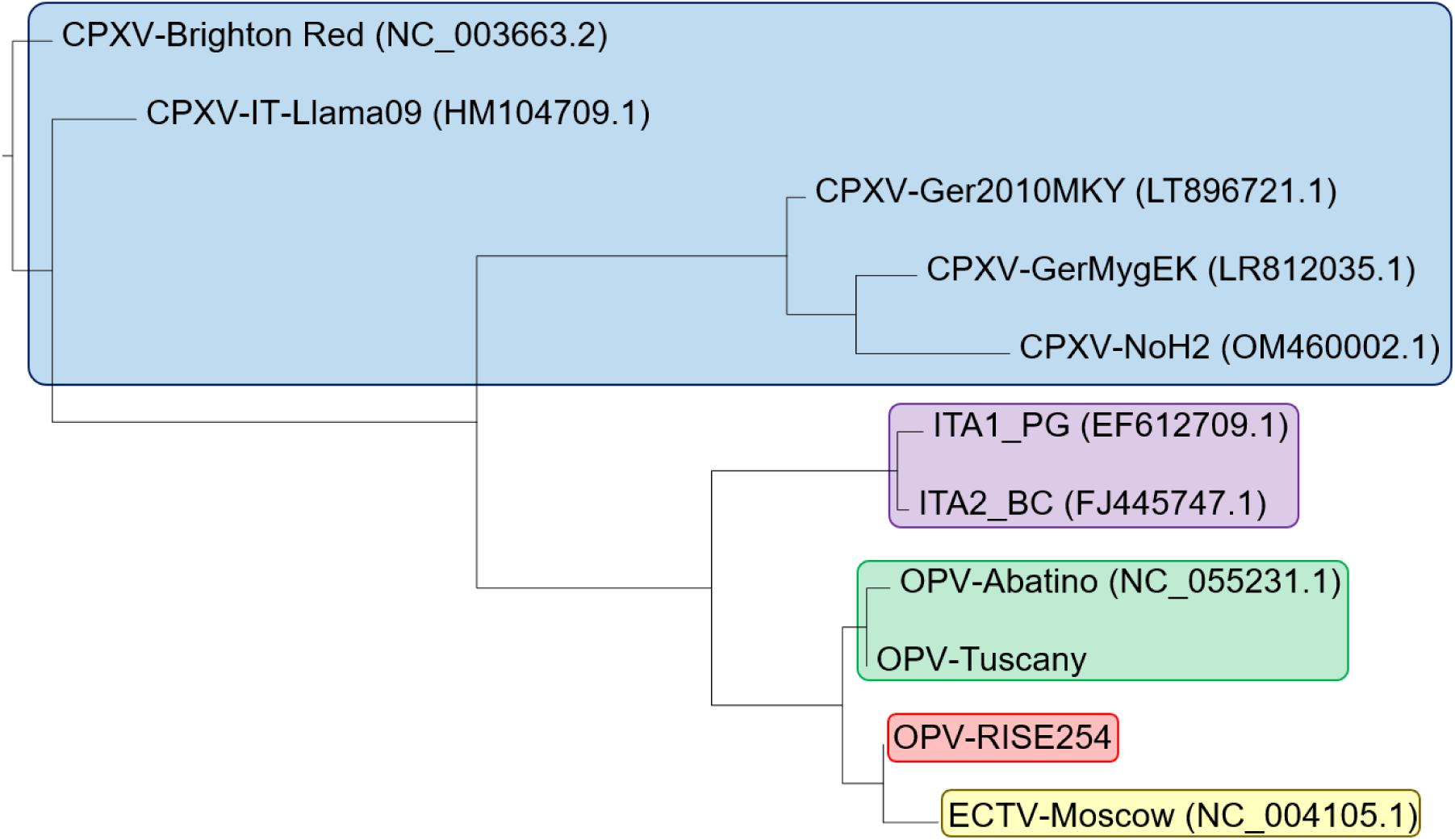
Hemagglutinin gene maximum likelihood phylogenetic tree showing the relative placement of the Italian OPVs. The feline OPVs detected in Friuli, Italy (*21*) are intermediate between the CPXVs and the OPV-Abatino/OPV-Tuscany/OPV-RISE254/ECTV clade. The phylogeny was constructed using IQ-TREE (v3.1.3) using the K3Pu+F+G4 substitution model as identified by ModelFinder. Highlighted are the Friuli feline OPVs (purple), OPV-Abatino/OPV-Tuscany (green), OPV-RISE254 (red), ECTVs (yellow), and CPXVs (blue). The phylogeny was rooted on CPXV-Brighton Red.

**Figure S4.**
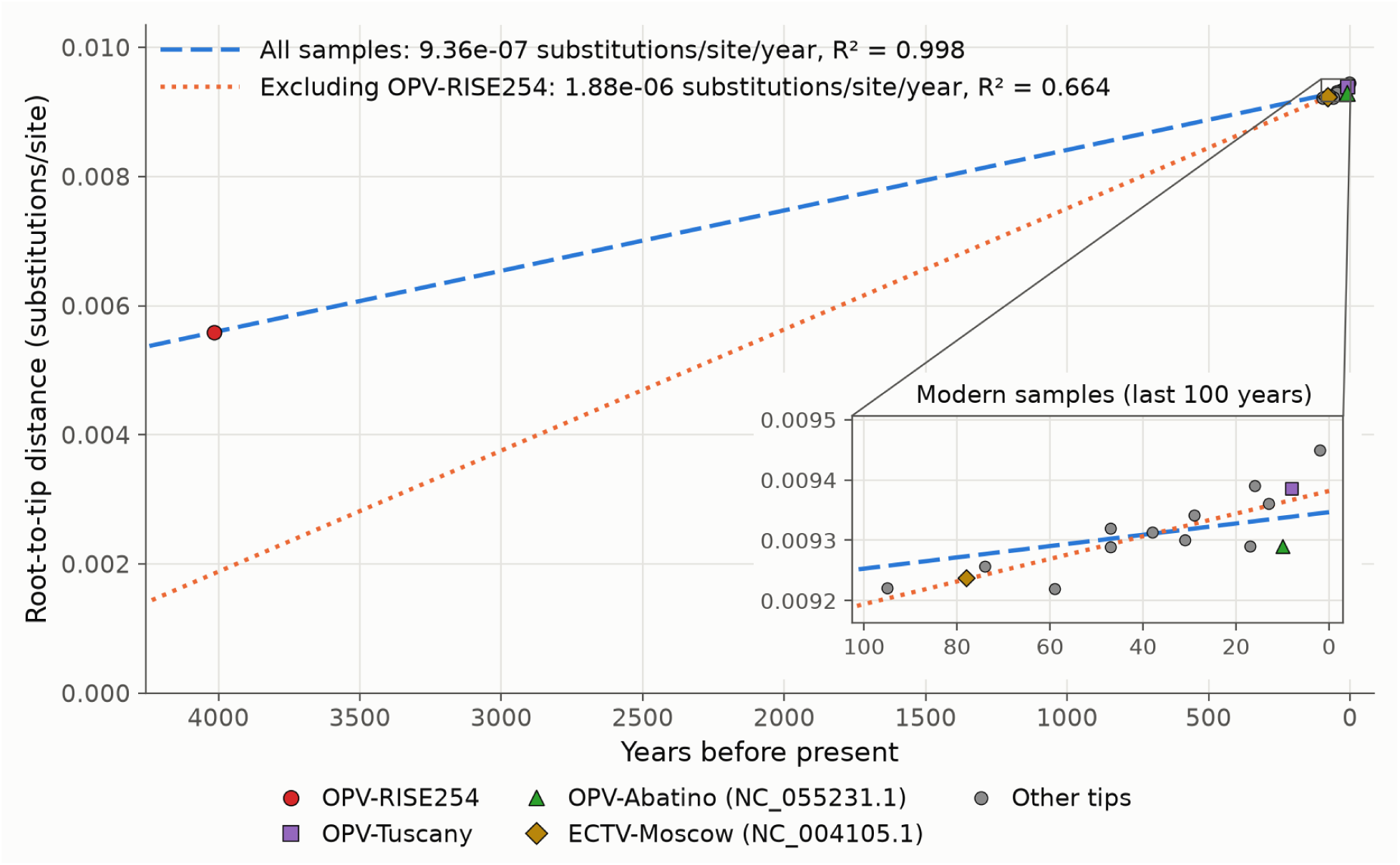
Linear regression of root-to-tip distance versus sample age of the maximum likelihood phylogeny of the 102kb central genome region of ECTV, OPV-Abatino, OPV-Tuscany, and OPV-RISE254. The blue dashed line represents the linear regression of all samples, whereas the orange dotted line represents the linear regression of only modern samples (excluding OPV-RISE254).

**Figure S5.**
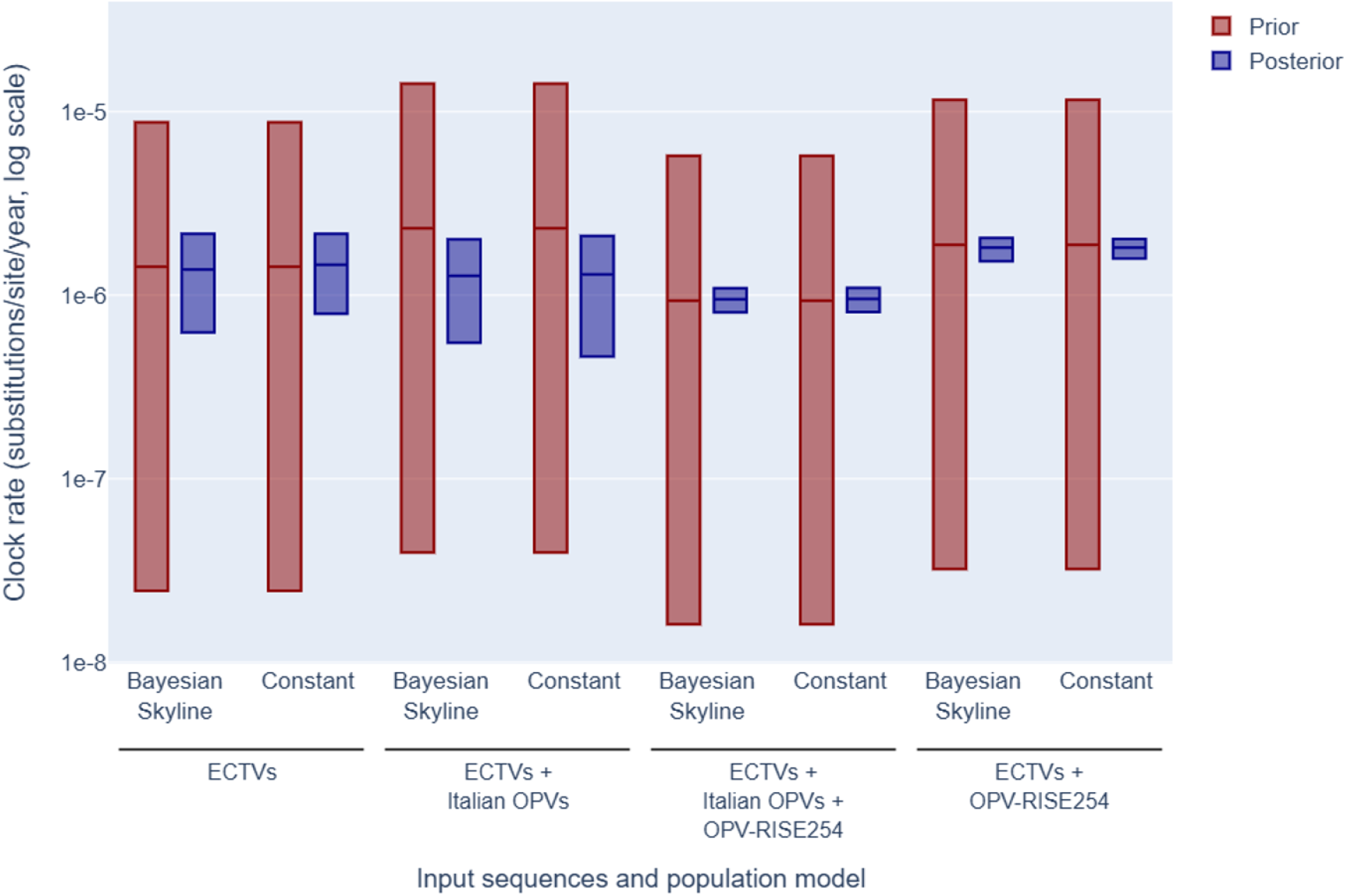
Mean prior and posterior clock rate values for BEAST runs with σ=1.5 clock rate prior. Bars indicate the mean value and error bars indicate the 95% HDPI. Each x-axis label indicates a BEAST run, specifying the set of sequences and the population model. The sets of sequences included for analysis are 102 kb genome cores of those specified in **table S5**: ECTVs, Italian OPVs, and OPV-RISE254. Population models were either coalescent constant or Bayesian skyline. The prior clock rate (dark red) and posterior clock rate (dark blue) are specified.

**Figure S6.**
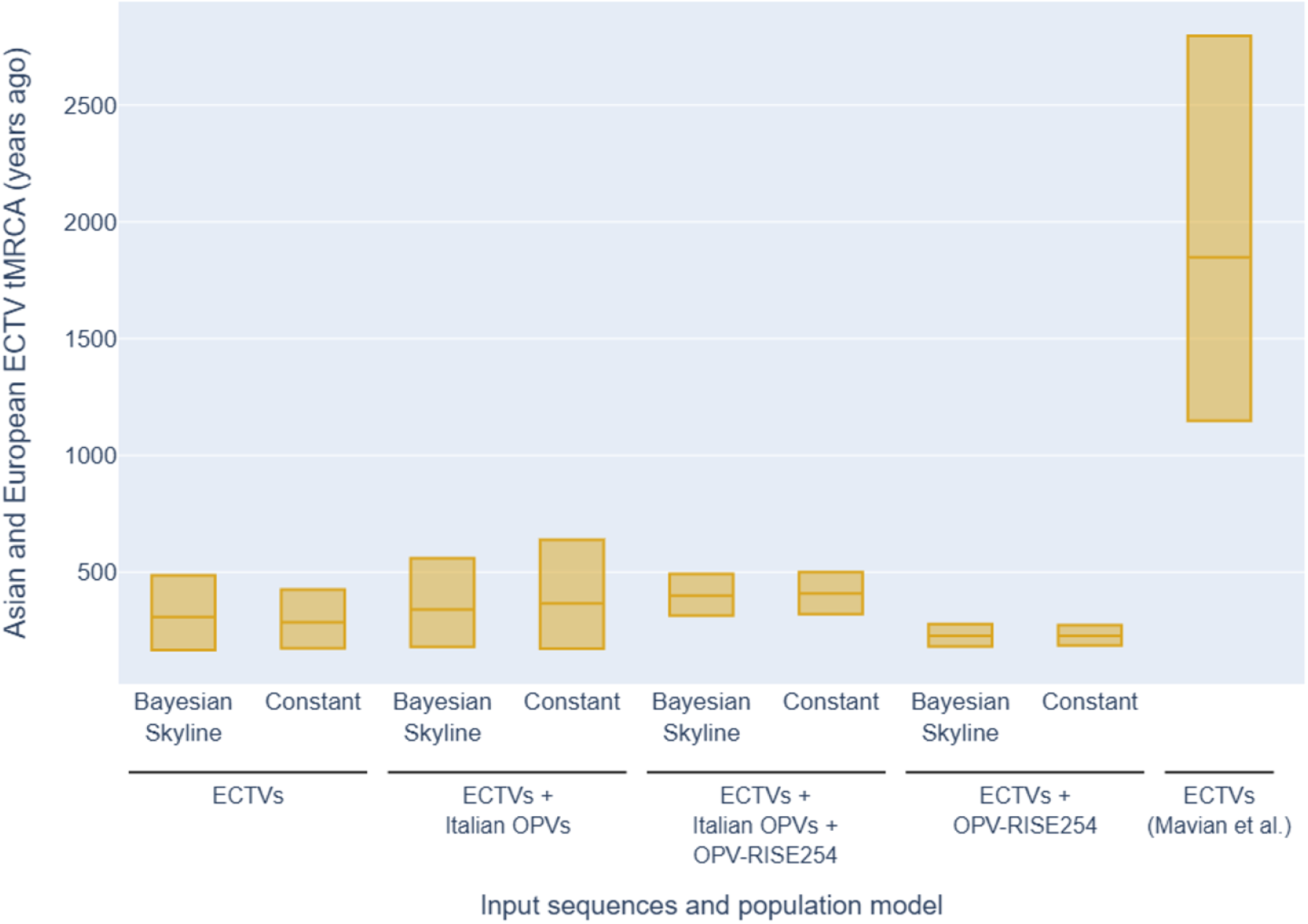
Estimated divergence times for modern European and Asian ECTV clades from BEAST runs with σ=1.5 clock rate prior. The time at which the time to the most-recent common ancestor (tMRCA) of all modern ECTV sequences (including both Asian and European lineages) is estimated to have existed based on the BEAST specifications that were used, as compared to estimates provided by Mavian et al. (*14*). Bars indicate the mean value and error bars indicate the 95% HDPI. Each x-axis label indicates a BEAST run, specifying the set of sequences and the population model that were used. The sets of sequences included for analysis are specified in **table S5**: ECTVs, Italian OPVs, and OPV-RISE254. Population models were either coalescent constant or Bayesian skyline.

**Figure S7.**
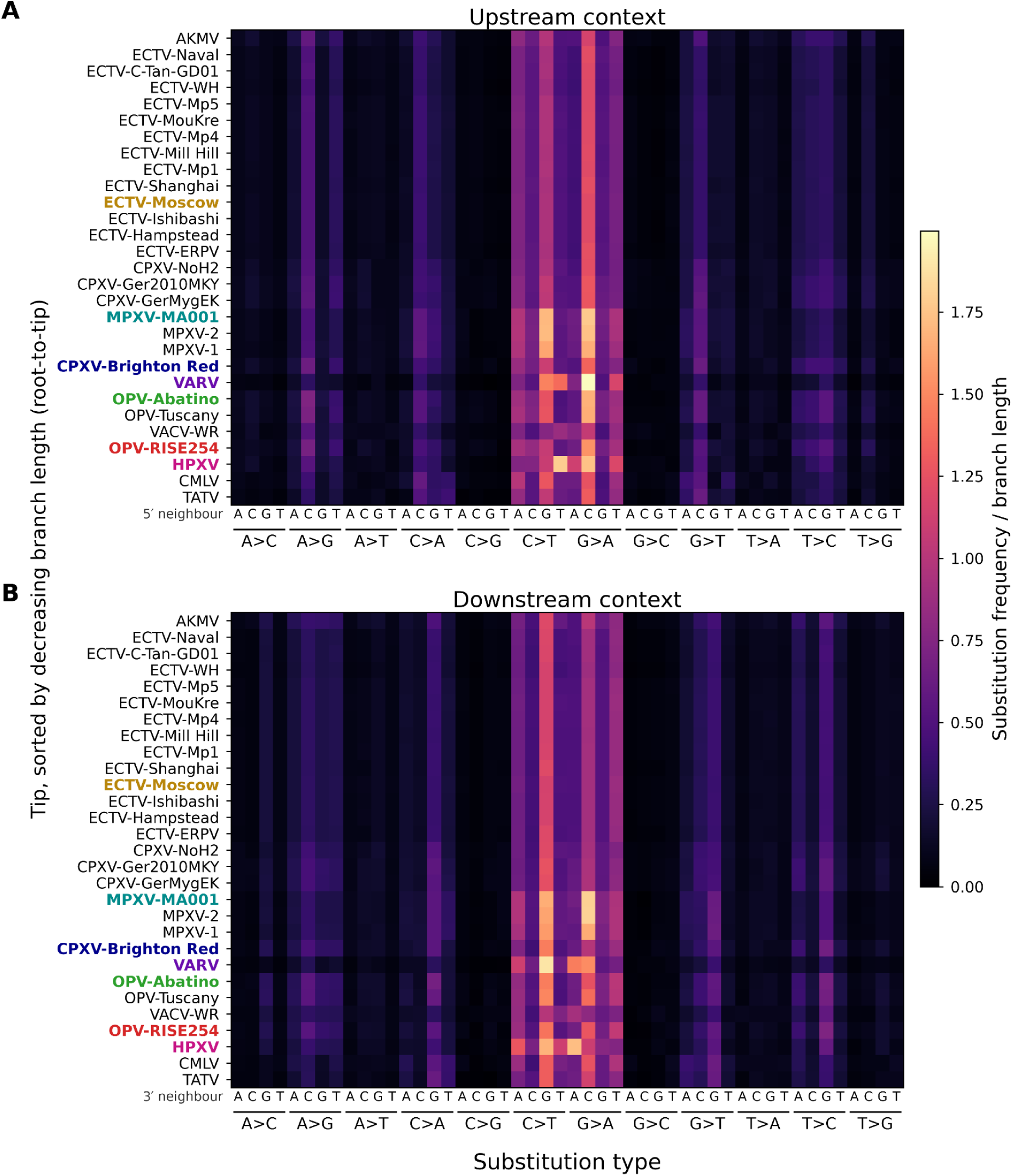
Nucleotide and dinucleotide substitution frequency compared to the root OPV genome. Substitution frequency was calculated by dividing the number of observed substitutions in an OPV genome with regard to the root OPV genome by the total number of such sites in the root OPV genome. Branch length refers to the root-to-tip path length in the IQ-TREE ML tree that was used for ancestral sequence reconstruction. Both the **(A)** upstream context and **(B)** downstream context are presented. Virus accession numbers are given in **table S5**. Virus names are coloured to be consistent with the coloring used in **fig. S8**.

**Figure S8.**
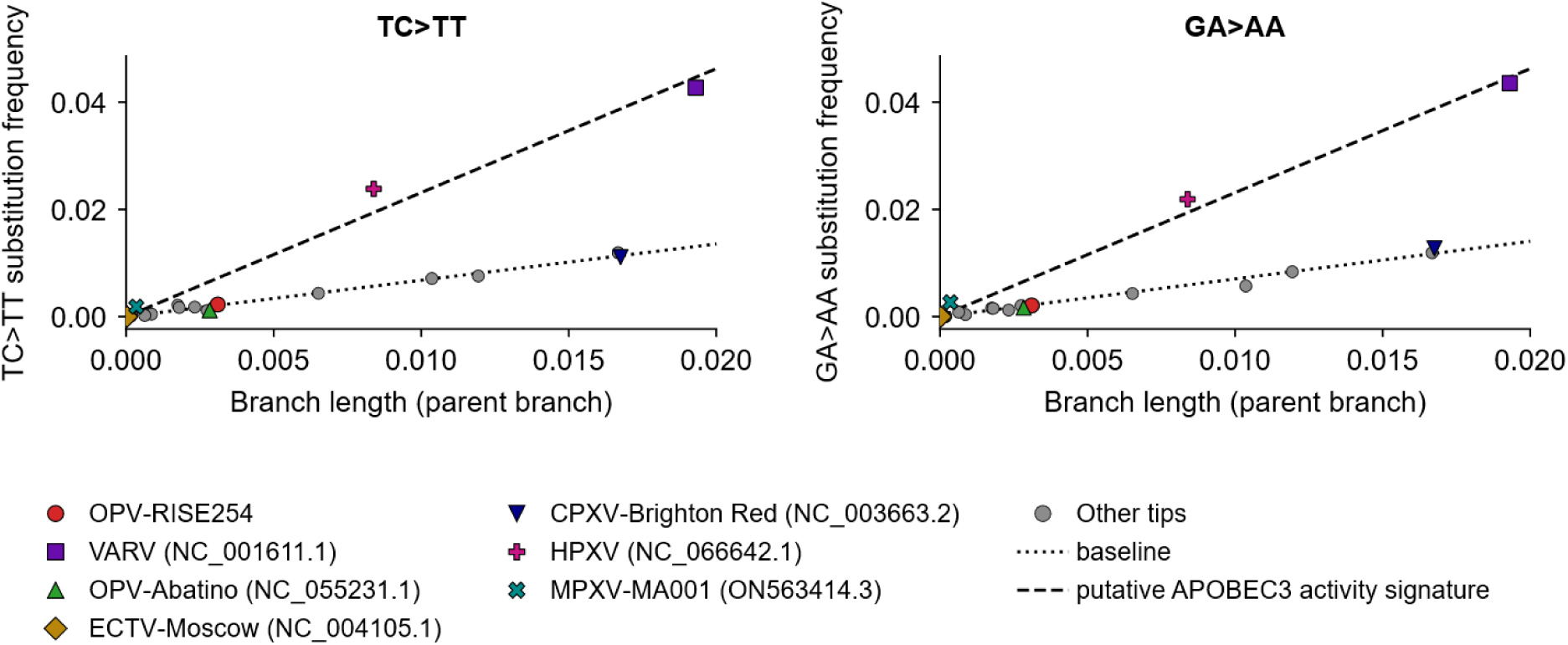
Selected dinucleotide substitutions among Old World OPVs. TC>TT and GA>AA substitution frequency was calculated by dividing the number of observed substitutions in an OPV genome with regard to its immediate parent by the total number of such sites in the parent genome. Branch length refers to the length to the immediate parent branch in the IQ-TREE ML tree that was used for ancestral sequence reconstruction. The dashed upper line represents the linear regression of OPVs which are known to have extensively circulated in humans or horses prior to sampling (VARV, HPXV, and MPXV-MA001). The dotted lower line represents the (baseline) linear regression of all other OPVs.

## Supplementary tables

**Table S1.** Sequencing read summary. The number of FASTQ reads obtained from the four sequencing runs before and after adapter trimming. Whole-genome shotgun and captured libraries of both RISE254 postcranial bone samples were single-end sequenced. The “raw” numbers in the table show the number of FASTQ sequences obtained before adapter trimming with AdapterRemoval (*56*) (version v3.0.0-38e6a81 with default parameters). AdapterRemoval was run with its default settings, which also removes sequences of 15 nucleotides or fewer. The final column shows the totals just for the trimmed numbers, since all subsequent analysis was performed on reads with trimmed adapters.

|  | WGS |  | Capture |  | TOTAL |
|  | raw | trimmed | raw | trimmed | trimmed |
|---|---|---|---|---|---|
| Library 1 | 330,118,760 | 330,085,733 | 60,887,350 | 60,887,344 | 390,973,077 |
| Library 2 | 15,147,142 | 15,146,527 | 24,421,083 | 24,416,718 | 39,563,245 |
| TOTAL | 345,265,902 | 345,232,260 | 85,308,433 | 85,304,062 | 430,536,322 |

**Table S2.** Mitochondrial DNA analysis for Library 1. Sequencing reads were aligned against the National Center for Biotechnology Information (NCBI) mitochondrial DNA (mtDNA) database (18,211 sequences, downloaded Jan 3, 2026), which includes many rodent mtDNA genomes. Matching was performed using bowtie2 (version 2.5.5 with `--very-sensitive-local -N 1` arguments). The table shows hosts for which the genome fraction of the host mtDNA best-matched by reads was at least 0.1 (Breadth column), the number of best-matching reads, the coverage depth, and the formal species name with informal descriptive names in parentheses. In 588,475 cases, reads best matched *Homo* species other than sapiens due to changes in read sequences for reasons including ancient DNA damage, polymerase misincorporation during sequencing, and arbitrary tie-breaking by bowtie2 when reads match multiple targets equally well.

| Read count | Coverage |  |  | Description |
|  | Breadth | Depth (median) | Depth (mean) |  |
|---|---|---|---|---|
| 859,795 | 0.99 | 2,169 | 3747.94 | *Homo sapiens* |
| 319,832 | 0.92 | 421 | 1329.58 | *Homo sapiens neanderthalensis* |
| 149,211 | 0.87 | 90 | 609.92 | *Homo sp. altai* |
| 119,432 | 0.85 | 73 | 484.97 | *Homo heidelbergensis* |
| 20,835 | 0.54 | 1 | 87.01 | *Pan paniscus* (Bonobo) |
| 15,670 | 0.53 | 1 | 65.83 | *Pan troglodytes* (Chimpanzee) |
| 45,756 | 0.45 | 0 | 310.42 | *Penicillium coprophilum* (fungus) |
| 11,768 | 0.41 | 0 | 50.77 | *Gorilla beringei* (Eastern gorilla) |
| 4,057 | 0.28 | 0 | 16.53 | *Pongo abelii* (Sumatran orangutan) |
| 26,764 | 0.24 | 0 | 34.44 | *Picocystis salinarum* (algae) |
| 10,005 | 0.23 | 0 | 37.42 | *Pongo pygmaeus* (Bornean orangutan) |
| 7,038 | 0.23 | 0 | 28.15 | *Gorilla gorilla* (Western gorilla) |
| 5,981 | 0.22 | 0 | 22.86 | *Gorilla gorilla gorilla* |
| 2,331 | 0.17 | 0 | 8.54 | *Hylobates agilis* (Agile gibbon) |
| 4,035 | 0.13 | 0 | 14.93 | *Hylobates lar* (White-handed gibbon) |
| 1,825 | 0.12 | 0 | 7.98 | *Hylobates pileatus* (Pileated gibbon) |
| 608 | 0.11 | 0 | 2.34 | *Nomascus gabriellae* (Yellow-cheeked gibbon) |
| 4,582 | 0.11 | 0 | 14.68 | *Symphalangus syndactylus* (Gibbon) |
| 704 | 0.10 | 0 | 2.41 | *Hoolock hoolock* (Western gibbon) |

**Table S3.** Mitochondrial DNA analysis for Library 2. As in **table S2**, but for reads from Library 2, and including hosts for which the genome fraction of the host mtDNA best-matched by reads was at least 0.01.

| Read count | Coverage |  |  | Description |
|  | Breadth | Depth (median) | Depth (mean) |  |
|---|---|---|---|---|
| 105 | 0.26 | 0 | 0.43 | *Homo sapiens* |
| 57 | 0.21 | 0 | 0.36 | *Penicillium coprophilum* (fungus) |
| 807 | 0.14 | 0 | 0.98 | *Picocystis salinarum* (algae) |
| 33 | 0.09 | 0 | 0.12 | *Homo sapiens neanderthalensis* |
| 200 | 0.04 | 0 | 0.16 | *Andalucia godoyi* (soil heterotroph) |
| 14 | 0.04 | 0 | 0.05 | *Homo* sp. *altai* |
| 93 | 0.03 | 0 | 0.07 | *Histiona aroides* (protist) |
| 118 | 0.03 | 0 | 0.12 | *Ancoracysta twista* (protist) |
| 10 | 0.03 | 0 | 0.04 | *Homo heidelbergensis* |
| 36 | 0.03 | 0 | 0.14 | *Polytomella capuana* (algae) |
| 184 | 0.03 | 0 | 0.22 | *Malawimonas jakobiformis* (protist) |
| 228 | 0.03 | 0 | 0.33 | *Scytothamnus australis* (algae) |

**Table S4.** Matching read count for *Homo sapiens* and rodent host genomes. Percentages (in parentheses) are the percent of the overall number (345,232,260) of whole-genome sequencing reads for RISE254 following adapter trimming. The single-host matching read count gives the number of reads that match only with the host genome for the particular table row. The multiple-host matching read count is the number of reads that map to the host genome at all (using `bowtie2 –very-sensitive-local`); i.e., reads matching multiple hosts are included in the count for each host. The better-than-human count gives the number of reads, among those that match multiple host genomes, whose bowtie2 alignment score (the AS tag in the bowtie2 SAM output) is better for the host in the table row than it is for the human genome. Species and accession numbers are as follows: human (*Homo sapiens*; GRCh38.p14), house mouse (*Mus musculus*; GCA_964188535.1), brown rat (*Rattus norvegicus*; GCA_041222355.1), red squirrel (*Sciurus vulgaris*; GCA_902686455.2), and bank vole (*Myodes glareolus*; GCA_004368595.1).

| Host | Matching read count (% of all reads) |  |  |
|  | Single-host matches | All matches | Better-than-human matches (among all matching reads) |
|---|---|---|---|
| Human | 17,384,708 (5.04) | 21,160,222 (6.13) | N/A |
| Mouse | 127,646 (0.04) | 2,099,947 (0.61) | 43,019 (0.01) |
| Rat | 130,030 (0.04) | 2,149,805 (0.62) | 48,060 (0.01) |
| Squirrel | 83,794 (0.02) | 3,055,739 (0.89) | 13,672 (0.00) |
| Vole | 75,410 (0.02) | 1,950,858 (0.57) | 18,899 (0.00) |

**Table S5.** Virus sequences used for identifying OPV-matching reads, genome alignment, and phylogenetic inference. BCE: Before Common Era.

| **Category (count)** | **Virus** | **Sampling year** | **Accession no.** | **Reference** |
|---|---|---|---|---|
| CPXVs (4) | CPXV-GerMygEK | 2017 | LR812035.1 |  |
|  | CPXV-Ger2010MKY | 2010 | LT896721.1 |  |
|  | CPXV-Brighton Red | 1937 | NC_003663.2 |  |
|  | CPXV-NoH2 | 2001 | OM460002.1 |  |
| ECTVs (13) | ECTV-C-Tan-GD01 | 2009 | C_AA104801.1 |  |
|  | ECTV-ERPV | 1987 | JQ410350.1 |  |
|  | ECTV-Naval | 1996 | KJ563295.1 |  |
|  | ECTV-Hampstead | 1930 | KY554976.1 |  |
|  | ECTV-WH | 2012 | MN912466.1 |  |
|  | ECTV-Moscow | 1947 | NC_004105.1 |  |
|  | ECTV-Ishibashi | 1966 | OU343113.1 |  |
|  | ECTV-Mp5 | 1994 | OU343155.1 |  |
|  | ECTV-Mill Hill | 1951 | OU343156.1 |  |
|  | ECTV-Mp4 | 1976 | OU343157.1 |  |
|  | ECTV-Mp1 | 1976 | OU343158.1 |  |
|  | ECTV-MouKre | 2008 | OU343159.1 |  |
|  | ECTV-Shanghai | 2023 | PRJNA996898 | (*65*) |
| Italian OPVs (2) | OPV-Abatino | 2015 | NC_055231.1 |  |
|  | OPV-Tuscany | 2017 | - | (*20*) |
| This study (1) | OPV-RISE254 | 1991 BCE | - | (*24*) |
| Additional Old World OPVs (8) | AKMV | 2013 | NC_055230.1 |  |
|  | VARV | 1967 | NC_001611.1 |  |
|  | CMLV | 1996 | NC_003391.1 |  |
|  | TATV | 1968 | NC_008291.1 |  |
|  | VACV-Western Reserve | 1949 | NC_006998.1 |  |
|  | HPXV | 1976 | NC_066642.1 |  |
|  | MPXV-1 | 1996 | NC_003310.1 |  |
|  | MPXV-2 | 2018 | NC_063383.1 |  |
| New World OPVs (4) | BRPV | 2015 | MN240300.1 |  |
|  | VPXV | 1985 | NC_031033.1 |  |
|  | RCNV | 1964 | NC_027213.1 |  |
|  | SKPV | 1978 | NC_031038.1 |  |

**Table S6.** Sequencing reads matching CPXV-BR that do not match OPV-RISE254. There were 335 sequencing reads matching CPXV-Brighton Red (NC_003663.2; CPXV-BR) outside its inverted terminal repeat regions that did not match the OPV-RISE254 consensus. To check whether these mapped to a CPXV-BR gene not present in OPV-Abatino (the initial reference we used for consensus calling), we investigated where the reads mapped to in the CPXV-BR genome. The table columns show: the genome regions mapped, the length of the mapped regions (in nucleotides), the maximum read depth and number of reads mapping to the region, the CPXV-BR genes involved (if any), the corresponding OPG gene numbering (according to Senkevich et al. (*26*)), the genome strand, and some details regarding the position in the gene or genome. Only regions with at least three matching reads are shown. The three regions with the highest coverage (ranging from 80 to 80 reads) are all intergenic. It is clear that only very short regions with low read counts correspond to CPXV-BR genes. Thus the RISE254 reads do not show the presence of any CPXV-BR-like gene not present in OPV-Abatino.

| Region | Length (nt) | Peak depth | Reads | CPXV-BR gene(s) | OPG | Strand | Position in gene |
|---|---|---|---|---|---|---|---|
| 9518-9570 | 53 | 80 | 80 | 009 / 010 (intergenic) | 005 / 006 | - / - | 43 nt beyond the gene's 5' end / 84 nt before the gene's 3' end |
| 127761-127830 | 70 | 8 | 8 | 133 | 127 | - | nt 1-37 of 675 (0-5%) |
| 127761-127830 | 70 | 8 | 8 | 134 | 128 | - | nt 195-231 of 231 (84-100%) |
| 155811-155870 | 60 | 28 | 28 | 159 | 153 | - | nt 99-158 of 579 (17-27%) |
| 193951-193983 | 33 | 19 | 19 | 208 / 209 (intergenic) | 200 / 201 | + / + | 27 nt beyond the gene's 3' end / 23 nt before the gene's 5' end |
| 204667-204727 | 61 | 89 | 89 | 217 / 218 (intergenic) | 208 / 209 | + / + | 33 nt beyond the gene's 3' end / 65 nt before the gene's 5' end |
| 208920-208984 | 65 | 3 | 3 | 219 | 210 | + | nt 3301-3365 of 5760 (57-58%) |
| 214934-214983 | 50 | 88 | 88 | 221 / 222 (intergenic) | 212 / 005 | + / + | 555 nt beyond the gene's 3' end / 42 nt before the gene's 5' end |

**Table S7.**
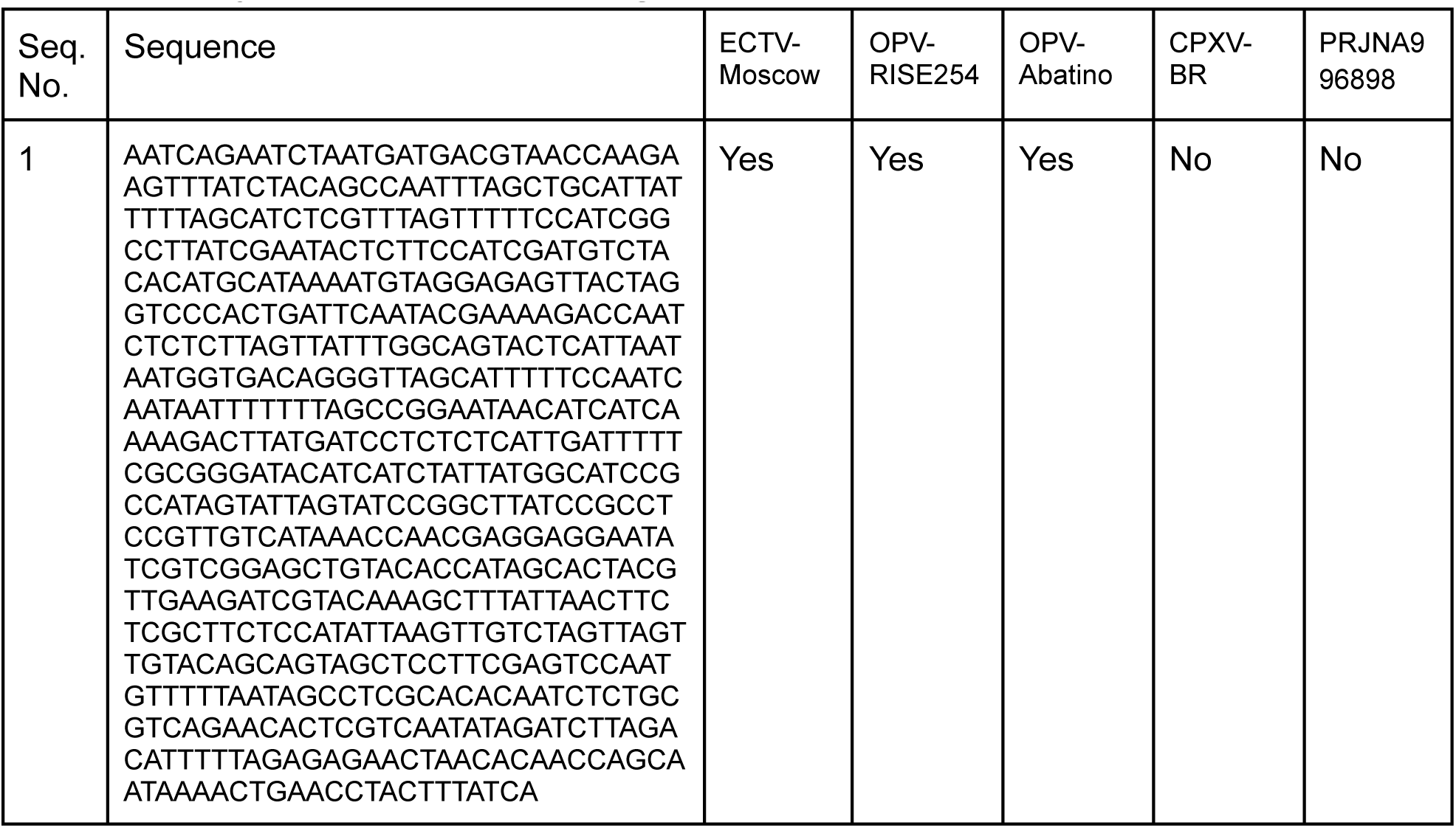
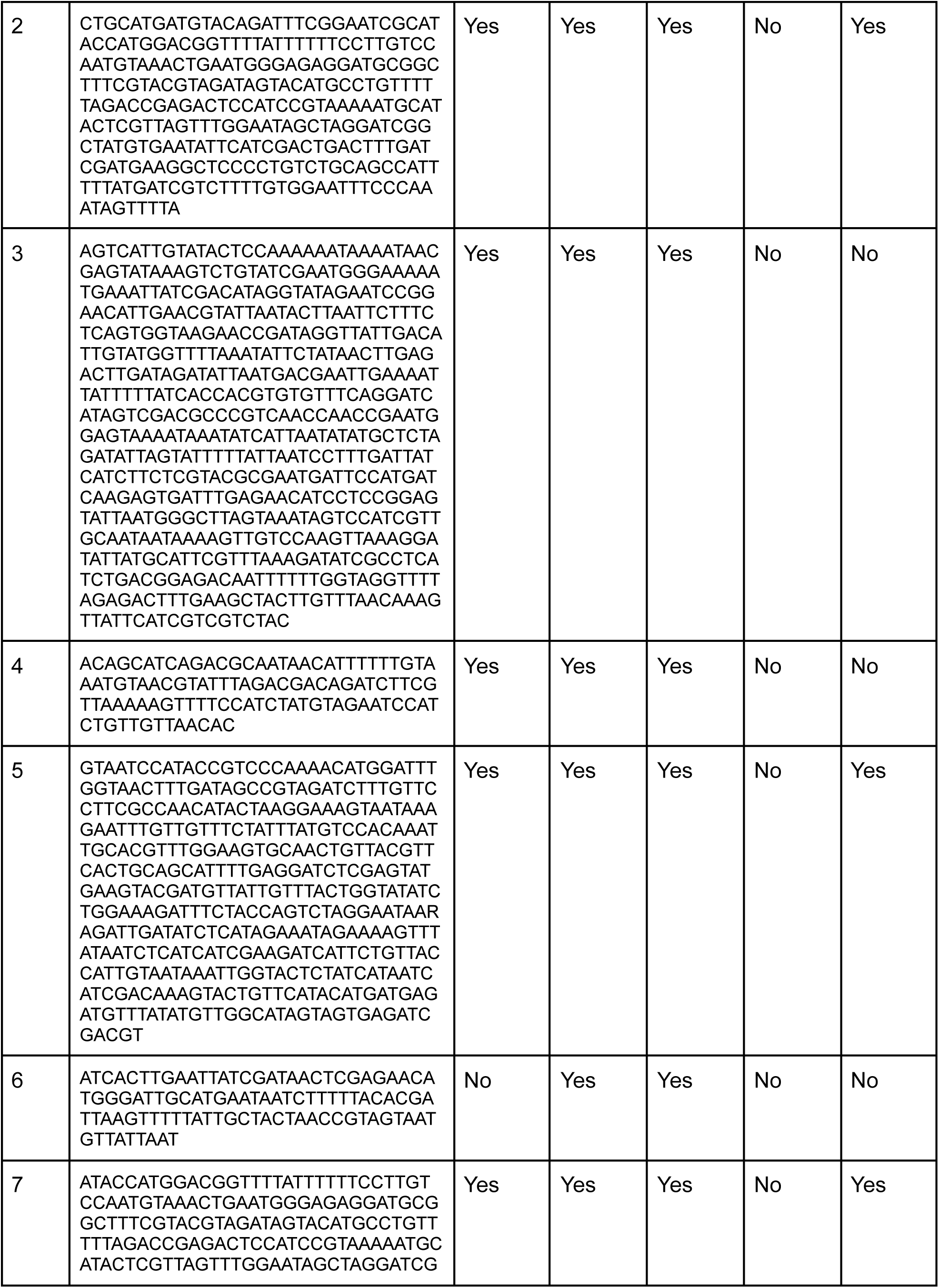
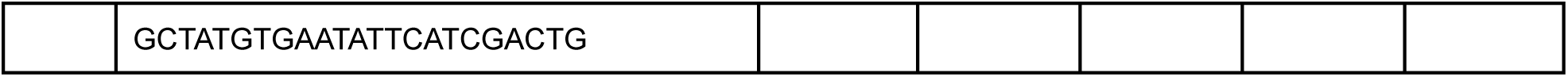
Query sequences used for Logan Search.

**Table S8.** Mitochondrial DNA analysis for Shanghai SRA data. ECTV genome reads were discovered in human lung carcinoma sequencing data deposited by Shanghai Chest Hospital in May 2023 (BioProject PRJNA996898). To check for possible non-human contamination, all FASTQ sequences were aligned against the National Center for Biotechnology Information mitochondrial DNA (mtDNA) database (18,211 sequences, downloaded Jan 3, 2026) using Bowtie2 (version 2.5.5 with `--very-fast --end-to-end` arguments). The table shows the host species where sequencing reads covered at least 10% of their mtDNA genome, the matching read count, the coverage depth, and the formal species name together with an informal descriptive name in cases that are non-obvious. No rodent mtDNA genome was matched. Note the matches against three long-extinct (non-human) *Homo* species and various primate species. These clearly off-target false-positive matches likely stem from two sources: 1) transcription misincorporation during sample preparation or sequencing error, or 2) the bowtie2 algorithm breaking ties arbitrarily when reads match multiple references equally well.

| Read count | Coverage |  |  | Description |
|  | Breadth | Depth (median) | Depth (mean) |  |
|---|---|---|---|---|
| 3,174,360 | 1.00 | 30156 | 28,714.27 | *Homo sapiens* |
| 271,131 | 0.98 | 231 | 2,453.21 | *Homo sapiens neanderthalensis* |
| 24,940 | 0.96 | 26 | 225.53 | *Homo heidelbergensis* |
| 29,784 | 0.93 | 15 | 269.15 | *Homo* sp. *Altai* |
| 6,627 | 0.74 | 6 | 59.75 | *Pan paniscus* (Bonobo) |
| 14,638 | 0.69 | 5 | 131.92 | *Pan troglodytes* (Chimpanzee) |
| 822 | 0.64 | 3 | 7.96 | *Gorilla beringei* (Eastern gorilla) |
| 276 | 0.6 | 2 | 2.64 | *Valentia hoffmanni* (insect) |
| 10,292 | 0.54 | 1 | 93.4 | *Gorilla gorilla* (Western gorilla) |
| 12,274 | 0.51 | 2 | 111.68 | *Gorilla gorilla gorilla* |
| 32 | 0.29 | 0 | 0.35 | *Caenorhabditis elegans* (roundworm) |
| 17,654 | 0.26 | 0 | 305.57 | *Penicillium coprophilum* (fungus) |
| 92 | 0.21 | 0 | 0.83 | *Pongo abelii* (Sumatran orangutan) |
| 73 | 0.18 | 0 | 0.66 | *Hylobates lar* (White-handed gibbon) |
| 1,114 | 0.17 | 0 | 10.1 | *Symphalangus syndactylus* (Gibbon) |
| 181 | 0.15 | 0 | 1.65 | *Pongo pygmaeus* (Bornean orangutan) |
| 175 | 0.14 | 0 | 1.59 | *Nomascus gabriellae* (Yellow-cheeked gibbon) |
| 115 | 0.14 | 0 | 1.04 | *Hylobates agilis* (Agile gibbon) |
| 388 | 0.13 | 0 | 3.52 | *Hoolock leuconedys* (Eastern hoolock gibbon) |
| 72 | 0.13 | 0 | 0.65 | *Hylobates pileatus* (Pileated gibbon) |
| 229 | 0.11 | 0 | 2.08 | *Hoolock leuconedys* x *Hoolock tianxing* (gibbon cross) |
| 501 | 0.11 | 0 | 4.55 | *Hoolock hoolock* (Western gibbon) |

**Table S9.**
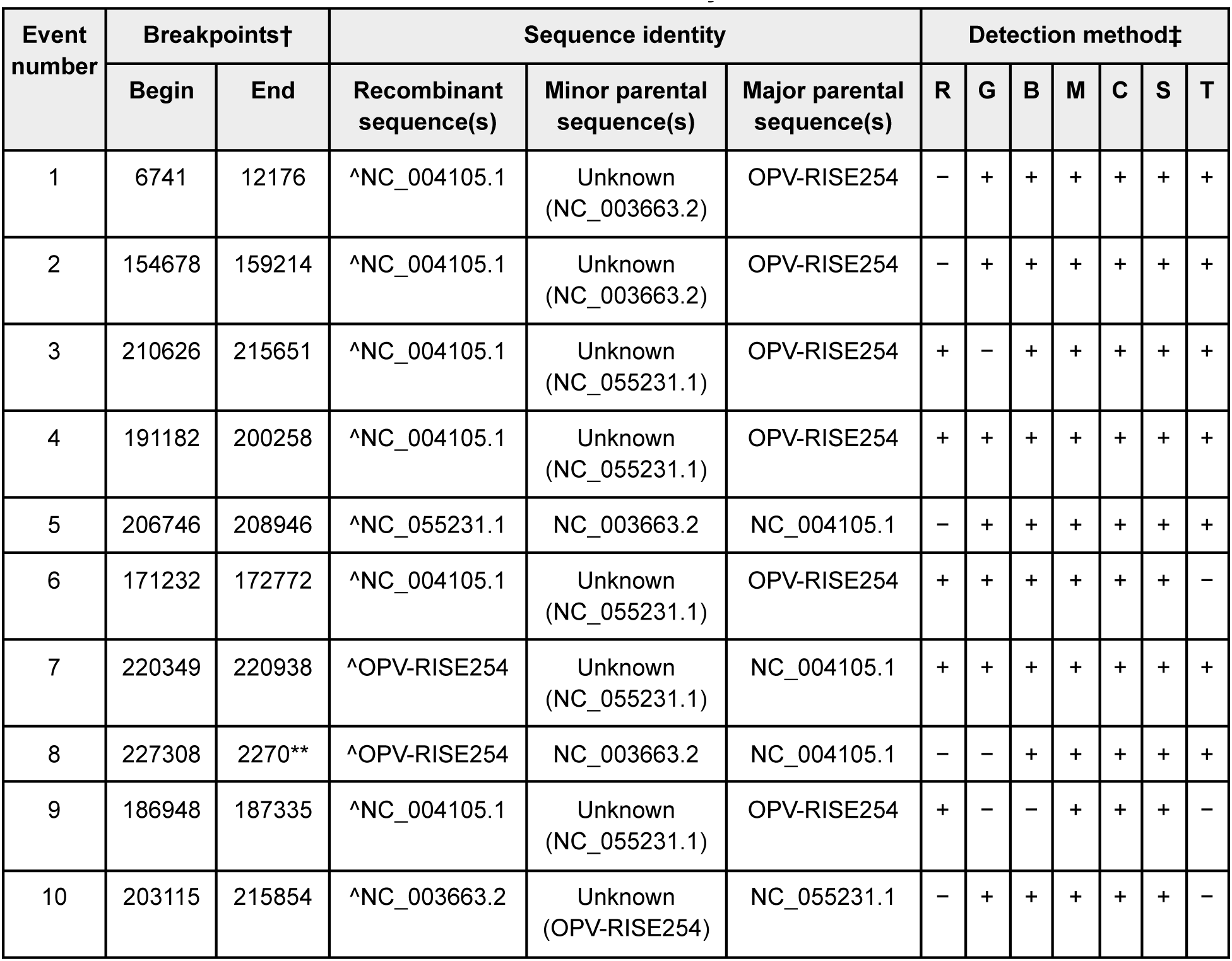
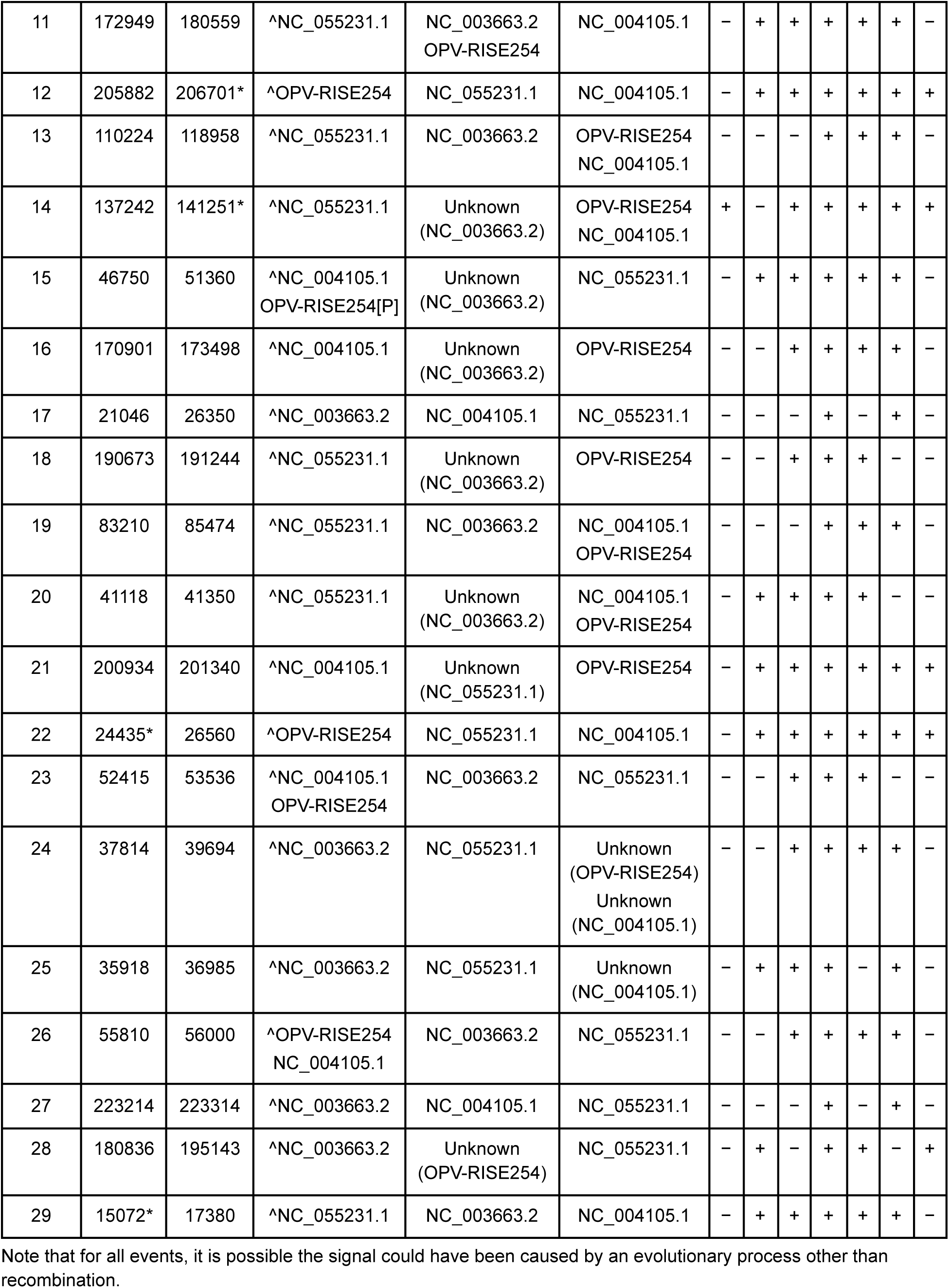
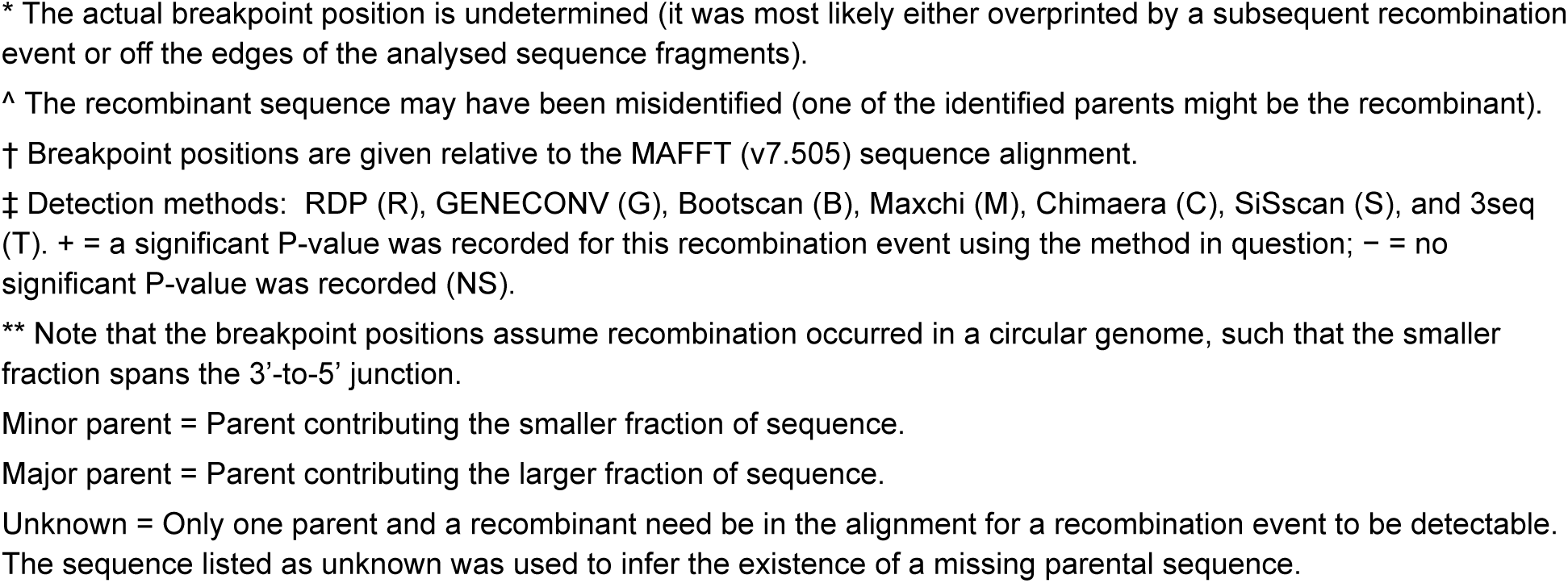
Putative recombination events detected by RDP5.

| **Event number** | **Breakpoints†** |  | **Sequence identity** |  |  | **Detection method‡** |  |  |  |  |  |  |
|  | **Begin** | **End** | **Recombinant sequence(s)** | **Minor parental sequence(s)** | **Major parental sequence(s)** | **R** | **G** | **B** | **M** | **C** | **S** | **T** |
|---|---|---|---|---|---|---|---|---|---|---|---|---|
| 1 | 6741 | 12176 | ^NC_004105.1 | Unknown (NC_003663.2) | OPV-RISE254 | − | + | + | + | + | + | + |
| 2 | 154678 | 159214 | ^NC_004105.1 | Unknown (NC_003663.2) | OPV-RISE254 | − | + | + | + | + | + | + |
| 3 | 210626 | 215651 | ^NC_004105.1 | Unknown (NC_055231.1) | OPV-RISE254 | + | − | + | + | + | + | + |
| 4 | 191182 | 200258 | ^NC_004105.1 | Unknown (NC_055231.1) | OPV-RISE254 | + | + | + | + | + | + | + |
| 5 | 206746 | 208946 | ^NC_055231.1 | NC_003663.2 | NC_004105.1 | − | + | + | + | + | + | + |
| 6 | 171232 | 172772 | ^NC_004105.1 | Unknown (NC_055231.1) | OPV-RISE254 | + | + | + | + | + | + | − |
| 7 | 220349 | 220938 | ^OPV-RISE254 | Unknown (NC_055231.1) | NC_004105.1 | + | + | + | + | + | + | + |
| 8 | 227308 | 2270** | ^OPV-RISE254 | NC_003663.2 | NC_004105.1 | − | − | + | + | + | + | + |
| 9 | 186948 | 187335 | ^NC_004105.1 | Unknown (NC_055231.1) | OPV-RISE254 | + | − | − | + | + | + | − |
| 10 | 203115 | 215854 | ^NC_003663.2 | Unknown (OPV-RISE254) | NC_055231.1 | − | + | + | + | + | + | − |
| 11 | 172949 | 180559 | ^NC_055231.1 | NC_003663.2<br>OPV-RISE254 | NC_004105.1 | − | + | + | + | + | + | − |
| 12 | 205882 | 206701* | ^OPV-RISE254 | NC_055231.1 | NC_004105.1 | − | + | + | + | + | + | + |
| 13 | 110224 | 118958 | ^NC_055231.1 | NC_003663.2 | OPV-RISE254<br>NC_004105.1 | − | − | − | + | + | + | − |
| 14 | 137242 | 141251* | ^NC_055231.1 | Unknown (NC_003663.2) | OPV-RISE254<br>NC_004105.1 | + | − | + | + | + | + | + |
| 15 | 46750 | 51360 | ^NC_004105.1<br>OPV-RISE254[P] | Unknown (NC_003663.2) | NC_055231.1 | − | + | + | + | + | + | − |
| 16 | 170901 | 173498 | ^NC_004105.1 | Unknown (NC_003663.2) | OPV-RISE254 | − | − | + | + | + | + | − |
| 17 | 21046 | 26350 | ^NC_003663.2 | NC_004105.1 | NC_055231.1 | − | − | − | + | − | + | − |
| 18 | 190673 | 191244 | ^NC_055231.1 | Unknown (NC_003663.2) | OPV-RISE254 | − | − | + | + | + | − | − |
| 19 | 83210 | 85474 | ^NC_055231.1 | NC_003663.2 | NC_004105.1<br>OPV-RISE254 | − | − | − | + | + | + | − |
| 20 | 41118 | 41350 | ^NC_055231.1 | Unknown (NC_003663.2) | NC_004105.1<br>OPV-RISE254 | − | + | + | + | + | − | − |
| 21 | 200934 | 201340 | ^NC_004105.1 | Unknown (NC_055231.1) | OPV-RISE254 | − | + | + | + | + | + | + |
| 22 | 24435* | 26560 | ^OPV-RISE254 | NC_055231.1 | NC_004105.1 | − | + | + | + | + | + | + |
| 23 | 52415 | 53536 | ^NC_004105.1<br>OPV-RISE254 | NC_003663.2 | NC_055231.1 | − | − | + | + | + | − | − |
| 24 | 37814 | 39694 | ^NC_003663.2 | NC_055231.1 | Unknown (OPV-RISE254)<br>Unknown (NC_004105.1) | − | − | + | + | + | + | − |
| 25 | 35918 | 36985 | ^NC_003663.2 | NC_055231.1 | Unknown (NC_004105.1) | − | + | + | + | − | + | − |
| 26 | 55810 | 56000 | ^OPV-RISE254<br>NC_004105.1 | NC_003663.2 | NC_055231.1 | − | − | + | + | + | + | − |
| 27 | 223214 | 223314 | ^NC_003663.2 | NC_004105.1 | NC_055231.1 | − | − | − | + | − | + | − |
| 28 | 180836 | 195143 | ^NC_003663.2 | Unknown (OPV-RISE254) | NC_055231.1 | − | + | − | + | + | − | + |
| 29 | 15072* | 17380 | ^NC_055231.1 | NC_003663.2 | NC_004105.1 | − | + | + | + | + | + | − |

Note that for all events, it is possible the signal could have been caused by an evolutionary process other than recombination.
\* The actual breakpoint position is undetermined (it was most likely either overprinted by a subsequent recombination event or off the edges of the analysed sequence fragments).
^ The recombinant sequence may have been misidentified (one of the identified parents might be the recombinant).
† Breakpoint positions are given relative to the MAFFT (v7.505) sequence alignment.
‡ Detection methods:  RDP (R), GENECONV (G), Bootscan (B), Maxchi (M), Chimaera (C), SiSscan (S), and 3seq (T). + = a significant P-value was recorded for this recombination event using the method in question; − = no significant P-value was recorded (NS).
\*\* Note that the breakpoint positions assume recombination occurred in a circular genome, such that the smaller fraction spans the 3’-to-5’ junction.
Minor parent = Parent contributing the smaller fraction of sequence.
Major parent = Parent contributing the larger fraction of sequence.
Unknown = Only one parent and a recombinant need be in the alignment for a recombination event to be detectable. The sequence listed as unknown was used to infer the existence of a missing parental sequence.

**Table S10.**
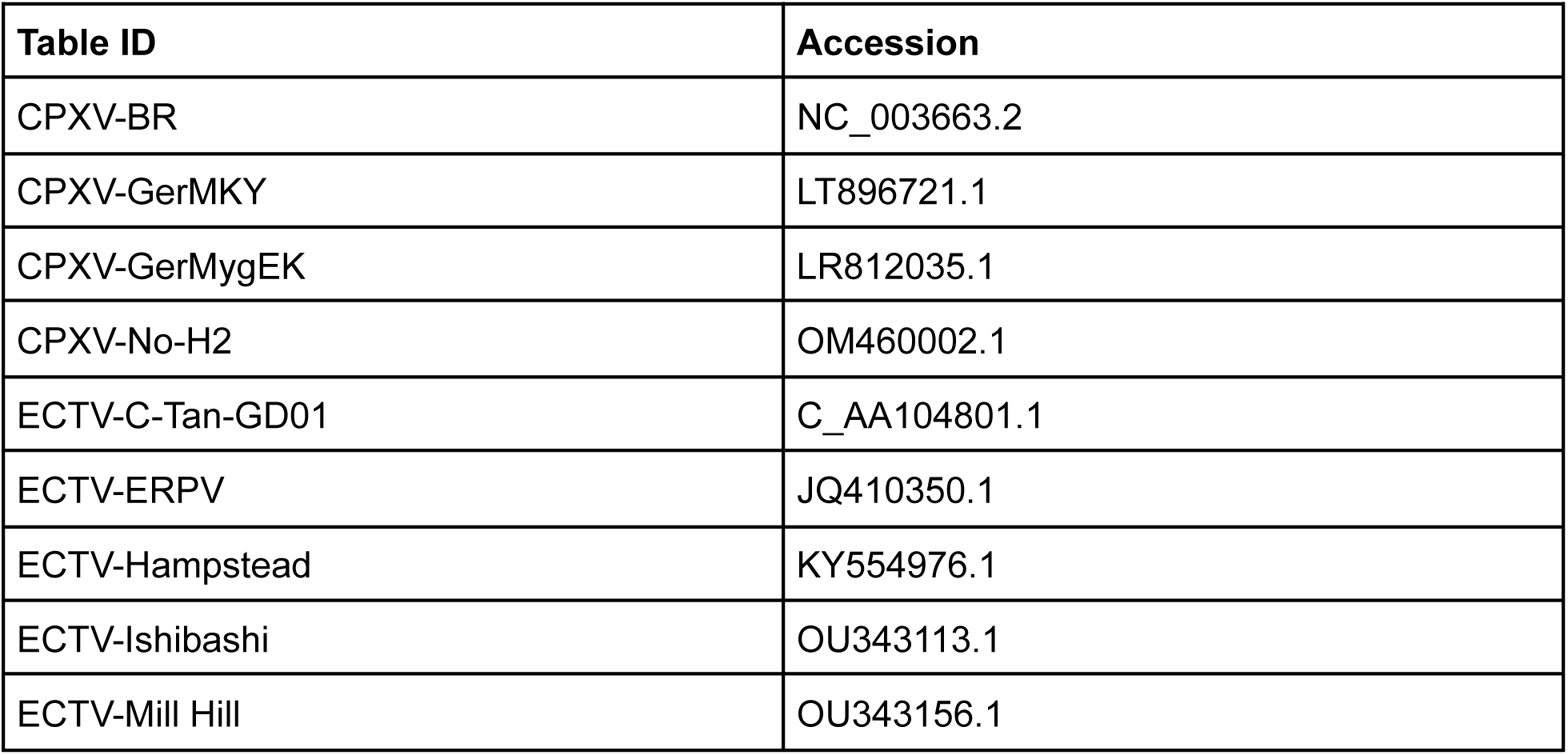
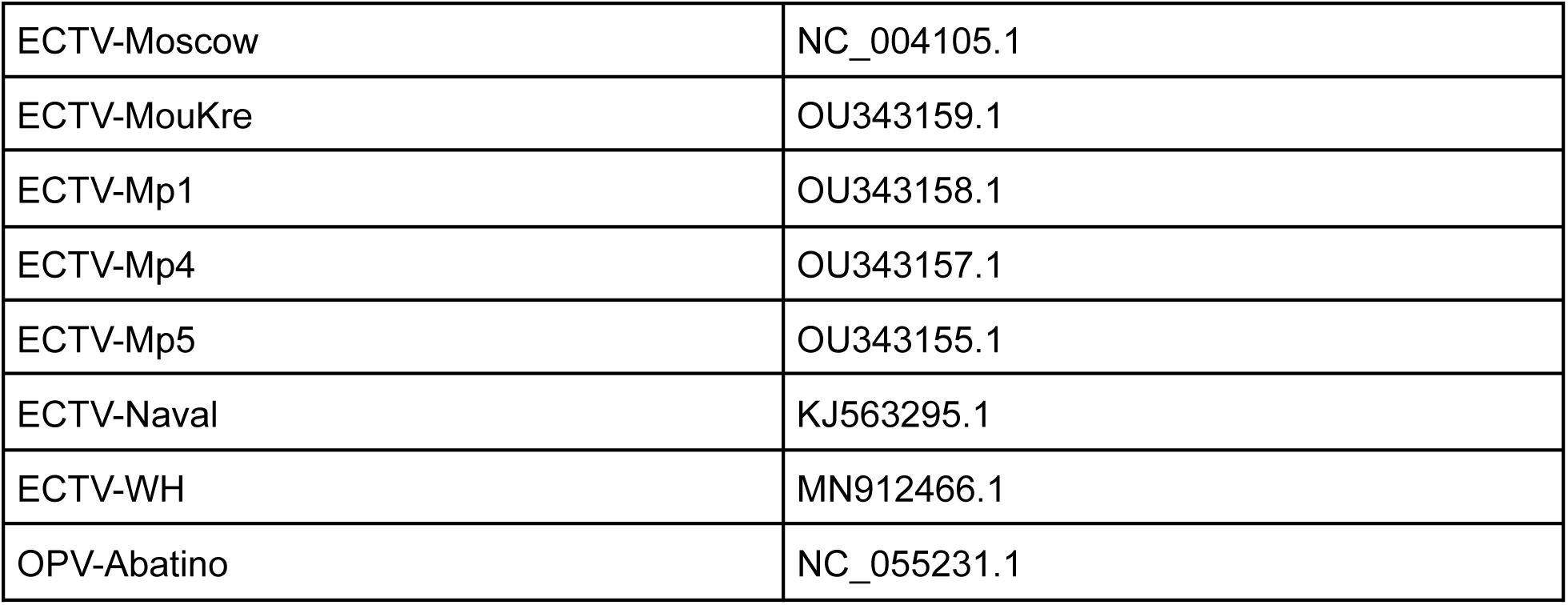
Genome nucleotide identity. The Digital Supplement contains a folder, nt-identity-tables, containing HTML and TAB-separated value files giving details of nucleotide level matching between whole genomes and the central 102 kb core region. In computing the identity fraction between aligned sequences, the numerator is the sum of the number of identical nucleotides plus the number of ambiguously-matching nucleotides. The number of non-gap non-no-coverage nucleotides found in the first sequence (that of the table row) is used as the denominator. This makes it possible to see the percentages of either A or B that are matched by comparing the value in row A / column B with that in row B /column A. The values will in general not be symmetric. All files contain pairwise comparisons between OPV-RISE254, OPV-Tuscany, OPV-Abatino, and 13 ECTV genomes. Files with “ceir” in their names also include matches against four CPXV sequences. The following accession numbers correspond to the short IDs of the sequences in the supplementary files.

**Table S11.**
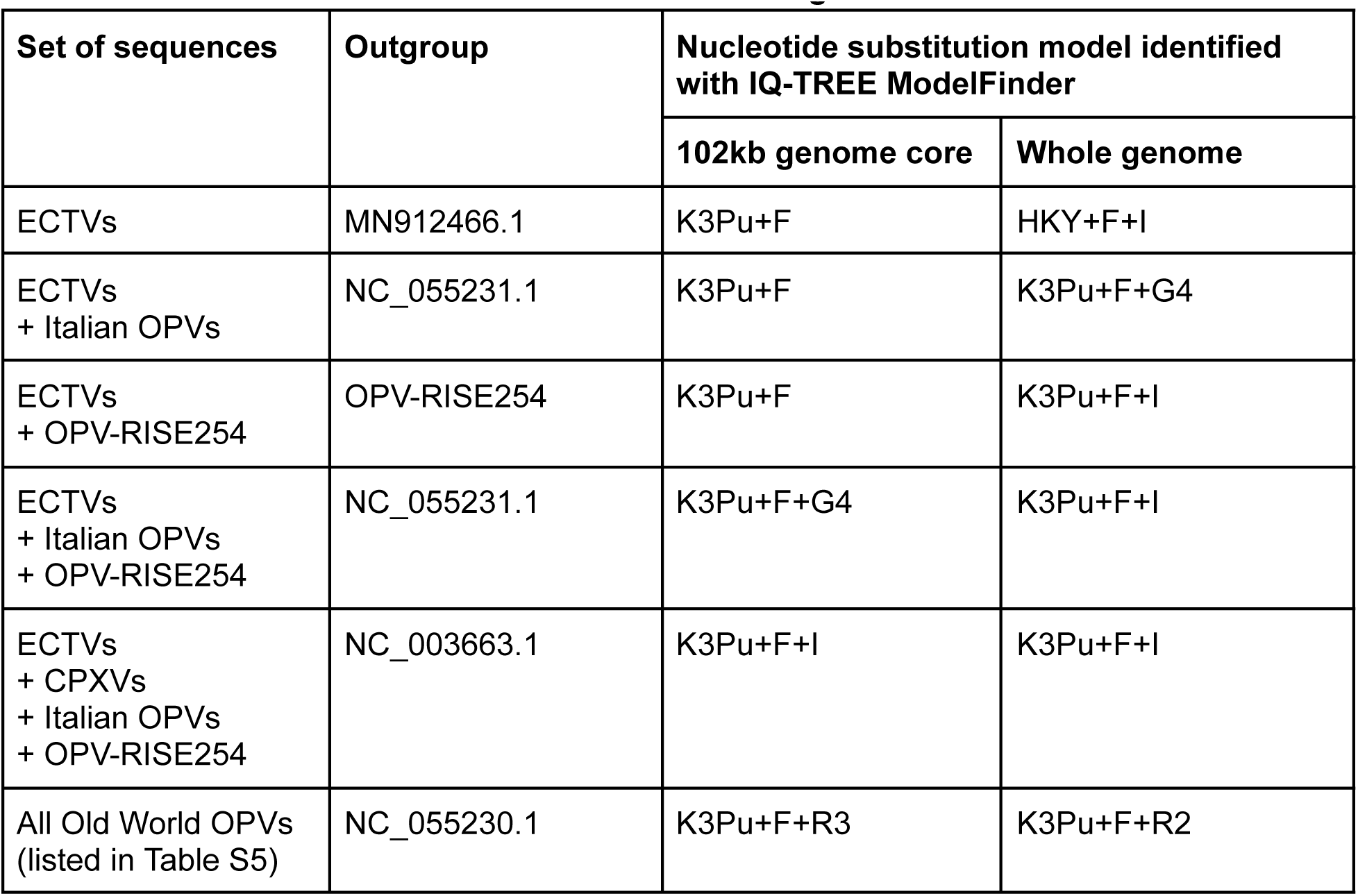
Nucleotide substitution models for OPV alignments.

| **Set of sequences** | **Outgroup** | **Nucleotide substitution model identified with IQ-TREE ModelFinder** |  |
|  |  | **102kb genome core** | **Whole genome** |
|---|---|---|---|
| ECTVs | MN912466.1 | K3Pu+F | HKY+F+I |
| ECTVs<br>+ Italian OPVs | NC_055231.1 | K3Pu+F | K3Pu+F+G4 |
| ECTVs<br>+ OPV-RISE254 | OPV-RISE254 | K3Pu+F | K3Pu+F+I |
| ECTVs<br>+ Italian OPVs<br>+ OPV-RISE254 | NC_055231.1 | K3Pu+F+G4 | K3Pu+F+I |
| ECTVs<br>+ CPXVs<br>+ Italian OPVs<br>+ OPV-RISE254 | NC_003663.1 | K3Pu+F+I | K3Pu+F+I |
| All Old World OPVs (listed in Table S5) | NC_055230.1 | K3Pu+F+R3 | K3Pu+F+R2 |

**Table S12.** Summary values of BEAST runs.

| **Sequences** | **Pop. model** | **Clock rate prior (mean)** | **Clock rate prior (95%HDPI)** | **Clock rate posterior (mean)** | **Clock rate posterior (95%HDPI)** | **ECTV tMRCA (mean)** | **ECTV tMRCA (95%HDPI)** |
|---|---|---|---|---|---|---|---|
| ECTVs | Bayesian Skyline | 1.43E-06 | [1.22E-07, 6.14E-06] | 1.38E-06 | [6.4879E-7, 2.1126E-6] | 303.2157 | [171.7257, 475.7828] |
| ECTVs | Bayesian Skyline | 1.43E-06 | [2.45E-08, 8.75E-06] | 1.38E-06 | [6.2885E-7, 2.1591E-6] | 307.3198 | [166.3743, 486.1003] |
| ECTVs | Constant | 1.43E-06 | [1.22E-07, 6.14E-06] | 1.47E-06 | [8.0658E-7, 2.1532E-6] | 284.1855 | [170.7865, 415.1866] |
| ECTVs | Constant | 1.43E-06 | [2.45E-08, 8.75E-06] | 1.47E-06 | [7.9117E-7, 2.1681E-6] | 285.4990 | [173.5436, 424.8730] |
| ECTVs<br>+ Italian OPVs | Bayesian Skyline | 2.32E-06 | [1.98E-07, 9.97E-06] | 1.33E-06 | [6.5245E-7, 2.0312E-6] | 320.6846 | [184.4132, 505.0527] |
| ECTVs<br>+ Italian OPVs | Bayesian Skyline | 2.32E-06 | [3.97E-08, 1.42E-05] | 1.28E-06 | [5.4995E-7, 2.0218E-6] | 339.9527 | [180.1542, 558.6221] |
| ECTVs<br>+ Italian OPVs | Constant | 2.32E-06 | [1.98E-07, 9.97E-06] | 1.36E-06 | [6.1725E-7, 2.1027E-6] | 324.9278 | [175.4590, 524.3626] |
| ECTVs<br>+ Italian OPVs | Constant | 2.32E-06 | [3.97E-08, 1.42E-05] | 1.30E-06 | [4.6420E-7, 2.1097E-6] | 366.2001 | [172.4820, 638.8121] |
| ECTVs<br>+ OPV-RISE254 | Bayesian Skyline | 1.88E-06 | [1.61E-07, 8.10E-06] | 1.81E-06 | [1.5133E-6, 2.0492E-6] | 227.8351 | [179.5090, 277.1687] |
| ECTVs<br>+ OPV-RISE254 | Bayesian Skyline | 1.88E-06 | [3.23E-08, 1.16E-05] | 1.82E-06 | [1.5291E-6, 2.0526E-6] | 227.3711 | [181.4097, 276.8639] |
| ECTVs<br>+ OPV-RISE254 | Constant | 1.88E-06 | [1.61E-07, 8.10E-06] | 1.82E-06 | [1.5738E-6, 2.0203E-6] | 227.6011 | [184.2231, 272.7133] |
| ECTVs<br>+ OPV-RISE254 | Constant | 1.88E-06 | [3.23E-08, 1.16E-05] | 1.82E-06 | [1.5834E-6, 2.0282E-6] | 227.5473 | [185.9719, 273.5513] |
| ECTVs<br>+ Italian OPVs<br>+ OPV-RISE254 | Bayesian Skyline | 9.36E-07 | [7.99E-08, 4.03E-06] | 9.52E-07 | [8.1297E-7, 1.0942E-6] | 400.0918 | [314.4360, 491.8271] |
| ECTVs<br>+ Italian OPVs<br>+ OPV-RISE254 | Bayesian Skyline | 9.36E-07 | [1.61E-08, 5.75E-06] | 9.52E-07 | [8.0786E-7, 1.0912E-6] | 399.8770 | [313.8908, 491.5205] |
| ECTVs<br>+ Italian OPVs<br>+ OPV-RISE254 | Constant | 9.36E-07 | [7.99E-08, 4.03E-06] | 9.53E-07 | [8.1368E-7, 1.0995E-6] | 408.3163 | [319.2862, 499.9991] |
| ECTVs<br>+ Italian OPVs<br>+ OPV-RISE254 | Constant | 9.36E-07 | [1.61E-08, 5.75E-06] | 9.53E-07 | [8.0951E-7, 1.0946E-6] | 408.7727 | [320.0589, 500.1840] |

## Notes

### Competing Interest Statement

The authors have declared no competing interest.

