## Supplementary data files for "Orthopoxvirus in a Bronze Age human": analyze-BEAST-output.py

```
import marimo

__generated_with = "0.16.5"
app = marimo.App(width="medium")


@app.cell
def _():
    import pandas as pd
    import plotly.graph_objects as go
    import numpy as np
    return go, np, pd


@app.cell
def _(pd):
    # import the .tsv file
    df = pd.read_csv('BEAST-output-to-analyze.tsv', sep='\t')

    # drop any completely empty rows
    df = df.dropna(how='all')


    # function to parse HDPI ranges like "[2.15E-7, 5.76E-6]" into lower and upper bounds
    def parse_hdpi(hdpi_str):
        if pd.isna(hdpi_str) or hdpi_str == 'n/a':
            return None, None

        # remove brackets and split by comma
        cleaned = str(hdpi_str).strip('[]')
        parts = cleaned.split(',')

        if len(parts) == 2:
            try:
                lower = float(parts[0].strip())
                upper = float(parts[1].strip())
                return lower, upper
            except ValueError:
                return None, None
        return None, None

    # parse the HDPI columns
    df[['clockRatePrior_95HDPI_lower', 'clockRatePrior_95HDPI_upper']] = df['clockRatePrior_95HDPI'].apply(
        lambda x: pd.Series(parse_hdpi(x))
    )

    df[['clockRatePosterior_95HDPI_lower', 'clockRatePosterior_95HDPI_upper']] = df['clockRatePosterior_95HDPI'].apply(
        lambda x: pd.Series(parse_hdpi(x))
    )

    df[['treeHeight_95HDPI_lower', 'treeHeight_95HDPI_upper']] = df['treeHeight_95HDPI'].apply(
        lambda x: pd.Series(parse_hdpi(x))
    )

    df[['AsiaEuroTMRCA_95HDPI_lower', 'AsiaEuroTMRCA_95HDPI_upper']] = df['AsiaEuroTMRCA_95HDPI'].apply(
        lambda x: pd.Series(parse_hdpi(x))
    )

    # drop the original HDPI columns since we've split them
    df = df.drop(['clockRatePrior_95HDPI', 'clockRatePosterior_95HDPI', 'treeHeight_95HDPI', 'AsiaEuroTMRCA_95HDPI'], axis=1)

    # Convert numeric columns to proper data types
    numeric_columns = ['clockRatePrior_mean', 'clockRatePosterior_mean', 'treeHeight_mean',
                       'clockRatePrior_95HDPI_lower', 'clockRatePrior_95HDPI_upper',
                       'clockRatePosterior_95HDPI_lower', 'clockRatePosterior_95HDPI_upper',
                       'treeHeight_95HDPI_lower', 'treeHeight_95HDPI_upper']

    for col in numeric_columns:
        df[col] = pd.to_numeric(df[col], errors='coerce')

    # print the DataFrame info
    print("DataFrame shape:", df.shape)
    print("\nDataFrame:")
    print(df)
    print("\nColumn names:")
    print(df.columns.tolist())
    print("\nData types:")
    print(df.dtypes)
    return (df,)


@app.cell
def _(df, np):
    # first, let's clean the data by removing rows with n/a values
    print("Original DataFrame shape:", df.shape)
    print("Rows with any NaN values:", df.isna().any(axis=1).sum())

    # For most analyses, we need complete data
    df_clean = df.dropna().copy()

    # Only the sigma=1.5 runs are plotted: the sigma=1.0 runs differ little from
    # them and the wider prior is the more informative one.
    df_clean = df_clean[df_clean['clockRatePrior_sigma'] == 1.5].copy()
    print("Cleaned DataFrame shape:", df_clean.shape)

    # For AsiaEuroTMRCA analysis, we can include Mavian_et_al even if other columns are missing
    df_asia_euro = df.dropna(subset=['AsiaEuroTMRCA_mean', 'AsiaEuroTMRCA_95HDPI_lower', 'AsiaEuroTMRCA_95HDPI_upper']).copy()
    # keep sigma=1.5 runs plus the published Mavian et al. row (which has no sigma)
    df_asia_euro = df_asia_euro[
        df_asia_euro['clockRatePrior_sigma'].isna() | (df_asia_euro['clockRatePrior_sigma'] == 1.5)
    ].copy()
    print("DataFrame for AsiaEuroTMRCA analysis shape:", df_asia_euro.shape)

    if df_clean.empty:
        print("WARNING: df_clean is empty after dropping NaN values!")
        print("Let's see which columns have NaN values:")
        for check_col in df.columns:
            nan_count = df[check_col].isna().sum()
            if nan_count > 0:
                print(f"  {check_col}: {nan_count} NaN values")

        # Let's try a different approach - only drop rows where ALL important columns are NaN
        important_cols = ['clockRatePosterior_mean', 'treeHeight_mean', 'AsiaEuroTMRCA_mean']
        df_clean = df.dropna(subset=important_cols).copy()
        print(f"After dropping only rows with NaN in {important_cols}: {df_clean.shape}")

    if not df_clean.empty:
        # create a combined grouping variable for better x-axis labels
        df_clean['group_label'] = (df_clean['sequences'] + '_' + 
                                  df_clean['populationModel'] + '_' + 
                                  df_clean['clockRatePrior_sigma'].astype(str))

        # sort by sequences, then populationModel, then clockRatePrior_sigma for consistent ordering
        df_clean = df_clean.sort_values(['sequences', 'populationModel', 'clockRatePrior_sigma'])

        # get unique groups for x-axis positioning
        unique_groups = df_clean['group_label'].unique()
        n_groups = len(unique_groups)

        print("Group labels created:", unique_groups)
        print("Sample of df_clean:")
        print(df_clean[['group_label', 'clockRatePosterior_mean', 'treeHeight_mean', 'AsiaEuroTMRCA_mean']].head())
    else:
        unique_groups = []
        n_groups = 0

    # Create group labels for AsiaEuroTMRCA data (including Mavian_et_al)
    if not df_asia_euro.empty:
        # Handle missing clockRatePrior_sigma for Mavian_et_al
        df_asia_euro['clockRatePrior_sigma_str'] = df_asia_euro['clockRatePrior_sigma'].fillna('n/a').astype(str)
        df_asia_euro['group_label_asia_euro'] = (df_asia_euro['sequences'] + '_' + 
                                                df_asia_euro['populationModel'] + '_' + 
                                                df_asia_euro['clockRatePrior_sigma_str'])

        # sort by sequences, then populationModel, then clockRatePrior_sigma for consistent ordering
        df_asia_euro = df_asia_euro.sort_values(['sequences', 'populationModel', 'clockRatePrior_sigma'], na_position='last')

        # get unique groups for x-axis positioning
        unique_groups_asia_euro = df_asia_euro['group_label_asia_euro'].unique()

        print("AsiaEuro group labels created:", unique_groups_asia_euro)
    else:
        unique_groups_asia_euro = []

    # create x-positions for each group, with space for side-by-side boxes
    x_positions = np.arange(n_groups)

    # define colors function
    def get_colors(sigma_val, rate_type):
        if rate_type == 'prior':
            return 'darkred' if sigma_val == 1.5 else 'lightcoral'
        else:  # rate_type == 'rate'
            return 'darkblue' if sigma_val == 1.5 else 'lightblue'
    return (
        df_asia_euro,
        df_clean,
        get_colors,
        unique_groups,
        unique_groups_asia_euro,
    )


@app.cell
def _():
    # Full names for the single-letter sequence-set codes used in the TSV.
    SEQUENCE_SET_NAMES = {
        'E': 'ECTVs',
        'E_I': 'ECTVs +<br>Italian OPVs',
        'E_R': 'ECTVs +<br>OPV-RISE254',
        'E_I_R': 'ECTVs +<br>Italian OPVs +<br>OPV-RISE254',
        'Mavian_et_al': 'ECTVs<br>(Mavian et al.)',
    }

    def add_sequence_groups(fig, df, groups, key_col, height=685, width=1000, margin_t=20, margin_b=185):
        # Label each x category with its population model, then draw one
        # horizontal bar per input-sequence set below the axis (like the
        # substitution-type bars on the heatmaps), then the axis title.
        rows = [df[df[key_col] == g].iloc[0] for g in groups]
        tick_text = ['' if r['sequences'] == 'Mavian_et_al'
                     else r['populationModel'].replace('BayesianSkyline', 'Bayesian<br>Skyline')
                     for r in rows]
        fig.update_xaxes(tickvals=list(groups), ticktext=tick_text, tickangle=0, title=None)
        fig.update_layout(font=dict(family="Arial, Helvetica, 'Liberation Sans', sans-serif", size=17),
                          height=height, width=width, margin=dict(t=margin_t, b=margin_b))

        plot_px = height - margin_t - margin_b
        def y_of(px):  # pixels below the x axis -> paper fraction
            return -px / plot_px

        runs, start = [], 0
        for i in range(1, len(rows) + 1):
            if i == len(rows) or rows[i]['sequences'] != rows[start]['sequences']:
                runs.append((rows[start]['sequences'], start, i - 1))
                start = i
        gap = 0.08  # trimmed off each end so adjacent bars do not merge
        for seq, i0, i1 in runs:
            x0, x1 = i0 - 0.5 + gap, i1 + 0.5 - gap
            fig.add_shape(type='line', xref='x', yref='paper', x0=x0, x1=x1,
                          y0=y_of(62), y1=y_of(62), line=dict(color='black', width=1.5))
            fig.add_annotation(xref='x', yref='paper', x=(x0 + x1) / 2, y=y_of(67),
                               text=SEQUENCE_SET_NAMES[seq], showarrow=False,
                               yanchor='top', align='center', font=dict(size=16))
        fig.add_annotation(xref='paper', yref='paper', x=0.5, y=y_of(142),
                           text='Input sequences and population model',
                           showarrow=False, yanchor='top', font=dict(size=19))
    return (add_sequence_groups,)


@app.cell
def _(df_clean, get_colors, go, unique_groups, add_sequence_groups):
    def plot_clock_rates(df_clean, unique_groups, get_colors):
        # PLOT 1: Clock Rate Values (log scale)
        fig1 = go.Figure()

        # Keep track of which sigma values we've seen for legend purposes
        sigma_values_seen = set()

        for i, group in enumerate(unique_groups):
            group_data = df_clean[df_clean['group_label'] == group].iloc[0]
            sigma_val = group_data['clockRatePrior_sigma']

            # Add clockRatePrior box (left position)
            fig1.add_trace(go.Box(
                q1=[group_data['clockRatePrior_95HDPI_lower']],
                median=[group_data['clockRatePrior_mean']],
                q3=[group_data['clockRatePrior_95HDPI_upper']],
                x=[f"{group}"],
                name='Prior',
                marker_color=get_colors(sigma_val, 'prior'),
                showlegend=f'prior_{sigma_val}' not in sigma_values_seen,
                boxpoints=False,
                whiskerwidth=0,
                offsetgroup='prior'
            ))
            sigma_values_seen.add(f'prior_{sigma_val}')

            # Add clockRate box (right position)
            fig1.add_trace(go.Box(
                q1=[group_data['clockRatePosterior_95HDPI_lower']],
                median=[group_data['clockRatePosterior_mean']],
                q3=[group_data['clockRatePosterior_95HDPI_upper']],
                x=[f"{group}"],
                name='Posterior',
                marker_color=get_colors(sigma_val, 'rate'),
                showlegend=f'posterior_{sigma_val}' not in sigma_values_seen,
                boxpoints=False,
                whiskerwidth=0,
                offsetgroup='posterior'
            ))
            sigma_values_seen.add(f'posterior_{sigma_val}')

        fig1.update_layout(
            yaxis_title='Clock rate (substitutions/site/year, log scale)',
            yaxis_type='log',
            yaxis=dict(
                range=[-8.0085, -4.4],  # log10(1e-8) to log10(1e-5), with a small buffer
                tickvals=[1e-8, 1e-7, 1e-6, 1e-5],
                ticktext=["1e-8", "1e-7", "1e-6", "1e-5"],
                tickformat=".1e"
            ),
            showlegend=True,
            boxmode='group'
        )
        add_sequence_groups(fig1, df_clean, unique_groups, 'group_label')

        fig1.show()
        return fig1

    fig1 = plot_clock_rates(df_clean, unique_groups, get_colors)
    return (fig1,)


@app.cell
def _(fig1):
    # Save Plot 1 (clock rates) as an SVG file in the current working directory.
    # Requires the kaleido package: pip install kaleido
    fig1.write_image("clock_rates.svg")
    print("Saved clock_rates.svg")


@app.cell
def _(df_clean, go, unique_groups, add_sequence_groups):
    def plot_tree_heights(df_clean, unique_groups):
        # PLOT 2: Tree Height Values (linear scale)
        fig2 = go.Figure()

        sigma_values_seen = set()

        for i, group in enumerate(unique_groups):
            group_data = df_clean[df_clean['group_label'] == group].iloc[0]
            sigma_val = group_data['clockRatePrior_sigma']

            # Determine color based on sigma value
            color = 'darkgreen' if sigma_val == 1.5 else 'lightgreen'

            # Add treeHeight box
            fig2.add_trace(go.Box(
                q1=[group_data['treeHeight_95HDPI_lower']],
                median=[group_data['treeHeight_mean']],
                q3=[group_data['treeHeight_95HDPI_upper']],
                x=[group],
                name=f'treeHeight (σ={sigma_val})',
                marker_color=color,
                showlegend=sigma_val not in sigma_values_seen,
                boxpoints=False,
                whiskerwidth=0
            ))
            sigma_values_seen.add(sigma_val)

        fig2.update_layout(
            yaxis_title='Tree Height',
            showlegend=False
        )
        add_sequence_groups(fig2, df_clean, unique_groups, 'group_label')

        fig2.show()
        return fig2

    fig2 = plot_tree_heights(df_clean, unique_groups)
    return (fig2,)


@app.cell
def _(fig2):
    # Save Plot 2 (tree heights) as an SVG file in the current working directory.
    # Requires the kaleido package: pip install kaleido
    fig2.write_image("tree_heights.svg")
    print("Saved tree_heights.svg")


@app.cell
def _(df_asia_euro, go, pd, unique_groups_asia_euro, add_sequence_groups):
    def plot_asia_euro_tMRCA(df_asia_euro, unique_groups_asia_euro):
        # PLOT 3: ECTV Asian and European tMRCA Values (linear scale)
        fig3 = go.Figure()

        sigma_values_seen = set()

        for i, group in enumerate(unique_groups_asia_euro):
            group_data = df_asia_euro[df_asia_euro['group_label_asia_euro'] == group].iloc[0]
            sigma_val = group_data['clockRatePrior_sigma']

            # Determine color based on sigma value (handle NaN for Mavian_et_al)
            if pd.isna(sigma_val):
                color = 'goldenrod'  # same colour as the other boxes; the x-axis group bar labels it
                sigma_label = 'Mavian_et_al'
            else:
                color = 'goldenrod' if sigma_val == 1.5 else 'gold'
                sigma_label = sigma_val

            # Add AsiaEuroTMRCA box
            fig3.add_trace(go.Box(
                q1=[group_data['AsiaEuroTMRCA_95HDPI_lower']],
                median=[group_data['AsiaEuroTMRCA_mean']],
                q3=[group_data['AsiaEuroTMRCA_95HDPI_upper']],
                x=[group],
                name=f'AsiaEuroTMRCA (σ={sigma_label})',
                marker_color=color,
                showlegend=sigma_label not in sigma_values_seen,
                boxpoints=False,
                whiskerwidth=0
            ))
            sigma_values_seen.add(sigma_label)

        fig3.update_layout(
            yaxis_title='Asian and European ECTV tMRCA (years ago)',
            showlegend=False
        )
        add_sequence_groups(fig3, df_asia_euro, unique_groups_asia_euro, 'group_label_asia_euro')

        fig3.show()
        return fig3

    fig3 = plot_asia_euro_tMRCA(df_asia_euro, unique_groups_asia_euro)
    return (fig3,)


@app.cell
def _(fig3):
    # Save Plot 3 (Asia/Euro tMRCA) as an SVG file in the current working directory.
    # Requires the kaleido package: pip install kaleido
    fig3.write_image("asia_euro_tMRCA.svg")
    print("Saved asia_euro_tMRCA.svg")


if __name__ == "__main__":
    app.run()
```
