## Supplementary data files for "Orthopoxvirus in a Bronze Age human": central-102kb-ceir.html

### Sequence versus sequence identity table

The table cells below show the nucleotide identity percent for the
sequences (in bold for the best value in each row).
The identity percent numerator is the sum of the number of identical nucleotides plus the number of ambiguously-matching nucleotides.
The number of non-gap non-no-coverage nucleotides found in the first sequence (that of the table row) is used as the denominator. This makes it possible to see the percentages of either A or B that are matched by comparing the value in row A / column B with that in row B /column A. The values will in general *not* be symmetric.

Key to abbreviations:

- L: sequence **L**ength.
- G: number of **G**aps in sequence.
- N: number of fully-ambiguous **N** characters in sequence.
- A: number of **A**mbiguous characters in sequence (including Ns).
- IM: **I**dentical nucleotide **M**atches.
- AM: **A**mbiguous nucleotide **M**atches.
- MM: Nucleotide **M**is**m**atches.
- GG: **G**ap/**G**ap matches
  (both sequences have gaps).
- G?: **G**ap/Non-gap mismatches (one sequence has
  a gap).
- NM: The **N**u**M**erator used to
  calculate the identity percent.
- DN: The **D**e**N**ominator used to
  calculate the identity percent.

|  |  |  |  |  |  |  |  |  |  |  |  |  |  |  |  |  |  |  |  |  |
| --- | --- | --- | --- | --- | --- | --- | --- | --- | --- | --- | --- | --- | --- | --- | --- | --- | --- | --- | --- | --- |
|  | 1 | 2 | 3 | 4 | 5 | 6 | 7 | 8 | 9 | 10 | 11 | 12 | 13 | 14 | 15 | 16 | 17 | 18 | 19 | 20 |
| 1: OPV-Abatino  L:101,939  G:452  N:0  A:0 |  | 99.5537 IM:101,484  AM:0  MM:405  GG:406 G?:96  NM:101,484  DN:101,939 | 98.5177  IM:99,196  AM:1,232  MM:1,425  GG:385 G?:153  NM:100,428  DN:101,939 | 98.0145  IM:99,915  AM:0  MM:1,792  GG:347 G?:337  NM:99,915  DN:101,939 | 98.0165  IM:99,917  AM:0  MM:1,784  GG:386 G?:304  NM:99,917  DN:101,939 | 98.0371  IM:99,938  AM:0  MM:1,770  GG:368 G?:315  NM:99,938  DN:101,939 | 98.0400  IM:99,941  AM:0  MM:1,770  GG:370 G?:310  NM:99,941  DN:101,939 | 98.0400  IM:99,941  AM:0  MM:1,772  GG:350 G?:328  NM:99,941  DN:101,939 | 98.0253  IM:99,926  AM:0  MM:1,772  GG:368 G?:325  NM:99,926  DN:101,939 | 97.7585  IM:99,654  AM:0  MM:1,770  GG:372 G?:595  NM:99,654  DN:101,939 | 98.0174  IM:99,918  AM:0  MM:1,777  GG:368 G?:328  NM:99,918  DN:101,939 | 98.0282  IM:99,929  AM:0  MM:1,776  GG:370 G?:316  NM:99,929  DN:101,939 | 98.0223  IM:99,923  AM:0  MM:1,775  GG:365 G?:328  NM:99,923  DN:101,939 | 98.0155  IM:99,916  AM:0  MM:1,787  GG:386 G?:302  NM:99,916  DN:101,939 | 97.9998  IM:99,890  AM:10  MM:1,797  GG:386 G?:308  NM:99,900  DN:101,939 | 98.0204  IM:99,921  AM:0  MM:1,788  GG:332 G?:350  NM:99,921  DN:101,939 | 97.2130  IM:99,098  AM:0  MM:2,634  GG:285 G?:374  NM:99,098  DN:101,939 | 97.3415  IM:99,229  AM:0  MM:2,497  GG:257 G?:408  NM:99,229  DN:101,939 | 97.3612  IM:99,249  AM:0  MM:2,488  GG:241 G?:413  NM:99,249  DN:101,939 | 97.2081  IM:99,093  AM:0  MM:2,641  GG:257 G?:400  NM:99,093  DN:101,939 |
| 2: OPV-Tuscany  L:101,935  G:456  N:0  A:0 | 99.5576 IM:101,484  AM:0  MM:405  GG:406 G?:96  NM:101,484  DN:101,935 |  | 98.5020  IM:99,176  AM:1,232  MM:1,436  GG:380 G?:167  NM:100,408  DN:101,935 | 98.0331  IM:99,930  AM:0  MM:1,790  GG:364 G?:307  NM:99,930  DN:101,935 | 98.0203  IM:99,917  AM:0  MM:1,782  GG:388 G?:304  NM:99,917  DN:101,935 | 98.0488  IM:99,946  AM:0  MM:1,774  GG:384 G?:287  NM:99,946  DN:101,935 | 98.0517  IM:99,949  AM:0  MM:1,774  GG:386 G?:282  NM:99,949  DN:101,935 | 98.0517  IM:99,949  AM:0  MM:1,776  GG:366 G?:300  NM:99,949  DN:101,935 | 98.0370  IM:99,934  AM:0  MM:1,776  GG:384 G?:297  NM:99,934  DN:101,935 | 97.7731  IM:99,665  AM:0  MM:1,776  GG:393 G?:557  NM:99,665  DN:101,935 | 98.0291  IM:99,926  AM:0  MM:1,781  GG:384 G?:300  NM:99,926  DN:101,935 | 98.0399  IM:99,937  AM:0  MM:1,780  GG:386 G?:288  NM:99,937  DN:101,935 | 98.0340  IM:99,931  AM:0  MM:1,779  GG:381 G?:300  NM:99,931  DN:101,935 | 98.0193  IM:99,916  AM:0  MM:1,785  GG:388 G?:302  NM:99,916  DN:101,935 | 98.0076  IM:99,894  AM:10  MM:1,796  GG:393 G?:298  NM:99,904  DN:101,935 | 98.0380  IM:99,935  AM:0  MM:1,785  GG:347 G?:324  NM:99,935  DN:101,935 | 97.2041  IM:99,085  AM:0  MM:2,629  GG:271 G?:406  NM:99,085  DN:101,935 | 97.3228  IM:99,206  AM:0  MM:2,506  GG:247 G?:432  NM:99,206  DN:101,935 | 97.3385  IM:99,222  AM:0  MM:2,501  GG:231 G?:437  NM:99,222  DN:101,935 | 97.1894  IM:99,070  AM:0  MM:2,644  GG:241 G?:436  NM:99,070  DN:101,935 |
| 3: OPV-RISE254  L:101,920  G:471  N:928  A:1,234 | 98.5361 IM:99,196  AM:1,232  MM:1,425  GG:385 G?:153  NM:100,428  DN:101,920 | 98.5165  IM:99,176  AM:1,232  MM:1,436  GG:380 G?:167  NM:100,408  DN:101,920 |  | 99.0679  IM:99,739  AM:1,231  MM:755  GG:384 G?:282  NM:100,970  DN:101,920 | 99.0689  IM:99,740  AM:1,231  MM:748  GG:423 G?:249  NM:100,971  DN:101,920 | 99.0836  IM:99,756  AM:1,230  MM:736  GG:401 G?:268  NM:100,986  DN:101,920 | 99.0865  IM:99,758  AM:1,231  MM:736  GG:403 G?:263  NM:100,989  DN:101,920 | 99.0846  IM:99,756  AM:1,231  MM:740  GG:383 G?:281  NM:100,987  DN:101,920 | 99.0718  IM:99,744  AM:1,230  MM:738  GG:401 G?:278  NM:100,974  DN:101,920 | 98.8040  IM:99,471  AM:1,230  MM:738  GG:406 G?:546  NM:100,701  DN:101,920 | 99.0640  IM:99,736  AM:1,230  MM:743  GG:401 G?:281  NM:100,966  DN:101,920 | 99.0757  IM:99,747  AM:1,231  MM:742  GG:404 G?:267  NM:100,978  DN:101,920 | 99.0689  IM:99,741  AM:1,230  MM:741  GG:398 G?:281  NM:100,971  DN:101,920 | 99.0679  IM:99,739  AM:1,231  MM:751  GG:423 G?:247  NM:100,970  DN:101,920 | 99.0512  IM:99,713  AM:1,240  MM:762  GG:423 G?:253  NM:100,953  DN:101,920 | 99.0738  IM:99,745  AM:1,231  MM:751  GG:369 G?:295  NM:100,976  DN:101,920 | 97.3538  IM:97,995  AM:1,228  MM:2,492  GG:287 G?:389  NM:99,223  DN:101,920 | 97.4088  IM:98,052  AM:1,227  MM:2,421  GG:250 G?:441  NM:99,279  DN:101,920 | 97.4195  IM:98,063  AM:1,227  MM:2,421  GG:234 G?:446  NM:99,290  DN:101,920 | 97.2792  IM:97,921  AM:1,226  MM:2,562  GG:251 G?:431  NM:99,147  DN:101,920 |
| 4: ECTV-C-Tan-GD01  L:101,812  G:579  N:0  A:0 | 98.1368 IM:99,915  AM:0  MM:1,792  GG:347 G?:337  NM:99,915  DN:101,812 | 98.1515  IM:99,930  AM:0  MM:1,790  GG:364 G?:307  NM:99,930  DN:101,812 | 99.1730  IM:99,739  AM:1,231  MM:755  GG:384 G?:282  NM:100,970  DN:101,812 |  | 99.9411  IM:101,752  AM:0  MM:12  GG:576 G?:51  NM:101,752  DN:101,812 | 99.9037  IM:101,714  AM:0  MM:66  GG:567 G?:44  NM:101,714  DN:101,812 | 99.9067  IM:101,717  AM:0  MM:66  GG:569 G?:39  NM:101,717  DN:101,812 | 99.9047  IM:101,715  AM:0  MM:70  GG:549 G?:57  NM:101,715  DN:101,812 | 99.8920  IM:101,702  AM:0  MM:68  GG:567 G?:54  NM:101,702  DN:101,812 | 99.6150  IM:101,420  AM:0  MM:74  GG:569 G?:328  NM:101,420  DN:101,812 | 99.8812  IM:101,691  AM:0  MM:76  GG:567 G?:57  NM:101,691  DN:101,812 | 99.8949  IM:101,705  AM:0  MM:73  GG:570 G?:43  NM:101,705  DN:101,812 | 99.8851  IM:101,695  AM:0  MM:74  GG:563 G?:59  NM:101,695  DN:101,812 | 99.9401  IM:101,751  AM:0  MM:15  GG:576 G?:49  NM:101,751  DN:101,812 | 99.9234  IM:101,724  AM:10  MM:26  GG:576 G?:55  NM:101,734  DN:101,812 | 99.9833  IM:101,795  AM:0  MM:15  GG:560 G?:21  NM:101,795  DN:101,812 | 96.9954  IM:98,753  AM:0  MM:2,864  GG:297 G?:477  NM:98,753  DN:101,812 | 97.0897  IM:98,849  AM:0  MM:2,783  GG:290 G?:469  NM:98,849  DN:101,812 | 97.0888  IM:98,848  AM:0  MM:2,784  GG:263 G?:496  NM:98,848  DN:101,812 | 97.0455  IM:98,804  AM:0  MM:2,830  GG:284 G?:473  NM:98,804  DN:101,812 |
| 5: ECTV-ERPV  L:101,767  G:624  N:0  A:0 | 98.1821 IM:99,917  AM:0  MM:1,784  GG:386 G?:304  NM:99,917  DN:101,767 | 98.1821  IM:99,917  AM:0  MM:1,782  GG:388 G?:304  NM:99,917  DN:101,767 | 99.2178  IM:99,740  AM:1,231  MM:748  GG:423 G?:249  NM:100,971  DN:101,767 | 99.9853  IM:101,752  AM:0  MM:12  GG:576 G?:51  NM:101,752  DN:101,767 |  | 99.9312  IM:101,697  AM:0  MM:58  GG:587 G?:49  NM:101,697  DN:101,767 | 99.9342  IM:101,700  AM:0  MM:58  GG:589 G?:44  NM:101,700  DN:101,767 | 99.9302  IM:101,696  AM:0  MM:62  GG:567 G?:66  NM:101,696  DN:101,767 | 99.9194  IM:101,685  AM:0  MM:60  GG:587 G?:59  NM:101,685  DN:101,767 | 99.6404  IM:101,401  AM:0  MM:66  GG:587 G?:337  NM:101,401  DN:101,767 | 99.9086  IM:101,674  AM:0  MM:68  GG:587 G?:62  NM:101,674  DN:101,767 | 99.9204  IM:101,686  AM:0  MM:65  GG:588 G?:52  NM:101,686  DN:101,767 | 99.9125  IM:101,678  AM:0  MM:66  GG:583 G?:64  NM:101,678  DN:101,767 | 99.9951  IM:101,762  AM:0  MM:3  GG:620 G?:6  NM:101,762  DN:101,767 | 99.9784  IM:101,735  AM:10  MM:14  GG:620 G?:12  NM:101,745  DN:101,767 | 99.9872  IM:101,754  AM:0  MM:9  GG:558 G?:70  NM:101,754  DN:101,767 | 97.0354  IM:98,750  AM:0  MM:2,854  GG:329 G?:458  NM:98,750  DN:101,767 | 97.1336  IM:98,850  AM:0  MM:2,774  GG:327 G?:440  NM:98,850  DN:101,767 | 97.1327  IM:98,849  AM:0  MM:2,775  GG:300 G?:467  NM:98,849  DN:101,767 | 97.0894  IM:98,805  AM:0  MM:2,821  GG:321 G?:444  NM:98,805  DN:101,767 |
| 6: ECTV-Hampstead  L:101,792  G:599  N:0  A:0 | 98.1786 IM:99,938  AM:0  MM:1,770  GG:368 G?:315  NM:99,938  DN:101,792 | 98.1865  IM:99,946  AM:0  MM:1,774  GG:384 G?:287  NM:99,946  DN:101,792 | 99.2082  IM:99,756  AM:1,230  MM:736  GG:401 G?:268  NM:100,986  DN:101,792 | 99.9234  IM:101,714  AM:0  MM:66  GG:567 G?:44  NM:101,714  DN:101,792 | 99.9067  IM:101,697  AM:0  MM:58  GG:587 G?:49  NM:101,697  DN:101,792 |  | 99.9961  IM:101,788  AM:0  MM:0  GG:594 G?:9  NM:101,788  DN:101,792 | 99.9902  IM:101,782  AM:0  MM:8  GG:574 G?:27  NM:101,782  DN:101,792 | 99.9882  IM:101,780  AM:0  MM:2  GG:599 G?:10  NM:101,780  DN:101,792 | 99.7072  IM:101,494  AM:0  MM:7  GG:596 G?:294  NM:101,494  DN:101,792 | 99.9774  IM:101,769  AM:0  MM:10  GG:599 G?:13  NM:101,769  DN:101,792 | 99.9833  IM:101,775  AM:0  MM:7  GG:594 G?:15  NM:101,775  DN:101,792 | 99.9813  IM:101,773  AM:0  MM:8  GG:595 G?:15  NM:101,773  DN:101,792 | 99.9037  IM:101,694  AM:0  MM:61  GG:585 G?:51  NM:101,694  DN:101,792 | 99.8870  IM:101,672  AM:5  MM:72  GG:585 G?:57  NM:101,677  DN:101,792 | 99.9253  IM:101,716  AM:0  MM:63  GG:549 G?:63  NM:101,716  DN:101,792 | 97.0450  IM:98,784  AM:0  MM:2,836  GG:320 G?:451  NM:98,784  DN:101,792 | 97.1363  IM:98,877  AM:0  MM:2,758  GG:313 G?:443  NM:98,877  DN:101,792 | 97.1373  IM:98,878  AM:0  MM:2,757  GG:286 G?:470  NM:98,878  DN:101,792 | 97.0931  IM:98,833  AM:0  MM:2,803  GG:306 G?:449  NM:98,833  DN:101,792 |
| 7: ECTV-Ishibashi  L:101,793  G:598  N:0  A:0 | 98.1806 IM:99,941  AM:0  MM:1,770  GG:370 G?:310  NM:99,941  DN:101,793 | 98.1885  IM:99,949  AM:0  MM:1,774  GG:386 G?:282  NM:99,949  DN:101,793 | 99.2102  IM:99,758  AM:1,231  MM:736  GG:403 G?:263  NM:100,989  DN:101,793 | 99.9253  IM:101,717  AM:0  MM:66  GG:569 G?:39  NM:101,717  DN:101,793 | 99.9086  IM:101,700  AM:0  MM:58  GG:589 G?:44  NM:101,700  DN:101,793 | 99.9951  IM:101,788  AM:0  MM:0  GG:594 G?:9  NM:101,788  DN:101,793 |  | 99.9921  IM:101,785  AM:0  MM:8  GG:576 G?:22  NM:101,785  DN:101,793 | 99.9833  IM:101,776  AM:0  MM:2  GG:594 G?:19  NM:101,776  DN:101,793 | 99.7053  IM:101,493  AM:0  MM:7  GG:594 G?:297  NM:101,493  DN:101,793 | 99.9725  IM:101,765  AM:0  MM:10  GG:594 G?:22  NM:101,765  DN:101,793 | 99.9853  IM:101,778  AM:0  MM:7  GG:596 G?:10  NM:101,778  DN:101,793 | 99.9764  IM:101,769  AM:0  MM:8  GG:590 G?:24  NM:101,769  DN:101,793 | 99.9057  IM:101,697  AM:0  MM:61  GG:587 G?:46  NM:101,697  DN:101,793 | 99.8890  IM:101,670  AM:10  MM:72  GG:587 G?:52  NM:101,680  DN:101,793 | 99.9273  IM:101,719  AM:0  MM:63  GG:551 G?:58  NM:101,719  DN:101,793 | 97.0430  IM:98,783  AM:0  MM:2,836  GG:318 G?:454  NM:98,783  DN:101,793 | 97.1344  IM:98,876  AM:0  MM:2,758  GG:311 G?:446  NM:98,876  DN:101,793 | 97.1354  IM:98,877  AM:0  MM:2,757  GG:284 G?:473  NM:98,877  DN:101,793 | 97.0912  IM:98,832  AM:0  MM:2,803  GG:304 G?:452  NM:98,832  DN:101,793 |
| 8: ECTV-Mill Hill  L:101,815  G:576  N:0  A:0 | 98.1594 IM:99,941  AM:0  MM:1,772  GG:350 G?:328  NM:99,941  DN:101,815 | 98.1673  IM:99,949  AM:0  MM:1,776  GG:366 G?:300  NM:99,949  DN:101,815 | 99.1868  IM:99,756  AM:1,231  MM:740  GG:383 G?:281  NM:100,987  DN:101,815 | 99.9018  IM:101,715  AM:0  MM:70  GG:549 G?:57  NM:101,715  DN:101,815 | 99.8831  IM:101,696  AM:0  MM:62  GG:567 G?:66  NM:101,696  DN:101,815 | 99.9676  IM:101,782  AM:0  MM:8  GG:574 G?:27  NM:101,782  DN:101,815 | 99.9705  IM:101,785  AM:0  MM:8  GG:576 G?:22  NM:101,785  DN:101,815 |  | 99.9558  IM:101,770  AM:0  MM:10  GG:574 G?:37  NM:101,770  DN:101,815 | 99.6778  IM:101,487  AM:0  MM:15  GG:574 G?:315  NM:101,487  DN:101,815 | 99.9450  IM:101,759  AM:0  MM:18  GG:574 G?:40  NM:101,759  DN:101,815 | 99.9578  IM:101,772  AM:0  MM:15  GG:576 G?:28  NM:101,772  DN:101,815 | 99.9489  IM:101,763  AM:0  MM:16  GG:570 G?:42  NM:101,763  DN:101,815 | 99.8821  IM:101,695  AM:0  MM:65  GG:567 G?:64  NM:101,695  DN:101,815 | 99.8654  IM:101,668  AM:10  MM:76  GG:567 G?:70  NM:101,678  DN:101,815 | 99.9037  IM:101,717  AM:0  MM:67  GG:531 G?:76  NM:101,717  DN:101,815 | 97.0220  IM:98,783  AM:0  MM:2,838  GG:298 G?:472  NM:98,783  DN:101,815 | 97.1114  IM:98,874  AM:0  MM:2,762  GG:291 G?:464  NM:98,874  DN:101,815 | 97.1124  IM:98,875  AM:0  MM:2,761  GG:264 G?:491  NM:98,875  DN:101,815 | 97.0702  IM:98,832  AM:0  MM:2,805  GG:284 G?:470  NM:98,832  DN:101,815 |
| 9: ECTV-Moscow  L:101,782  G:609  N:0  A:0 | 98.1765 IM:99,926  AM:0  MM:1,772  GG:368 G?:325  NM:99,926  DN:101,782 | 98.1844  IM:99,934  AM:0  MM:1,776  GG:384 G?:297  NM:99,934  DN:101,782 | 99.2061  IM:99,744  AM:1,230  MM:738  GG:401 G?:278  NM:100,974  DN:101,782 | 99.9214  IM:101,702  AM:0  MM:68  GG:567 G?:54  NM:101,702  DN:101,782 | 99.9047  IM:101,685  AM:0  MM:60  GG:587 G?:59  NM:101,685  DN:101,782 | 99.9980  IM:101,780  AM:0  MM:2  GG:599 G?:10  NM:101,780  DN:101,782 | 99.9941  IM:101,776  AM:0  MM:2  GG:594 G?:19  NM:101,776  DN:101,782 | 99.9882  IM:101,770  AM:0  MM:10  GG:574 G?:37  NM:101,770  DN:101,782 |  | 99.7111  IM:101,488  AM:0  MM:9  GG:602 G?:292  NM:101,488  DN:101,782 | 99.9853  IM:101,767  AM:0  MM:12  GG:609 G?:3  NM:101,767  DN:101,782 | 99.9813  IM:101,763  AM:0  MM:9  GG:594 G?:25  NM:101,763  DN:101,782 | 99.9892  IM:101,771  AM:0  MM:10  GG:605 G?:5  NM:101,771  DN:101,782 | 99.9018  IM:101,682  AM:0  MM:63  GG:585 G?:61  NM:101,682  DN:101,782 | 99.8850  IM:101,665  AM:0  MM:74  GG:585 G?:67  NM:101,665  DN:101,782 | 99.9234  IM:101,704  AM:0  MM:65  GG:549 G?:73  NM:101,704  DN:101,782 | 97.0515  IM:98,781  AM:0  MM:2,838  GG:329 G?:443  NM:98,781  DN:101,782 | 97.1429  IM:98,874  AM:0  MM:2,760  GG:322 G?:435  NM:98,874  DN:101,782 | 97.1439  IM:98,875  AM:0  MM:2,759  GG:295 G?:462  NM:98,875  DN:101,782 | 97.0997  IM:98,830  AM:0  MM:2,805  GG:315 G?:441  NM:98,830  DN:101,782 |
| 10: ECTV-MouKre  L:101,504  G:887  N:0  A:0 | 98.1774 IM:99,654  AM:0  MM:1,770  GG:372 G?:595  NM:99,654  DN:101,504 | 98.1882  IM:99,665  AM:0  MM:1,776  GG:393 G?:557  NM:99,665  DN:101,504 | 99.2089  IM:99,471  AM:1,230  MM:738  GG:406 G?:546  NM:100,701  DN:101,504 | 99.9172  IM:101,420  AM:0  MM:74  GG:569 G?:328  NM:101,420  DN:101,504 | 99.8985  IM:101,401  AM:0  MM:66  GG:587 G?:337  NM:101,401  DN:101,504 | 99.9901  IM:101,494  AM:0  MM:7  GG:596 G?:294  NM:101,494  DN:101,504 | 99.9892  IM:101,493  AM:0  MM:7  GG:594 G?:297  NM:101,493  DN:101,504 | 99.9833  IM:101,487  AM:0  MM:15  GG:574 G?:315  NM:101,487  DN:101,504 | 99.9842  IM:101,488  AM:0  MM:9  GG:602 G?:292  NM:101,488  DN:101,504 |  | 99.9833  IM:101,487  AM:0  MM:7  GG:602 G?:295  NM:101,487  DN:101,504 | 99.9813  IM:101,485  AM:0  MM:10  GG:595 G?:301  NM:101,485  DN:101,504 | 99.9901  IM:101,494  AM:0  MM:3  GG:599 G?:295  NM:101,494  DN:101,504 | 99.8985  IM:101,401  AM:0  MM:69  GG:588 G?:333  NM:101,401  DN:101,504 | 99.8877  IM:101,388  AM:2  MM:80  GG:594 G?:327  NM:101,390  DN:101,504 | 99.9192  IM:101,422  AM:0  MM:71  GG:551 G?:347  NM:101,422  DN:101,504 | 97.0494  IM:98,509  AM:0  MM:2,834  GG:331 G?:717  NM:98,509  DN:101,504 | 97.1410  IM:98,602  AM:0  MM:2,755  GG:323 G?:711  NM:98,602  DN:101,504 | 97.1430  IM:98,604  AM:0  MM:2,753  GG:296 G?:738  NM:98,604  DN:101,504 | 97.0986  IM:98,559  AM:0  MM:2,800  GG:317 G?:715  NM:98,559  DN:101,504 |
| 11: ECTV-Mp1  L:101,779  G:612  N:0  A:0 | 98.1715 IM:99,918  AM:0  MM:1,777  GG:368 G?:328  NM:99,918  DN:101,779 | 98.1794  IM:99,926  AM:0  MM:1,781  GG:384 G?:300  NM:99,926  DN:101,779 | 99.2012  IM:99,736  AM:1,230  MM:743  GG:401 G?:281  NM:100,966  DN:101,779 | 99.9135  IM:101,691  AM:0  MM:76  GG:567 G?:57  NM:101,691  DN:101,779 | 99.8968  IM:101,674  AM:0  MM:68  GG:587 G?:62  NM:101,674  DN:101,779 | 99.9902  IM:101,769  AM:0  MM:10  GG:599 G?:13  NM:101,769  DN:101,779 | 99.9862  IM:101,765  AM:0  MM:10  GG:594 G?:22  NM:101,765  DN:101,779 | 99.9803  IM:101,759  AM:0  MM:18  GG:574 G?:40  NM:101,759  DN:101,779 | 99.9882  IM:101,767  AM:0  MM:12  GG:609 G?:3  NM:101,767  DN:101,779 | 99.7131  IM:101,487  AM:0  MM:7  GG:602 G?:295  NM:101,487  DN:101,779 |  | 99.9774  IM:101,756  AM:0  MM:13  GG:594 G?:28  NM:101,756  DN:101,779 | 99.9912  IM:101,770  AM:0  MM:8  GG:605 G?:8  NM:101,770  DN:101,779 | 99.8939  IM:101,671  AM:0  MM:71  GG:585 G?:64  NM:101,671  DN:101,779 | 99.8772  IM:101,654  AM:0  MM:82  GG:585 G?:70  NM:101,654  DN:101,779 | 99.9155  IM:101,693  AM:0  MM:73  GG:549 G?:76  NM:101,693  DN:101,779 | 97.0475  IM:98,774  AM:0  MM:2,842  GG:329 G?:446  NM:98,774  DN:101,779 | 97.1389  IM:98,867  AM:0  MM:2,764  GG:322 G?:438  NM:98,867  DN:101,779 | 97.1399  IM:98,868  AM:0  MM:2,763  GG:295 G?:465  NM:98,868  DN:101,779 | 97.0957  IM:98,823  AM:0  MM:2,809  GG:315 G?:444  NM:98,823  DN:101,779 |
| 12: ECTV-Mp4  L:101,787  G:604  N:0  A:0 | 98.1746 IM:99,929  AM:0  MM:1,776  GG:370 G?:316  NM:99,929  DN:101,787 | 98.1825  IM:99,937  AM:0  MM:1,780  GG:386 G?:288  NM:99,937  DN:101,787 | 99.2052  IM:99,747  AM:1,231  MM:742  GG:404 G?:267  NM:100,978  DN:101,787 | 99.9194  IM:101,705  AM:0  MM:73  GG:570 G?:43  NM:101,705  DN:101,787 | 99.9008  IM:101,686  AM:0  MM:65  GG:588 G?:52  NM:101,686  DN:101,787 | 99.9882  IM:101,775  AM:0  MM:7  GG:594 G?:15  NM:101,775  DN:101,787 | 99.9912  IM:101,778  AM:0  MM:7  GG:596 G?:10  NM:101,778  DN:101,787 | 99.9853  IM:101,772  AM:0  MM:15  GG:576 G?:28  NM:101,772  DN:101,787 | 99.9764  IM:101,763  AM:0  MM:9  GG:594 G?:25  NM:101,763  DN:101,787 | 99.7033  IM:101,485  AM:0  MM:10  GG:595 G?:301  NM:101,485  DN:101,787 | 99.9695  IM:101,756  AM:0  MM:13  GG:594 G?:28  NM:101,756  DN:101,787 |  | 99.9735  IM:101,760  AM:0  MM:11  GG:590 G?:30  NM:101,760  DN:101,787 | 99.8998  IM:101,685  AM:0  MM:68  GG:588 G?:50  NM:101,685  DN:101,787 | 99.8831  IM:101,658  AM:10  MM:79  GG:588 G?:56  NM:101,668  DN:101,787 | 99.9214  IM:101,707  AM:0  MM:70  GG:552 G?:62  NM:101,707  DN:101,787 | 97.0379  IM:98,772  AM:0  MM:2,842  GG:319 G?:458  NM:98,772  DN:101,787 | 97.1283  IM:98,864  AM:0  MM:2,764  GG:311 G?:452  NM:98,864  DN:101,787 | 97.1293  IM:98,865  AM:0  MM:2,763  GG:284 G?:479  NM:98,865  DN:101,787 | 97.0861  IM:98,821  AM:0  MM:2,809  GG:305 G?:456  NM:98,821  DN:101,787 |
| 13: ECTV-Mp5  L:101,785  G:606  N:0  A:0 | 98.1707 IM:99,923  AM:0  MM:1,775  GG:365 G?:328  NM:99,923  DN:101,785 | 98.1785  IM:99,931  AM:0  MM:1,779  GG:381 G?:300  NM:99,931  DN:101,785 | 99.2003  IM:99,741  AM:1,230  MM:741  GG:398 G?:281  NM:100,971  DN:101,785 | 99.9116  IM:101,695  AM:0  MM:74  GG:563 G?:59  NM:101,695  DN:101,785 | 99.8949  IM:101,678  AM:0  MM:66  GG:583 G?:64  NM:101,678  DN:101,785 | 99.9882  IM:101,773  AM:0  MM:8  GG:595 G?:15  NM:101,773  DN:101,785 | 99.9843  IM:101,769  AM:0  MM:8  GG:590 G?:24  NM:101,769  DN:101,785 | 99.9784  IM:101,763  AM:0  MM:16  GG:570 G?:42  NM:101,763  DN:101,785 | 99.9862  IM:101,771  AM:0  MM:10  GG:605 G?:5  NM:101,771  DN:101,785 | 99.7141  IM:101,494  AM:0  MM:3  GG:599 G?:295  NM:101,494  DN:101,785 | 99.9853  IM:101,770  AM:0  MM:8  GG:605 G?:8  NM:101,770  DN:101,785 | 99.9754  IM:101,760  AM:0  MM:11  GG:590 G?:30  NM:101,760  DN:101,785 |  | 99.8919  IM:101,675  AM:0  MM:69  GG:581 G?:66  NM:101,675  DN:101,785 | 99.8752  IM:101,658  AM:0  MM:80  GG:581 G?:72  NM:101,658  DN:101,785 | 99.9135  IM:101,697  AM:0  MM:71  GG:545 G?:78  NM:101,697  DN:101,785 | 97.0467  IM:98,779  AM:0  MM:2,840  GG:326 G?:446  NM:98,779  DN:101,785 | 97.1381  IM:98,872  AM:0  MM:2,762  GG:319 G?:438  NM:98,872  DN:101,785 | 97.1391  IM:98,873  AM:0  MM:2,761  GG:292 G?:465  NM:98,873  DN:101,785 | 97.0949  IM:98,828  AM:0  MM:2,807  GG:312 G?:444  NM:98,828  DN:101,785 |
| 14: ECTV-Naval  L:101,769  G:622  N:0  A:0 | 98.1792 IM:99,916  AM:0  MM:1,787  GG:386 G?:302  NM:99,916  DN:101,769 | 98.1792  IM:99,916  AM:0  MM:1,785  GG:388 G?:302  NM:99,916  DN:101,769 | 99.2149  IM:99,739  AM:1,231  MM:751  GG:423 G?:247  NM:100,970  DN:101,769 | 99.9823  IM:101,751  AM:0  MM:15  GG:576 G?:49  NM:101,751  DN:101,769 | 99.9931  IM:101,762  AM:0  MM:3  GG:620 G?:6  NM:101,762  DN:101,769 | 99.9263  IM:101,694  AM:0  MM:61  GG:585 G?:51  NM:101,694  DN:101,769 | 99.9293  IM:101,697  AM:0  MM:61  GG:587 G?:46  NM:101,697  DN:101,769 | 99.9273  IM:101,695  AM:0  MM:65  GG:567 G?:64  NM:101,695  DN:101,769 | 99.9145  IM:101,682  AM:0  MM:63  GG:585 G?:61  NM:101,682  DN:101,769 | 99.6384  IM:101,401  AM:0  MM:69  GG:588 G?:333  NM:101,401  DN:101,769 | 99.9037  IM:101,671  AM:0  MM:71  GG:585 G?:64  NM:101,671  DN:101,769 | 99.9175  IM:101,685  AM:0  MM:68  GG:588 G?:50  NM:101,685  DN:101,769 | 99.9076  IM:101,675  AM:0  MM:69  GG:581 G?:66  NM:101,675  DN:101,769 |  | 99.9774  IM:101,736  AM:10  MM:17  GG:622 G?:6  NM:101,746  DN:101,769 | 99.9843  IM:101,753  AM:0  MM:12  GG:558 G?:68  NM:101,753  DN:101,769 | 97.0325  IM:98,749  AM:0  MM:2,857  GG:329 G?:456  NM:98,749  DN:101,769 | 97.1308  IM:98,849  AM:0  MM:2,777  GG:327 G?:438  NM:98,849  DN:101,769 | 97.1298  IM:98,848  AM:0  MM:2,778  GG:300 G?:465  NM:98,848  DN:101,769 | 97.0865  IM:98,804  AM:0  MM:2,824  GG:321 G?:442  NM:98,804  DN:101,769 |
| 15: ECTV-Shanghai  L:101,763  G:628  N:10  A:10 | 98.1693 IM:99,890  AM:10  MM:1,797  GG:386 G?:308  NM:99,900  DN:101,763 | 98.1732  IM:99,894  AM:10  MM:1,796  GG:393 G?:298  NM:99,904  DN:101,763 | 99.2040  IM:99,713  AM:1,240  MM:762  GG:423 G?:253  NM:100,953  DN:101,763 | 99.9715  IM:101,724  AM:10  MM:26  GG:576 G?:55  NM:101,734  DN:101,763 | 99.9823  IM:101,735  AM:10  MM:14  GG:620 G?:12  NM:101,745  DN:101,763 | 99.9155  IM:101,672  AM:5  MM:72  GG:585 G?:57  NM:101,677  DN:101,763 | 99.9184  IM:101,670  AM:10  MM:72  GG:587 G?:52  NM:101,680  DN:101,763 | 99.9165  IM:101,668  AM:10  MM:76  GG:567 G?:70  NM:101,678  DN:101,763 | 99.9037  IM:101,665  AM:0  MM:74  GG:585 G?:67  NM:101,665  DN:101,763 | 99.6335  IM:101,388  AM:2  MM:80  GG:594 G?:327  NM:101,390  DN:101,763 | 99.8929  IM:101,654  AM:0  MM:82  GG:585 G?:70  NM:101,654  DN:101,763 | 99.9066  IM:101,658  AM:10  MM:79  GG:588 G?:56  NM:101,668  DN:101,763 | 99.8968  IM:101,658  AM:0  MM:80  GG:581 G?:72  NM:101,658  DN:101,763 | 99.9833  IM:101,736  AM:10  MM:17  GG:622 G?:6  NM:101,746  DN:101,763 |  | 99.9735  IM:101,726  AM:10  MM:23  GG:558 G?:74  NM:101,736  DN:101,763 | 97.0245  IM:98,733  AM:2  MM:2,865  GG:329 G?:462  NM:98,735  DN:101,763 | 97.1237  IM:98,834  AM:2  MM:2,784  GG:327 G?:444  NM:98,836  DN:101,763 | 97.1227  IM:98,833  AM:2  MM:2,785  GG:300 G?:471  NM:98,835  DN:101,763 | 97.0775  IM:98,787  AM:2  MM:2,833  GG:321 G?:448  NM:98,789  DN:101,763 |
| 16: ECTV-WH  L:101,829  G:562  N:0  A:0 | 98.1263 IM:99,921  AM:0  MM:1,788  GG:332 G?:350  NM:99,921  DN:101,829 | 98.1400  IM:99,935  AM:0  MM:1,785  GG:347 G?:324  NM:99,935  DN:101,829 | 99.1623  IM:99,745  AM:1,231  MM:751  GG:369 G?:295  NM:100,976  DN:101,829 | 99.9666  IM:101,795  AM:0  MM:15  GG:560 G?:21  NM:101,795  DN:101,829 | 99.9263  IM:101,754  AM:0  MM:9  GG:558 G?:70  NM:101,754  DN:101,829 | 99.8890  IM:101,716  AM:0  MM:63  GG:549 G?:63  NM:101,716  DN:101,829 | 99.8920  IM:101,719  AM:0  MM:63  GG:551 G?:58  NM:101,719  DN:101,829 | 99.8900  IM:101,717  AM:0  MM:67  GG:531 G?:76  NM:101,717  DN:101,829 | 99.8772  IM:101,704  AM:0  MM:65  GG:549 G?:73  NM:101,704  DN:101,829 | 99.6003  IM:101,422  AM:0  MM:71  GG:551 G?:347  NM:101,422  DN:101,829 | 99.8664  IM:101,693  AM:0  MM:73  GG:549 G?:76  NM:101,693  DN:101,829 | 99.8802  IM:101,707  AM:0  MM:70  GG:552 G?:62  NM:101,707  DN:101,829 | 99.8704  IM:101,697  AM:0  MM:71  GG:545 G?:78  NM:101,697  DN:101,829 | 99.9254  IM:101,753  AM:0  MM:12  GG:558 G?:68  NM:101,753  DN:101,829 | 99.9087  IM:101,726  AM:10  MM:23  GG:558 G?:74  NM:101,736  DN:101,829 |  | 96.9871  IM:98,761  AM:0  MM:2,861  GG:285 G?:484  NM:98,761  DN:101,829 | 97.0775  IM:98,853  AM:0  MM:2,780  GG:274 G?:484  NM:98,853  DN:101,829 | 97.0765  IM:98,852  AM:0  MM:2,781  GG:247 G?:511  NM:98,852  DN:101,829 | 97.0333  IM:98,808  AM:0  MM:2,830  GG:271 G?:482  NM:98,808  DN:101,829 |
| 17: CPXV-BR  L:101,899  G:492  N:0  A:0 | 97.2512 IM:99,098  AM:0  MM:2,634  GG:285 G?:374  NM:99,098  DN:101,899 | 97.2384  IM:99,085  AM:0  MM:2,629  GG:271 G?:406  NM:99,085  DN:101,899 | 97.3739  IM:97,995  AM:1,228  MM:2,492  GG:287 G?:389  NM:99,223  DN:101,899 | 96.9126  IM:98,753  AM:0  MM:2,864  GG:297 G?:477  NM:98,753  DN:101,899 | 96.9097  IM:98,750  AM:0  MM:2,854  GG:329 G?:458  NM:98,750  DN:101,899 | 96.9431  IM:98,784  AM:0  MM:2,836  GG:320 G?:451  NM:98,784  DN:101,899 | 96.9421  IM:98,783  AM:0  MM:2,836  GG:318 G?:454  NM:98,783  DN:101,899 | 96.9421  IM:98,783  AM:0  MM:2,838  GG:298 G?:472  NM:98,783  DN:101,899 | 96.9401  IM:98,781  AM:0  MM:2,838  GG:329 G?:443  NM:98,781  DN:101,899 | 96.6732  IM:98,509  AM:0  MM:2,834  GG:331 G?:717  NM:98,509  DN:101,899 | 96.9332  IM:98,774  AM:0  MM:2,842  GG:329 G?:446  NM:98,774  DN:101,899 | 96.9313  IM:98,772  AM:0  MM:2,842  GG:319 G?:458  NM:98,772  DN:101,899 | 96.9381  IM:98,779  AM:0  MM:2,840  GG:326 G?:446  NM:98,779  DN:101,899 | 96.9087  IM:98,749  AM:0  MM:2,857  GG:329 G?:456  NM:98,749  DN:101,899 | 96.8950  IM:98,733  AM:2  MM:2,865  GG:329 G?:462  NM:98,735  DN:101,899 | 96.9205  IM:98,761  AM:0  MM:2,861  GG:285 G?:484  NM:98,761  DN:101,899 |  | 97.6339  IM:99,488  AM:0  MM:2,222  GG:281 G?:400  NM:99,488  DN:101,899 | 97.6418  IM:99,496  AM:0  MM:2,217  GG:257 G?:421  NM:99,496  DN:101,899 | 97.4779  IM:99,329  AM:0  MM:2,389  GG:281 G?:392  NM:99,329  DN:101,899 |
| 18: CPXV-GerMKY  L:101,921  G:470  N:0  A:0 | 97.3587 IM:99,229  AM:0  MM:2,497  GG:257 G?:408  NM:99,229  DN:101,921 | 97.3362  IM:99,206  AM:0  MM:2,506  GG:247 G?:432  NM:99,206  DN:101,921 | 97.4078  IM:98,052  AM:1,227  MM:2,421  GG:250 G?:441  NM:99,279  DN:101,921 | 96.9859  IM:98,849  AM:0  MM:2,783  GG:290 G?:469  NM:98,849  DN:101,921 | 96.9869  IM:98,850  AM:0  MM:2,774  GG:327 G?:440  NM:98,850  DN:101,921 | 97.0134  IM:98,877  AM:0  MM:2,758  GG:313 G?:443  NM:98,877  DN:101,921 | 97.0124  IM:98,876  AM:0  MM:2,758  GG:311 G?:446  NM:98,876  DN:101,921 | 97.0104  IM:98,874  AM:0  MM:2,762  GG:291 G?:464  NM:98,874  DN:101,921 | 97.0104  IM:98,874  AM:0  MM:2,760  GG:322 G?:435  NM:98,874  DN:101,921 | 96.7436  IM:98,602  AM:0  MM:2,755  GG:323 G?:711  NM:98,602  DN:101,921 | 97.0036  IM:98,867  AM:0  MM:2,764  GG:322 G?:438  NM:98,867  DN:101,921 | 97.0006  IM:98,864  AM:0  MM:2,764  GG:311 G?:452  NM:98,864  DN:101,921 | 97.0085  IM:98,872  AM:0  MM:2,762  GG:319 G?:438  NM:98,872  DN:101,921 | 96.9859  IM:98,849  AM:0  MM:2,777  GG:327 G?:438  NM:98,849  DN:101,921 | 96.9731  IM:98,834  AM:2  MM:2,784  GG:327 G?:444  NM:98,836  DN:101,921 | 96.9898  IM:98,853  AM:0  MM:2,780  GG:274 G?:484  NM:98,853  DN:101,921 | 97.6129  IM:99,488  AM:0  MM:2,222  GG:281 G?:400  NM:99,488  DN:101,921 |  | 99.7125  IM:101,628  AM:0  MM:280  GG:430 G?:53  NM:101,628  DN:101,921 | 98.7480  IM:100,645  AM:0  MM:1,221  GG:407 G?:118  NM:100,645  DN:101,921 |
| 19: CPXV-GerMygEK  L:101,948  G:443  N:0  A:0 | 97.3526 IM:99,249  AM:0  MM:2,488  GG:241 G?:413  NM:99,249  DN:101,948 | 97.3261  IM:99,222  AM:0  MM:2,501  GG:231 G?:437  NM:99,222  DN:101,948 | 97.3928  IM:98,063  AM:1,227  MM:2,421  GG:234 G?:446  NM:99,290  DN:101,948 | 96.9592  IM:98,848  AM:0  MM:2,784  GG:263 G?:496  NM:98,848  DN:101,948 | 96.9602  IM:98,849  AM:0  MM:2,775  GG:300 G?:467  NM:98,849  DN:101,948 | 96.9887  IM:98,878  AM:0  MM:2,757  GG:286 G?:470  NM:98,878  DN:101,948 | 96.9877  IM:98,877  AM:0  MM:2,757  GG:284 G?:473  NM:98,877  DN:101,948 | 96.9857  IM:98,875  AM:0  MM:2,761  GG:264 G?:491  NM:98,875  DN:101,948 | 96.9857  IM:98,875  AM:0  MM:2,759  GG:295 G?:462  NM:98,875  DN:101,948 | 96.7199  IM:98,604  AM:0  MM:2,753  GG:296 G?:738  NM:98,604  DN:101,948 | 96.9789  IM:98,868  AM:0  MM:2,763  GG:295 G?:465  NM:98,868  DN:101,948 | 96.9759  IM:98,865  AM:0  MM:2,763  GG:284 G?:479  NM:98,865  DN:101,948 | 96.9838  IM:98,873  AM:0  MM:2,761  GG:292 G?:465  NM:98,873  DN:101,948 | 96.9592  IM:98,848  AM:0  MM:2,778  GG:300 G?:465  NM:98,848  DN:101,948 | 96.9465  IM:98,833  AM:2  MM:2,785  GG:300 G?:471  NM:98,835  DN:101,948 | 96.9632  IM:98,852  AM:0  MM:2,781  GG:247 G?:511  NM:98,852  DN:101,948 | 97.5949  IM:99,496  AM:0  MM:2,217  GG:257 G?:421  NM:99,496  DN:101,948 | 99.6861  IM:101,628  AM:0  MM:280  GG:430 G?:53  NM:101,628  DN:101,948 |  | 98.7297  IM:100,653  AM:0  MM:1,215  GG:382 G?:141  NM:100,653  DN:101,948 |
| 20: CPXV-No-H2  L:101,929  G:462  N:0  A:0 | 97.2177 IM:99,093  AM:0  MM:2,641  GG:257 G?:400  NM:99,093  DN:101,929 | 97.1951  IM:99,070  AM:0  MM:2,644  GG:241 G?:436  NM:99,070  DN:101,929 | 97.2706  IM:97,921  AM:1,226  MM:2,562  GG:251 G?:431  NM:99,147  DN:101,929 | 96.9341  IM:98,804  AM:0  MM:2,830  GG:284 G?:473  NM:98,804  DN:101,929 | 96.9351  IM:98,805  AM:0  MM:2,821  GG:321 G?:444  NM:98,805  DN:101,929 | 96.9626  IM:98,833  AM:0  MM:2,803  GG:306 G?:449  NM:98,833  DN:101,929 | 96.9616  IM:98,832  AM:0  MM:2,803  GG:304 G?:452  NM:98,832  DN:101,929 | 96.9616  IM:98,832  AM:0  MM:2,805  GG:284 G?:470  NM:98,832  DN:101,929 | 96.9596  IM:98,830  AM:0  MM:2,805  GG:315 G?:441  NM:98,830  DN:101,929 | 96.6938  IM:98,559  AM:0  MM:2,800  GG:317 G?:715  NM:98,559  DN:101,929 | 96.9528  IM:98,823  AM:0  MM:2,809  GG:315 G?:444  NM:98,823  DN:101,929 | 96.9508  IM:98,821  AM:0  MM:2,809  GG:305 G?:456  NM:98,821  DN:101,929 | 96.9577  IM:98,828  AM:0  MM:2,807  GG:312 G?:444  NM:98,828  DN:101,929 | 96.9341  IM:98,804  AM:0  MM:2,824  GG:321 G?:442  NM:98,804  DN:101,929 | 96.9194  IM:98,787  AM:2  MM:2,833  GG:321 G?:448  NM:98,789  DN:101,929 | 96.9381  IM:98,808  AM:0  MM:2,830  GG:271 G?:482  NM:98,808  DN:101,929 | 97.4492  IM:99,329  AM:0  MM:2,389  GG:281 G?:392  NM:99,329  DN:101,929 | 98.7403  IM:100,645  AM:0  MM:1,221  GG:407 G?:118  NM:100,645  DN:101,929 | 98.7481  IM:100,653  AM:0  MM:1,215  GG:382 G?:141  NM:100,653  DN:101,929 |  |
|  | 1 | 2 | 3 | 4 | 5 | 6 | 7 | 8 | 9 | 10 | 11 | 12 | 13 | 14 | 15 | 16 | 17 | 18 | 19 | 20 |

Generated at
14:30:13 (UTC) on 2026-12-14

Command line:
 `/Users/terry/charite/ectv/.venv/bin/fasta-identity-table.py --addZeroes --digits 4 --footer --highlightBest --identityDenominator row --numberedColumns --percent --showAmbiguous --showGaps --showLengths --showNs --showNumerator --showDenominator --color '0.990 #DDD' --color '0.992 #CCC' --color '0.994 #BBB' --color '0.996 #AAA' --htmlFile central-102kb-ceir.html --textFile central-102kb-ceir.tsv`
