## Supplementary data files for "Orthopoxvirus in a Bronze Age human": central-102kb-eir.html

### Sequence versus sequence identity table

The table cells below show the nucleotide identity percent for the
sequences (in bold for the best value in each row).
The identity percent numerator is the sum of the number of identical nucleotides plus the number of ambiguously-matching nucleotides.
The number of non-gap non-no-coverage nucleotides found in the first sequence (that of the table row) is used as the denominator. This makes it possible to see the percentages of either A or B that are matched by comparing the value in row A / column B with that in row B /column A. The values will in general *not* be symmetric.

Key to abbreviations:

- L: sequence **L**ength.
- G: number of **G**aps in sequence.
- N: number of fully-ambiguous **N** characters in sequence.
- A: number of **A**mbiguous characters in sequence (including Ns).
- IM: **I**dentical nucleotide **M**atches.
- AM: **A**mbiguous nucleotide **M**atches.
- MM: Nucleotide **M**is**m**atches.
- GG: **G**ap/**G**ap matches
  (both sequences have gaps).
- G?: **G**ap/Non-gap mismatches (one sequence has
  a gap).
- NM: The **N**u**M**erator used to
  calculate the identity percent.
- DN: The **D**e**N**ominator used to
  calculate the identity percent.

|  |  |  |  |  |  |  |  |  |  |  |  |  |  |  |  |  |
| --- | --- | --- | --- | --- | --- | --- | --- | --- | --- | --- | --- | --- | --- | --- | --- | --- |
|  | 1 | 2 | 3 | 4 | 5 | 6 | 7 | 8 | 9 | 10 | 11 | 12 | 13 | 14 | 15 | 16 |
| 1: OPV-Abatino  L:101,939  G:194  N:0  A:0 |  | 99.5537 IM:101,484  AM:0  MM:405  GG:148 G?:96  NM:101,484  DN:101,939 | 98.5177  IM:99,196  AM:1,232  MM:1,425  GG:127 G?:153  NM:100,428  DN:101,939 | 98.0145  IM:99,915  AM:0  MM:1,792  GG:89 G?:337  NM:99,915  DN:101,939 | 98.0165  IM:99,917  AM:0  MM:1,784  GG:128 G?:304  NM:99,917  DN:101,939 | 98.0371  IM:99,938  AM:0  MM:1,770  GG:110 G?:315  NM:99,938  DN:101,939 | 98.0400  IM:99,941  AM:0  MM:1,770  GG:112 G?:310  NM:99,941  DN:101,939 | 98.0400  IM:99,941  AM:0  MM:1,772  GG:92 G?:328  NM:99,941  DN:101,939 | 98.0253  IM:99,926  AM:0  MM:1,772  GG:110 G?:325  NM:99,926  DN:101,939 | 97.7585  IM:99,654  AM:0  MM:1,770  GG:114 G?:595  NM:99,654  DN:101,939 | 98.0174  IM:99,918  AM:0  MM:1,777  GG:110 G?:328  NM:99,918  DN:101,939 | 98.0282  IM:99,929  AM:0  MM:1,776  GG:112 G?:316  NM:99,929  DN:101,939 | 98.0223  IM:99,923  AM:0  MM:1,775  GG:107 G?:328  NM:99,923  DN:101,939 | 98.0155  IM:99,916  AM:0  MM:1,787  GG:128 G?:302  NM:99,916  DN:101,939 | 97.9998  IM:99,890  AM:10  MM:1,797  GG:128 G?:308  NM:99,900  DN:101,939 | 98.0204  IM:99,921  AM:0  MM:1,788  GG:74 G?:350  NM:99,921  DN:101,939 |
| 2: OPV-Tuscany  L:101,935  G:198  N:0  A:0 | 99.5576 IM:101,484  AM:0  MM:405  GG:148 G?:96  NM:101,484  DN:101,935 |  | 98.5020  IM:99,176  AM:1,232  MM:1,436  GG:122 G?:167  NM:100,408  DN:101,935 | 98.0331  IM:99,930  AM:0  MM:1,790  GG:106 G?:307  NM:99,930  DN:101,935 | 98.0203  IM:99,917  AM:0  MM:1,782  GG:130 G?:304  NM:99,917  DN:101,935 | 98.0488  IM:99,946  AM:0  MM:1,774  GG:126 G?:287  NM:99,946  DN:101,935 | 98.0517  IM:99,949  AM:0  MM:1,774  GG:128 G?:282  NM:99,949  DN:101,935 | 98.0517  IM:99,949  AM:0  MM:1,776  GG:108 G?:300  NM:99,949  DN:101,935 | 98.0370  IM:99,934  AM:0  MM:1,776  GG:126 G?:297  NM:99,934  DN:101,935 | 97.7731  IM:99,665  AM:0  MM:1,776  GG:135 G?:557  NM:99,665  DN:101,935 | 98.0291  IM:99,926  AM:0  MM:1,781  GG:126 G?:300  NM:99,926  DN:101,935 | 98.0399  IM:99,937  AM:0  MM:1,780  GG:128 G?:288  NM:99,937  DN:101,935 | 98.0340  IM:99,931  AM:0  MM:1,779  GG:123 G?:300  NM:99,931  DN:101,935 | 98.0193  IM:99,916  AM:0  MM:1,785  GG:130 G?:302  NM:99,916  DN:101,935 | 98.0076  IM:99,894  AM:10  MM:1,796  GG:135 G?:298  NM:99,904  DN:101,935 | 98.0380  IM:99,935  AM:0  MM:1,785  GG:89 G?:324  NM:99,935  DN:101,935 |
| 3: OPV-RISE254  L:101,920  G:213  N:928  A:1,234 | 98.5361 IM:99,196  AM:1,232  MM:1,425  GG:127 G?:153  NM:100,428  DN:101,920 | 98.5165  IM:99,176  AM:1,232  MM:1,436  GG:122 G?:167  NM:100,408  DN:101,920 |  | 99.0679  IM:99,739  AM:1,231  MM:755  GG:126 G?:282  NM:100,970  DN:101,920 | 99.0689  IM:99,740  AM:1,231  MM:748  GG:165 G?:249  NM:100,971  DN:101,920 | 99.0836  IM:99,756  AM:1,230  MM:736  GG:143 G?:268  NM:100,986  DN:101,920 | 99.0865  IM:99,758  AM:1,231  MM:736  GG:145 G?:263  NM:100,989  DN:101,920 | 99.0846  IM:99,756  AM:1,231  MM:740  GG:125 G?:281  NM:100,987  DN:101,920 | 99.0718  IM:99,744  AM:1,230  MM:738  GG:143 G?:278  NM:100,974  DN:101,920 | 98.8040  IM:99,471  AM:1,230  MM:738  GG:148 G?:546  NM:100,701  DN:101,920 | 99.0640  IM:99,736  AM:1,230  MM:743  GG:143 G?:281  NM:100,966  DN:101,920 | 99.0757  IM:99,747  AM:1,231  MM:742  GG:146 G?:267  NM:100,978  DN:101,920 | 99.0689  IM:99,741  AM:1,230  MM:741  GG:140 G?:281  NM:100,971  DN:101,920 | 99.0679  IM:99,739  AM:1,231  MM:751  GG:165 G?:247  NM:100,970  DN:101,920 | 99.0512  IM:99,713  AM:1,240  MM:762  GG:165 G?:253  NM:100,953  DN:101,920 | 99.0738  IM:99,745  AM:1,231  MM:751  GG:111 G?:295  NM:100,976  DN:101,920 |
| 4: ECTV-C-Tan-GD01  L:101,812  G:321  N:0  A:0 | 98.1368 IM:99,915  AM:0  MM:1,792  GG:89 G?:337  NM:99,915  DN:101,812 | 98.1515  IM:99,930  AM:0  MM:1,790  GG:106 G?:307  NM:99,930  DN:101,812 | 99.1730  IM:99,739  AM:1,231  MM:755  GG:126 G?:282  NM:100,970  DN:101,812 |  | 99.9411  IM:101,752  AM:0  MM:12  GG:318 G?:51  NM:101,752  DN:101,812 | 99.9037  IM:101,714  AM:0  MM:66  GG:309 G?:44  NM:101,714  DN:101,812 | 99.9067  IM:101,717  AM:0  MM:66  GG:311 G?:39  NM:101,717  DN:101,812 | 99.9047  IM:101,715  AM:0  MM:70  GG:291 G?:57  NM:101,715  DN:101,812 | 99.8920  IM:101,702  AM:0  MM:68  GG:309 G?:54  NM:101,702  DN:101,812 | 99.6150  IM:101,420  AM:0  MM:74  GG:311 G?:328  NM:101,420  DN:101,812 | 99.8812  IM:101,691  AM:0  MM:76  GG:309 G?:57  NM:101,691  DN:101,812 | 99.8949  IM:101,705  AM:0  MM:73  GG:312 G?:43  NM:101,705  DN:101,812 | 99.8851  IM:101,695  AM:0  MM:74  GG:305 G?:59  NM:101,695  DN:101,812 | 99.9401  IM:101,751  AM:0  MM:15  GG:318 G?:49  NM:101,751  DN:101,812 | 99.9234  IM:101,724  AM:10  MM:26  GG:318 G?:55  NM:101,734  DN:101,812 | 99.9833  IM:101,795  AM:0  MM:15  GG:302 G?:21  NM:101,795  DN:101,812 |
| 5: ECTV-ERPV  L:101,767  G:366  N:0  A:0 | 98.1821 IM:99,917  AM:0  MM:1,784  GG:128 G?:304  NM:99,917  DN:101,767 | 98.1821  IM:99,917  AM:0  MM:1,782  GG:130 G?:304  NM:99,917  DN:101,767 | 99.2178  IM:99,740  AM:1,231  MM:748  GG:165 G?:249  NM:100,971  DN:101,767 | 99.9853  IM:101,752  AM:0  MM:12  GG:318 G?:51  NM:101,752  DN:101,767 |  | 99.9312  IM:101,697  AM:0  MM:58  GG:329 G?:49  NM:101,697  DN:101,767 | 99.9342  IM:101,700  AM:0  MM:58  GG:331 G?:44  NM:101,700  DN:101,767 | 99.9302  IM:101,696  AM:0  MM:62  GG:309 G?:66  NM:101,696  DN:101,767 | 99.9194  IM:101,685  AM:0  MM:60  GG:329 G?:59  NM:101,685  DN:101,767 | 99.6404  IM:101,401  AM:0  MM:66  GG:329 G?:337  NM:101,401  DN:101,767 | 99.9086  IM:101,674  AM:0  MM:68  GG:329 G?:62  NM:101,674  DN:101,767 | 99.9204  IM:101,686  AM:0  MM:65  GG:330 G?:52  NM:101,686  DN:101,767 | 99.9125  IM:101,678  AM:0  MM:66  GG:325 G?:64  NM:101,678  DN:101,767 | 99.9951  IM:101,762  AM:0  MM:3  GG:362 G?:6  NM:101,762  DN:101,767 | 99.9784  IM:101,735  AM:10  MM:14  GG:362 G?:12  NM:101,745  DN:101,767 | 99.9872  IM:101,754  AM:0  MM:9  GG:300 G?:70  NM:101,754  DN:101,767 |
| 6: ECTV-Hampstead  L:101,792  G:341  N:0  A:0 | 98.1786 IM:99,938  AM:0  MM:1,770  GG:110 G?:315  NM:99,938  DN:101,792 | 98.1865  IM:99,946  AM:0  MM:1,774  GG:126 G?:287  NM:99,946  DN:101,792 | 99.2082  IM:99,756  AM:1,230  MM:736  GG:143 G?:268  NM:100,986  DN:101,792 | 99.9234  IM:101,714  AM:0  MM:66  GG:309 G?:44  NM:101,714  DN:101,792 | 99.9067  IM:101,697  AM:0  MM:58  GG:329 G?:49  NM:101,697  DN:101,792 |  | 99.9961  IM:101,788  AM:0  MM:0  GG:336 G?:9  NM:101,788  DN:101,792 | 99.9902  IM:101,782  AM:0  MM:8  GG:316 G?:27  NM:101,782  DN:101,792 | 99.9882  IM:101,780  AM:0  MM:2  GG:341 G?:10  NM:101,780  DN:101,792 | 99.7072  IM:101,494  AM:0  MM:7  GG:338 G?:294  NM:101,494  DN:101,792 | 99.9774  IM:101,769  AM:0  MM:10  GG:341 G?:13  NM:101,769  DN:101,792 | 99.9833  IM:101,775  AM:0  MM:7  GG:336 G?:15  NM:101,775  DN:101,792 | 99.9813  IM:101,773  AM:0  MM:8  GG:337 G?:15  NM:101,773  DN:101,792 | 99.9037  IM:101,694  AM:0  MM:61  GG:327 G?:51  NM:101,694  DN:101,792 | 99.8870  IM:101,672  AM:5  MM:72  GG:327 G?:57  NM:101,677  DN:101,792 | 99.9253  IM:101,716  AM:0  MM:63  GG:291 G?:63  NM:101,716  DN:101,792 |
| 7: ECTV-Ishibashi  L:101,793  G:340  N:0  A:0 | 98.1806 IM:99,941  AM:0  MM:1,770  GG:112 G?:310  NM:99,941  DN:101,793 | 98.1885  IM:99,949  AM:0  MM:1,774  GG:128 G?:282  NM:99,949  DN:101,793 | 99.2102  IM:99,758  AM:1,231  MM:736  GG:145 G?:263  NM:100,989  DN:101,793 | 99.9253  IM:101,717  AM:0  MM:66  GG:311 G?:39  NM:101,717  DN:101,793 | 99.9086  IM:101,700  AM:0  MM:58  GG:331 G?:44  NM:101,700  DN:101,793 | 99.9951  IM:101,788  AM:0  MM:0  GG:336 G?:9  NM:101,788  DN:101,793 |  | 99.9921  IM:101,785  AM:0  MM:8  GG:318 G?:22  NM:101,785  DN:101,793 | 99.9833  IM:101,776  AM:0  MM:2  GG:336 G?:19  NM:101,776  DN:101,793 | 99.7053  IM:101,493  AM:0  MM:7  GG:336 G?:297  NM:101,493  DN:101,793 | 99.9725  IM:101,765  AM:0  MM:10  GG:336 G?:22  NM:101,765  DN:101,793 | 99.9853  IM:101,778  AM:0  MM:7  GG:338 G?:10  NM:101,778  DN:101,793 | 99.9764  IM:101,769  AM:0  MM:8  GG:332 G?:24  NM:101,769  DN:101,793 | 99.9057  IM:101,697  AM:0  MM:61  GG:329 G?:46  NM:101,697  DN:101,793 | 99.8890  IM:101,670  AM:10  MM:72  GG:329 G?:52  NM:101,680  DN:101,793 | 99.9273  IM:101,719  AM:0  MM:63  GG:293 G?:58  NM:101,719  DN:101,793 |
| 8: ECTV-Mill Hill  L:101,815  G:318  N:0  A:0 | 98.1594 IM:99,941  AM:0  MM:1,772  GG:92 G?:328  NM:99,941  DN:101,815 | 98.1673  IM:99,949  AM:0  MM:1,776  GG:108 G?:300  NM:99,949  DN:101,815 | 99.1868  IM:99,756  AM:1,231  MM:740  GG:125 G?:281  NM:100,987  DN:101,815 | 99.9018  IM:101,715  AM:0  MM:70  GG:291 G?:57  NM:101,715  DN:101,815 | 99.8831  IM:101,696  AM:0  MM:62  GG:309 G?:66  NM:101,696  DN:101,815 | 99.9676  IM:101,782  AM:0  MM:8  GG:316 G?:27  NM:101,782  DN:101,815 | 99.9705  IM:101,785  AM:0  MM:8  GG:318 G?:22  NM:101,785  DN:101,815 |  | 99.9558  IM:101,770  AM:0  MM:10  GG:316 G?:37  NM:101,770  DN:101,815 | 99.6778  IM:101,487  AM:0  MM:15  GG:316 G?:315  NM:101,487  DN:101,815 | 99.9450  IM:101,759  AM:0  MM:18  GG:316 G?:40  NM:101,759  DN:101,815 | 99.9578  IM:101,772  AM:0  MM:15  GG:318 G?:28  NM:101,772  DN:101,815 | 99.9489  IM:101,763  AM:0  MM:16  GG:312 G?:42  NM:101,763  DN:101,815 | 99.8821  IM:101,695  AM:0  MM:65  GG:309 G?:64  NM:101,695  DN:101,815 | 99.8654  IM:101,668  AM:10  MM:76  GG:309 G?:70  NM:101,678  DN:101,815 | 99.9037  IM:101,717  AM:0  MM:67  GG:273 G?:76  NM:101,717  DN:101,815 |
| 9: ECTV-Moscow  L:101,782  G:351  N:0  A:0 | 98.1765 IM:99,926  AM:0  MM:1,772  GG:110 G?:325  NM:99,926  DN:101,782 | 98.1844  IM:99,934  AM:0  MM:1,776  GG:126 G?:297  NM:99,934  DN:101,782 | 99.2061  IM:99,744  AM:1,230  MM:738  GG:143 G?:278  NM:100,974  DN:101,782 | 99.9214  IM:101,702  AM:0  MM:68  GG:309 G?:54  NM:101,702  DN:101,782 | 99.9047  IM:101,685  AM:0  MM:60  GG:329 G?:59  NM:101,685  DN:101,782 | 99.9980  IM:101,780  AM:0  MM:2  GG:341 G?:10  NM:101,780  DN:101,782 | 99.9941  IM:101,776  AM:0  MM:2  GG:336 G?:19  NM:101,776  DN:101,782 | 99.9882  IM:101,770  AM:0  MM:10  GG:316 G?:37  NM:101,770  DN:101,782 |  | 99.7111  IM:101,488  AM:0  MM:9  GG:344 G?:292  NM:101,488  DN:101,782 | 99.9853  IM:101,767  AM:0  MM:12  GG:351 G?:3  NM:101,767  DN:101,782 | 99.9813  IM:101,763  AM:0  MM:9  GG:336 G?:25  NM:101,763  DN:101,782 | 99.9892  IM:101,771  AM:0  MM:10  GG:347 G?:5  NM:101,771  DN:101,782 | 99.9018  IM:101,682  AM:0  MM:63  GG:327 G?:61  NM:101,682  DN:101,782 | 99.8850  IM:101,665  AM:0  MM:74  GG:327 G?:67  NM:101,665  DN:101,782 | 99.9234  IM:101,704  AM:0  MM:65  GG:291 G?:73  NM:101,704  DN:101,782 |
| 10: ECTV-MouKre  L:101,504  G:629  N:0  A:0 | 98.1774 IM:99,654  AM:0  MM:1,770  GG:114 G?:595  NM:99,654  DN:101,504 | 98.1882  IM:99,665  AM:0  MM:1,776  GG:135 G?:557  NM:99,665  DN:101,504 | 99.2089  IM:99,471  AM:1,230  MM:738  GG:148 G?:546  NM:100,701  DN:101,504 | 99.9172  IM:101,420  AM:0  MM:74  GG:311 G?:328  NM:101,420  DN:101,504 | 99.8985  IM:101,401  AM:0  MM:66  GG:329 G?:337  NM:101,401  DN:101,504 | 99.9901  IM:101,494  AM:0  MM:7  GG:338 G?:294  NM:101,494  DN:101,504 | 99.9892  IM:101,493  AM:0  MM:7  GG:336 G?:297  NM:101,493  DN:101,504 | 99.9833  IM:101,487  AM:0  MM:15  GG:316 G?:315  NM:101,487  DN:101,504 | 99.9842  IM:101,488  AM:0  MM:9  GG:344 G?:292  NM:101,488  DN:101,504 |  | 99.9833  IM:101,487  AM:0  MM:7  GG:344 G?:295  NM:101,487  DN:101,504 | 99.9813  IM:101,485  AM:0  MM:10  GG:337 G?:301  NM:101,485  DN:101,504 | 99.9901  IM:101,494  AM:0  MM:3  GG:341 G?:295  NM:101,494  DN:101,504 | 99.8985  IM:101,401  AM:0  MM:69  GG:330 G?:333  NM:101,401  DN:101,504 | 99.8877  IM:101,388  AM:2  MM:80  GG:336 G?:327  NM:101,390  DN:101,504 | 99.9192  IM:101,422  AM:0  MM:71  GG:293 G?:347  NM:101,422  DN:101,504 |
| 11: ECTV-Mp1  L:101,779  G:354  N:0  A:0 | 98.1715 IM:99,918  AM:0  MM:1,777  GG:110 G?:328  NM:99,918  DN:101,779 | 98.1794  IM:99,926  AM:0  MM:1,781  GG:126 G?:300  NM:99,926  DN:101,779 | 99.2012  IM:99,736  AM:1,230  MM:743  GG:143 G?:281  NM:100,966  DN:101,779 | 99.9135  IM:101,691  AM:0  MM:76  GG:309 G?:57  NM:101,691  DN:101,779 | 99.8968  IM:101,674  AM:0  MM:68  GG:329 G?:62  NM:101,674  DN:101,779 | 99.9902  IM:101,769  AM:0  MM:10  GG:341 G?:13  NM:101,769  DN:101,779 | 99.9862  IM:101,765  AM:0  MM:10  GG:336 G?:22  NM:101,765  DN:101,779 | 99.9803  IM:101,759  AM:0  MM:18  GG:316 G?:40  NM:101,759  DN:101,779 | 99.9882  IM:101,767  AM:0  MM:12  GG:351 G?:3  NM:101,767  DN:101,779 | 99.7131  IM:101,487  AM:0  MM:7  GG:344 G?:295  NM:101,487  DN:101,779 |  | 99.9774  IM:101,756  AM:0  MM:13  GG:336 G?:28  NM:101,756  DN:101,779 | 99.9912  IM:101,770  AM:0  MM:8  GG:347 G?:8  NM:101,770  DN:101,779 | 99.8939  IM:101,671  AM:0  MM:71  GG:327 G?:64  NM:101,671  DN:101,779 | 99.8772  IM:101,654  AM:0  MM:82  GG:327 G?:70  NM:101,654  DN:101,779 | 99.9155  IM:101,693  AM:0  MM:73  GG:291 G?:76  NM:101,693  DN:101,779 |
| 12: ECTV-Mp4  L:101,787  G:346  N:0  A:0 | 98.1746 IM:99,929  AM:0  MM:1,776  GG:112 G?:316  NM:99,929  DN:101,787 | 98.1825  IM:99,937  AM:0  MM:1,780  GG:128 G?:288  NM:99,937  DN:101,787 | 99.2052  IM:99,747  AM:1,231  MM:742  GG:146 G?:267  NM:100,978  DN:101,787 | 99.9194  IM:101,705  AM:0  MM:73  GG:312 G?:43  NM:101,705  DN:101,787 | 99.9008  IM:101,686  AM:0  MM:65  GG:330 G?:52  NM:101,686  DN:101,787 | 99.9882  IM:101,775  AM:0  MM:7  GG:336 G?:15  NM:101,775  DN:101,787 | 99.9912  IM:101,778  AM:0  MM:7  GG:338 G?:10  NM:101,778  DN:101,787 | 99.9853  IM:101,772  AM:0  MM:15  GG:318 G?:28  NM:101,772  DN:101,787 | 99.9764  IM:101,763  AM:0  MM:9  GG:336 G?:25  NM:101,763  DN:101,787 | 99.7033  IM:101,485  AM:0  MM:10  GG:337 G?:301  NM:101,485  DN:101,787 | 99.9695  IM:101,756  AM:0  MM:13  GG:336 G?:28  NM:101,756  DN:101,787 |  | 99.9735  IM:101,760  AM:0  MM:11  GG:332 G?:30  NM:101,760  DN:101,787 | 99.8998  IM:101,685  AM:0  MM:68  GG:330 G?:50  NM:101,685  DN:101,787 | 99.8831  IM:101,658  AM:10  MM:79  GG:330 G?:56  NM:101,668  DN:101,787 | 99.9214  IM:101,707  AM:0  MM:70  GG:294 G?:62  NM:101,707  DN:101,787 |
| 13: ECTV-Mp5  L:101,785  G:348  N:0  A:0 | 98.1707 IM:99,923  AM:0  MM:1,775  GG:107 G?:328  NM:99,923  DN:101,785 | 98.1785  IM:99,931  AM:0  MM:1,779  GG:123 G?:300  NM:99,931  DN:101,785 | 99.2003  IM:99,741  AM:1,230  MM:741  GG:140 G?:281  NM:100,971  DN:101,785 | 99.9116  IM:101,695  AM:0  MM:74  GG:305 G?:59  NM:101,695  DN:101,785 | 99.8949  IM:101,678  AM:0  MM:66  GG:325 G?:64  NM:101,678  DN:101,785 | 99.9882  IM:101,773  AM:0  MM:8  GG:337 G?:15  NM:101,773  DN:101,785 | 99.9843  IM:101,769  AM:0  MM:8  GG:332 G?:24  NM:101,769  DN:101,785 | 99.9784  IM:101,763  AM:0  MM:16  GG:312 G?:42  NM:101,763  DN:101,785 | 99.9862  IM:101,771  AM:0  MM:10  GG:347 G?:5  NM:101,771  DN:101,785 | 99.7141  IM:101,494  AM:0  MM:3  GG:341 G?:295  NM:101,494  DN:101,785 | 99.9853  IM:101,770  AM:0  MM:8  GG:347 G?:8  NM:101,770  DN:101,785 | 99.9754  IM:101,760  AM:0  MM:11  GG:332 G?:30  NM:101,760  DN:101,785 |  | 99.8919  IM:101,675  AM:0  MM:69  GG:323 G?:66  NM:101,675  DN:101,785 | 99.8752  IM:101,658  AM:0  MM:80  GG:323 G?:72  NM:101,658  DN:101,785 | 99.9135  IM:101,697  AM:0  MM:71  GG:287 G?:78  NM:101,697  DN:101,785 |
| 14: ECTV-Naval  L:101,769  G:364  N:0  A:0 | 98.1792 IM:99,916  AM:0  MM:1,787  GG:128 G?:302  NM:99,916  DN:101,769 | 98.1792  IM:99,916  AM:0  MM:1,785  GG:130 G?:302  NM:99,916  DN:101,769 | 99.2149  IM:99,739  AM:1,231  MM:751  GG:165 G?:247  NM:100,970  DN:101,769 | 99.9823  IM:101,751  AM:0  MM:15  GG:318 G?:49  NM:101,751  DN:101,769 | 99.9931  IM:101,762  AM:0  MM:3  GG:362 G?:6  NM:101,762  DN:101,769 | 99.9263  IM:101,694  AM:0  MM:61  GG:327 G?:51  NM:101,694  DN:101,769 | 99.9293  IM:101,697  AM:0  MM:61  GG:329 G?:46  NM:101,697  DN:101,769 | 99.9273  IM:101,695  AM:0  MM:65  GG:309 G?:64  NM:101,695  DN:101,769 | 99.9145  IM:101,682  AM:0  MM:63  GG:327 G?:61  NM:101,682  DN:101,769 | 99.6384  IM:101,401  AM:0  MM:69  GG:330 G?:333  NM:101,401  DN:101,769 | 99.9037  IM:101,671  AM:0  MM:71  GG:327 G?:64  NM:101,671  DN:101,769 | 99.9175  IM:101,685  AM:0  MM:68  GG:330 G?:50  NM:101,685  DN:101,769 | 99.9076  IM:101,675  AM:0  MM:69  GG:323 G?:66  NM:101,675  DN:101,769 |  | 99.9774  IM:101,736  AM:10  MM:17  GG:364 G?:6  NM:101,746  DN:101,769 | 99.9843  IM:101,753  AM:0  MM:12  GG:300 G?:68  NM:101,753  DN:101,769 |
| 15: ECTV-Shanghai  L:101,763  G:370  N:10  A:10 | 98.1693 IM:99,890  AM:10  MM:1,797  GG:128 G?:308  NM:99,900  DN:101,763 | 98.1732  IM:99,894  AM:10  MM:1,796  GG:135 G?:298  NM:99,904  DN:101,763 | 99.2040  IM:99,713  AM:1,240  MM:762  GG:165 G?:253  NM:100,953  DN:101,763 | 99.9715  IM:101,724  AM:10  MM:26  GG:318 G?:55  NM:101,734  DN:101,763 | 99.9823  IM:101,735  AM:10  MM:14  GG:362 G?:12  NM:101,745  DN:101,763 | 99.9155  IM:101,672  AM:5  MM:72  GG:327 G?:57  NM:101,677  DN:101,763 | 99.9184  IM:101,670  AM:10  MM:72  GG:329 G?:52  NM:101,680  DN:101,763 | 99.9165  IM:101,668  AM:10  MM:76  GG:309 G?:70  NM:101,678  DN:101,763 | 99.9037  IM:101,665  AM:0  MM:74  GG:327 G?:67  NM:101,665  DN:101,763 | 99.6335  IM:101,388  AM:2  MM:80  GG:336 G?:327  NM:101,390  DN:101,763 | 99.8929  IM:101,654  AM:0  MM:82  GG:327 G?:70  NM:101,654  DN:101,763 | 99.9066  IM:101,658  AM:10  MM:79  GG:330 G?:56  NM:101,668  DN:101,763 | 99.8968  IM:101,658  AM:0  MM:80  GG:323 G?:72  NM:101,658  DN:101,763 | 99.9833  IM:101,736  AM:10  MM:17  GG:364 G?:6  NM:101,746  DN:101,763 |  | 99.9735  IM:101,726  AM:10  MM:23  GG:300 G?:74  NM:101,736  DN:101,763 |
| 16: ECTV-WH  L:101,829  G:304  N:0  A:0 | 98.1263 IM:99,921  AM:0  MM:1,788  GG:74 G?:350  NM:99,921  DN:101,829 | 98.1400  IM:99,935  AM:0  MM:1,785  GG:89 G?:324  NM:99,935  DN:101,829 | 99.1623  IM:99,745  AM:1,231  MM:751  GG:111 G?:295  NM:100,976  DN:101,829 | 99.9666  IM:101,795  AM:0  MM:15  GG:302 G?:21  NM:101,795  DN:101,829 | 99.9263  IM:101,754  AM:0  MM:9  GG:300 G?:70  NM:101,754  DN:101,829 | 99.8890  IM:101,716  AM:0  MM:63  GG:291 G?:63  NM:101,716  DN:101,829 | 99.8920  IM:101,719  AM:0  MM:63  GG:293 G?:58  NM:101,719  DN:101,829 | 99.8900  IM:101,717  AM:0  MM:67  GG:273 G?:76  NM:101,717  DN:101,829 | 99.8772  IM:101,704  AM:0  MM:65  GG:291 G?:73  NM:101,704  DN:101,829 | 99.6003  IM:101,422  AM:0  MM:71  GG:293 G?:347  NM:101,422  DN:101,829 | 99.8664  IM:101,693  AM:0  MM:73  GG:291 G?:76  NM:101,693  DN:101,829 | 99.8802  IM:101,707  AM:0  MM:70  GG:294 G?:62  NM:101,707  DN:101,829 | 99.8704  IM:101,697  AM:0  MM:71  GG:287 G?:78  NM:101,697  DN:101,829 | 99.9254  IM:101,753  AM:0  MM:12  GG:300 G?:68  NM:101,753  DN:101,829 | 99.9087  IM:101,726  AM:10  MM:23  GG:300 G?:74  NM:101,736  DN:101,829 |  |
|  | 1 | 2 | 3 | 4 | 5 | 6 | 7 | 8 | 9 | 10 | 11 | 12 | 13 | 14 | 15 | 16 |

Generated at
14:30:08 (UTC) on 2026-12-14

Command line:
 `/Users/terry/charite/ectv/.venv/bin/fasta-identity-table.py --addZeroes --digits 4 --footer --highlightBest --identityDenominator row --numberedColumns --percent --showAmbiguous --showGaps --showLengths --showNs --showNumerator --showDenominator --color '0.990 #DDD' --color '0.992 #CCC' --color '0.994 #BBB' --color '0.996 #AAA' --htmlFile central-102kb-eir.html --textFile central-102kb-eir.tsv`
