## Supplementary data files for "Orthopoxvirus in a Bronze Age human": whole-genome-ceir.html

### Sequence versus sequence identity table

The table cells below show the nucleotide identity percent for the
sequences (in bold for the best value in each row).
The identity percent numerator is the sum of the number of identical nucleotides plus the number of ambiguously-matching nucleotides.
The number of non-gap non-no-coverage nucleotides found in the first sequence (that of the table row) is used as the denominator. This makes it possible to see the percentages of either A or B that are matched by comparing the value in row A / column B with that in row B /column A. The values will in general *not* be symmetric.

Key to abbreviations:

- L: sequence **L**ength.
- G: number of **G**aps in sequence.
- N: number of fully-ambiguous **N** characters in sequence.
- A: number of **A**mbiguous characters in sequence (including Ns).
- IM: **I**dentical nucleotide **M**atches.
- AM: **A**mbiguous nucleotide **M**atches.
- MM: Nucleotide **M**is**m**atches.
- GG: **G**ap/**G**ap matches
  (both sequences have gaps).
- G?: **G**ap/Non-gap mismatches (one sequence has
  a gap).
- NM: The **N**u**M**erator used to
  calculate the identity percent.
- DN: The **D**e**N**ominator used to
  calculate the identity percent.

|  |  |  |  |  |  |  |  |  |  |  |  |  |  |  |  |  |  |  |  |  |
| --- | --- | --- | --- | --- | --- | --- | --- | --- | --- | --- | --- | --- | --- | --- | --- | --- | --- | --- | --- | --- |
|  | 1 | 2 | 3 | 4 | 5 | 6 | 7 | 8 | 9 | 10 | 11 | 12 | 13 | 14 | 15 | 16 | 17 | 18 | 19 | 20 |
| 1: OPV-Abatino  L:213,743  G:21,170  N:0  A:0 |  | 99.2940 IM:212,187  AM:47  MM:1,134  GG:13,681 G?:7,864  NM:212,234  DN:213,743 | 97.9934  IM:201,183  AM:8,271  MM:3,750  GG:10,135 G?:11,574  NM:209,454  DN:213,743 | 89.2712  IM:190,811  AM:0  MM:6,303  GG:10,003 G?:27,796  NM:190,811  DN:213,743 | 89.2815  IM:190,833  AM:0  MM:6,284  GG:11,760 G?:26,036  NM:190,833  DN:213,743 | 89.7452  IM:191,824  AM:0  MM:6,711  GG:12,948 G?:23,430  NM:191,824  DN:213,743 | 89.7456  IM:191,825  AM:0  MM:6,732  GG:12,244 G?:24,112  NM:191,825  DN:213,743 | 89.7484  IM:191,831  AM:0  MM:6,717  GG:12,605 G?:23,760  NM:191,831  DN:213,743 | 89.7784  IM:191,895  AM:0  MM:6,740  GG:10,034 G?:26,244  NM:191,895  DN:213,743 | 89.6048  IM:191,524  AM:0  MM:6,747  GG:11,398 G?:25,244  NM:191,524  DN:213,743 | 89.7246  IM:191,780  AM:0  MM:6,736  GG:12,841 G?:23,556  NM:191,780  DN:213,743 | 89.7489  IM:191,832  AM:0  MM:6,775  GG:12,076 G?:24,230  NM:191,832  DN:213,743 | 89.7410  IM:191,815  AM:0  MM:6,755  GG:12,390 G?:23,953  NM:191,815  DN:213,743 | 89.2871  IM:190,845  AM:0  MM:6,292  GG:10,879 G?:26,897  NM:190,845  DN:213,743 | 89.2647  IM:190,775  AM:22  MM:6,305  GG:11,765 G?:26,046  NM:190,797  DN:213,743 | 87.8756  IM:187,828  AM:0  MM:5,756  GG:12,395 G?:28,934  NM:187,828  DN:213,743 | 95.0586  IM:203,181  AM:0  MM:8,255  GG:8,107 G?:15,370  NM:203,181  DN:213,743 | 94.8157  IM:202,662  AM:0  MM:8,622  GG:11,496 G?:12,133  NM:202,662  DN:213,743 | 94.7928  IM:202,613  AM:0  MM:8,598  GG:11,559 G?:12,143  NM:202,613  DN:213,743 | 93.7261  IM:200,333  AM:0  MM:10,058  GG:11,285 G?:13,237  NM:200,333  DN:213,743 |
| 2: OPV-Tuscany  L:220,857  G:14,056  N:52  A:52 | 96.0957 IM:212,187  AM:47  MM:1,134  GG:13,681 G?:7,864  NM:212,234  DN:220,857 |  | 97.8941  IM:207,850  AM:8,356  MM:3,853  GG:9,876 G?:4,978  NM:216,206  DN:220,857 | 88.6026  IM:195,638  AM:47  MM:7,161  GG:8,621 G?:23,446  NM:195,685  DN:220,857 | 88.4785  IM:195,364  AM:47  MM:7,158  GG:10,098 G?:22,246  NM:195,411  DN:220,857 | 88.6750  IM:195,798  AM:47  MM:7,670  GG:10,814 G?:20,584  NM:195,845  DN:220,857 | 88.6759  IM:195,800  AM:47  MM:7,701  GG:10,121 G?:21,244  NM:195,847  DN:220,857 | 88.6850  IM:195,820  AM:47  MM:7,678  GG:10,488 G?:20,880  NM:195,867  DN:220,857 | 88.9046  IM:196,305  AM:47  MM:7,740  GG:8,377 G?:22,444  NM:196,352  DN:220,857 | 88.7126  IM:195,881  AM:47  MM:7,730  GG:9,671 G?:21,584  NM:195,928  DN:220,857 | 88.6556  IM:195,755  AM:47  MM:7,695  GG:10,708 G?:20,708  NM:195,802  DN:220,857 | 88.6999  IM:195,853  AM:47  MM:7,738  GG:9,993 G?:21,282  NM:195,900  DN:220,857 | 88.6800  IM:195,809  AM:47  MM:7,724  GG:10,286 G?:21,047  NM:195,856  DN:220,857 | 88.4101  IM:195,213  AM:47  MM:7,271  GG:9,159 G?:23,223  NM:195,260  DN:220,857 | 88.4622  IM:195,306  AM:69  MM:7,183  GG:10,107 G?:22,248  NM:195,375  DN:220,857 | 86.9948  IM:192,087  AM:47  MM:6,626  GG:10,457 G?:25,696  NM:192,134  DN:220,857 | 94.8976  IM:209,541  AM:47  MM:8,727  GG:7,872 G?:8,726  NM:209,588  DN:220,857 | 94.3525  IM:208,337  AM:47  MM:9,149  GG:10,631 G?:6,749  NM:208,384  DN:220,857 | 94.3457  IM:208,322  AM:47  MM:9,128  GG:10,731 G?:6,685  NM:208,369  DN:220,857 | 93.5501  IM:206,565  AM:47  MM:10,614  GG:11,006 G?:6,681  NM:206,612  DN:220,857 |
| 3: OPV-RISE254  L:224,239  G:10,674  N:8,459  A:9,062 | 93.4066 IM:201,183  AM:8,271  MM:3,750  GG:10,135 G?:11,574  NM:209,454  DN:224,239 | 96.4177  IM:207,850  AM:8,356  MM:3,853  GG:9,876 G?:4,978  NM:216,206  DN:224,239 |  | 89.4314  IM:194,853  AM:5,687  MM:4,910  GG:7,843 G?:21,620  NM:200,540  DN:224,239 | 88.8454  IM:193,563  AM:5,663  MM:4,931  GG:8,304 G?:22,452  NM:199,226  DN:224,239 | 88.4378  IM:192,702  AM:5,610  MM:5,189  GG:7,418 G?:23,994  NM:198,312  DN:224,239 | 88.4940  IM:192,820  AM:5,618  MM:5,221  GG:6,850 G?:24,404  NM:198,438  DN:224,239 | 88.4521  IM:192,731  AM:5,613  MM:5,209  GG:7,114 G?:24,246  NM:198,344  DN:224,239 | 89.1321  IM:194,184  AM:5,685  MM:5,449  GG:6,221 G?:23,374  NM:199,869  DN:224,239 | 88.7767  IM:193,413  AM:5,659  MM:5,387  GG:7,090 G?:23,364  NM:199,072  DN:224,239 | 88.4266  IM:192,675  AM:5,612  MM:5,220  GG:7,336 G?:24,070  NM:198,287  DN:224,239 | 88.5484  IM:192,921  AM:5,639  MM:5,259  GG:6,792 G?:24,302  NM:198,560  DN:224,239 | 88.4833  IM:192,795  AM:5,619  MM:5,240  GG:6,978 G?:24,281  NM:198,414  DN:224,239 | 88.7638  IM:193,403  AM:5,640  MM:4,988  GG:7,277 G?:23,605  NM:199,043  DN:224,239 | 88.8284  IM:193,510  AM:5,678  MM:4,959  GG:8,314 G?:22,452  NM:199,188  DN:224,239 | 87.2614  IM:190,038  AM:5,636  MM:4,289  GG:8,278 G?:26,672  NM:195,674  DN:224,239 | 95.3465  IM:205,069  AM:8,735  MM:8,090  GG:8,069 G?:4,950  NM:213,804  DN:224,239 | 93.2086  IM:200,744  AM:8,266  MM:8,722  GG:7,448 G?:9,733  NM:209,010  DN:224,239 | 93.2460  IM:200,828  AM:8,266  MM:8,724  GG:7,670 G?:9,425  NM:209,094  DN:224,239 | 92.6057  IM:199,432  AM:8,226  MM:10,035  GG:8,091 G?:9,129  NM:207,658  DN:224,239 |
| 4: ECTV-C-Tan-GD01  L:208,281  G:26,632  N:0  A:0 | 91.6123 IM:190,811  AM:0  MM:6,303  GG:10,003 G?:27,796  NM:190,811  DN:208,281 | 93.9524  IM:195,638  AM:47  MM:7,161  GG:8,621 G?:23,446  NM:195,685  DN:208,281 | 96.2834  IM:194,853  AM:5,687  MM:4,910  GG:7,843 G?:21,620  NM:200,540  DN:208,281 |  | 98.9020  IM:205,994  AM:0  MM:181  GG:26,280 G?:2,458  NM:205,994  DN:208,281 | 97.4962  IM:203,066  AM:0  MM:443  GG:23,384 G?:8,020  NM:203,066  DN:208,281 | 97.7305  IM:203,554  AM:0  MM:450  GG:23,153 G?:7,756  NM:203,554  DN:208,281 | 97.6176  IM:203,319  AM:0  MM:463  GG:23,301 G?:7,830  NM:203,319  DN:208,281 | 98.6960  IM:205,565  AM:0  MM:627  GG:23,053 G?:5,668  NM:205,565  DN:208,281 | 97.9158  IM:203,940  AM:0  MM:624  GG:23,153 G?:7,196  NM:203,940  DN:208,281 | 97.5610  IM:203,201  AM:0  MM:459  GG:23,447 G?:7,806  NM:203,201  DN:208,281 | 97.8054  IM:203,710  AM:0  MM:485  GG:23,126 G?:7,592  NM:203,710  DN:208,281 | 97.6508  IM:203,388  AM:0  MM:475  GG:23,145 G?:7,905  NM:203,388  DN:208,281 | 98.9375  IM:206,068  AM:0  MM:253  GG:25,525 G?:3,067  NM:206,068  DN:208,281 | 98.8775  IM:205,918  AM:25  MM:218  GG:26,286 G?:2,466  NM:205,943  DN:208,281 | 96.9191  IM:201,864  AM:0  MM:84  GG:26,221 G?:6,744  NM:201,864  DN:208,281 | 93.2529  IM:194,228  AM:0  MM:10,435  GG:6,796 G?:23,454  NM:194,228  DN:208,281 | 91.4241  IM:190,419  AM:0  MM:10,615  GG:6,708 G?:27,171  NM:190,419  DN:208,281 | 91.4846  IM:190,545  AM:0  MM:10,628  GG:6,983 G?:26,757  NM:190,545  DN:208,281 | 92.0843  IM:191,794  AM:0  MM:10,297  GG:8,447 G?:24,375  NM:191,794  DN:208,281 |
| 5: ECTV-ERPV  L:206,527  G:28,386  N:0  A:0 | 92.4010 IM:190,833  AM:0  MM:6,284  GG:11,760 G?:26,036  NM:190,833  DN:206,527 | 94.6177  IM:195,364  AM:47  MM:7,158  GG:10,098 G?:22,246  NM:195,411  DN:206,527 | 96.4649  IM:193,563  AM:5,663  MM:4,931  GG:8,304 G?:22,452  NM:199,226  DN:206,527 | 99.7419  IM:205,994  AM:0  MM:181  GG:26,280 G?:2,458  NM:205,994  DN:206,527 |  | 98.2516  IM:202,916  AM:0  MM:430  GG:24,975 G?:6,592  NM:202,916  DN:206,527 | 98.3721  IM:203,165  AM:0  MM:437  GG:24,505 G?:6,806  NM:203,165  DN:206,527 | 98.2700  IM:202,954  AM:0  MM:451  GG:24,678 G?:6,830  NM:202,954  DN:206,527 | 99.4596  IM:205,411  AM:0  MM:493  GG:24,519 G?:4,490  NM:205,411  DN:206,527 | 98.7847  IM:204,017  AM:0  MM:505  GG:24,865 G?:5,526  NM:204,017  DN:206,527 | 98.2496  IM:202,912  AM:0  MM:446  GG:24,899 G?:6,656  NM:202,912  DN:206,527 | 98.4486  IM:203,323  AM:0  MM:472  GG:24,480 G?:6,638  NM:203,323  DN:206,527 | 98.3407  IM:203,100  AM:0  MM:461  GG:24,597 G?:6,755  NM:203,100  DN:206,527 | 99.6775  IM:205,861  AM:0  MM:167  GG:26,986 G?:1,899  NM:205,861  DN:206,527 | 99.9651  IM:206,430  AM:25  MM:38  GG:28,372 G?:48  NM:206,455  DN:206,527 | 97.8279  IM:202,041  AM:0  MM:43  GG:28,111 G?:4,718  NM:202,041  DN:206,527 | 93.3776  IM:192,850  AM:0  MM:10,337  GG:7,074 G?:24,652  NM:192,850  DN:206,527 | 92.2218  IM:190,463  AM:0  MM:10,609  GG:8,500 G?:25,341  NM:190,463  DN:206,527 | 92.2674  IM:190,557  AM:0  MM:10,626  GG:8,747 G?:24,983  NM:190,557  DN:206,527 | 92.6513  IM:191,350  AM:0  MM:10,291  GG:9,751 G?:23,521  NM:191,350  DN:206,527 |
| 6: ECTV-Hampstead  L:206,757  G:28,156  N:0  A:0 | 92.7775 IM:191,824  AM:0  MM:6,711  GG:12,948 G?:23,430  NM:191,824  DN:206,757 | 94.7223  IM:195,798  AM:47  MM:7,670  GG:10,814 G?:20,584  NM:195,845  DN:206,757 | 95.9155  IM:192,702  AM:5,610  MM:5,189  GG:7,418 G?:23,994  NM:198,312  DN:206,757 | 98.2148  IM:203,066  AM:0  MM:443  GG:23,384 G?:8,020  NM:203,066  DN:206,757 | 98.1423  IM:202,916  AM:0  MM:430  GG:24,975 G?:6,592  NM:202,916  DN:206,757 |  | 99.9686  IM:206,692  AM:0  MM:3  GG:27,368 G?:850  NM:206,692  DN:206,757 | 99.9555  IM:206,665  AM:0  MM:31  GG:27,739 G?:478  NM:206,665  DN:206,757 | 99.9898  IM:206,736  AM:0  MM:6  GG:25,127 G?:3,044  NM:206,736  DN:206,757 | 99.6726  IM:206,080  AM:0  MM:23  GG:26,216 G?:2,594  NM:206,080  DN:206,757 | 99.9144  IM:206,580  AM:0  MM:16  GG:27,907 G?:410  NM:206,580  DN:206,757 | 99.9570  IM:206,668  AM:0  MM:26  GG:27,149 G?:1,070  NM:206,668  DN:206,757 | 99.9623  IM:206,679  AM:0  MM:30  GG:27,515 G?:689  NM:206,679  DN:206,757 | 98.1752  IM:202,984  AM:0  MM:442  GG:24,154 G?:7,333  NM:202,984  DN:206,757 | 98.1171  IM:202,846  AM:18  MM:464  GG:24,977 G?:6,608  NM:202,864  DN:206,757 | 96.4074  IM:199,329  AM:0  MM:438  GG:25,564 G?:9,582  NM:199,329  DN:206,757 | 92.7969  IM:191,864  AM:0  MM:10,549  GG:6,070 G?:26,430  NM:191,864  DN:206,757 | 92.5275  IM:191,307  AM:0  MM:11,113  GG:9,618 G?:22,875  NM:191,307  DN:206,757 | 92.4970  IM:191,244  AM:0  MM:11,116  GG:9,694 G?:22,859  NM:191,244  DN:206,757 | 92.7142  IM:191,693  AM:0  MM:10,688  GG:10,261 G?:22,271  NM:191,693  DN:206,757 |
| 7: ECTV-Ishibashi  L:207,483  G:27,430  N:0  A:0 | 92.4534 IM:191,825  AM:0  MM:6,732  GG:12,244 G?:24,112  NM:191,825  DN:207,483 | 94.3918  IM:195,800  AM:47  MM:7,701  GG:10,121 G?:21,244  NM:195,847  DN:207,483 | 95.6406  IM:192,820  AM:5,618  MM:5,221  GG:6,850 G?:24,404  NM:198,438  DN:207,483 | 98.1064  IM:203,554  AM:0  MM:450  GG:23,153 G?:7,756  NM:203,554  DN:207,483 | 97.9189  IM:203,165  AM:0  MM:437  GG:24,505 G?:6,806  NM:203,165  DN:207,483 | 99.6188  IM:206,692  AM:0  MM:3  GG:27,368 G?:850  NM:206,692  DN:207,483 |  | 99.7026  IM:206,866  AM:0  MM:34  GG:27,217 G?:796  NM:206,866  DN:207,483 | 99.8843  IM:207,243  AM:0  MM:9  GG:24,911 G?:2,750  NM:207,243  DN:207,483 | 99.4424  IM:206,326  AM:0  MM:26  GG:25,739 G?:2,822  NM:206,326  DN:207,483 | 99.6303  IM:206,716  AM:0  MM:19  GG:27,320 G?:858  NM:206,716  DN:207,483 | 99.9504  IM:207,380  AM:0  MM:31  GG:27,140 G?:362  NM:207,380  DN:207,483 | 99.7605  IM:206,986  AM:0  MM:33  GG:27,099 G?:795  NM:206,986  DN:207,483 | 98.0239  IM:203,383  AM:0  MM:449  GG:23,834 G?:7,247  NM:203,383  DN:207,483 | 97.8938  IM:203,090  AM:23  MM:471  GG:24,507 G?:6,822  NM:203,113  DN:207,483 | 96.1905  IM:199,579  AM:0  MM:443  GG:25,093 G?:9,798  NM:199,579  DN:207,483 | 92.5526  IM:192,031  AM:0  MM:10,569  GG:5,531 G?:26,782  NM:192,031  DN:207,483 | 92.2268  IM:191,355  AM:0  MM:11,123  GG:8,950 G?:23,485  NM:191,355  DN:207,483 | 92.2302  IM:191,362  AM:0  MM:11,130  GG:9,100 G?:23,321  NM:191,362  DN:207,483 | 92.4302  IM:191,777  AM:0  MM:10,716  GG:9,647 G?:22,773  NM:191,777  DN:207,483 |
| 8: ECTV-Mill Hill  L:207,113  G:27,800  N:0  A:0 | 92.6214 IM:191,831  AM:0  MM:6,717  GG:12,605 G?:23,760  NM:191,831  DN:207,113 | 94.5701  IM:195,820  AM:47  MM:7,678  GG:10,488 G?:20,880  NM:195,867  DN:207,113 | 95.7661  IM:192,731  AM:5,613  MM:5,209  GG:7,114 G?:24,246  NM:198,344  DN:207,113 | 98.1681  IM:203,319  AM:0  MM:463  GG:23,301 G?:7,830  NM:203,319  DN:207,113 | 97.9919  IM:202,954  AM:0  MM:451  GG:24,678 G?:6,830  NM:202,954  DN:207,113 | 99.7837  IM:206,665  AM:0  MM:31  GG:27,739 G?:478  NM:206,665  DN:207,113 | 99.8807  IM:206,866  AM:0  MM:34  GG:27,217 G?:796  NM:206,866  DN:207,113 |  | 99.8943  IM:206,894  AM:0  MM:37  GG:24,960 G?:3,022  NM:206,894  DN:207,113 | 99.5297  IM:206,139  AM:0  MM:58  GG:25,954 G?:2,762  NM:206,139  DN:207,113 | 99.8194  IM:206,739  AM:0  MM:48  GG:27,742 G?:384  NM:206,739  DN:207,113 | 99.8972  IM:206,900  AM:0  MM:59  GG:27,058 G?:896  NM:206,900  DN:207,113 | 99.8798  IM:206,864  AM:0  MM:64  GG:27,378 G?:607  NM:206,864  DN:207,113 | 98.0861  IM:203,149  AM:0  MM:463  GG:23,984 G?:7,317  NM:203,149  DN:207,113 | 97.9663  IM:202,877  AM:24  MM:485  GG:24,679 G?:6,848  NM:202,901  DN:207,113 | 96.2571  IM:199,361  AM:0  MM:457  GG:25,259 G?:9,836  NM:199,361  DN:207,113 | 92.6533  IM:191,897  AM:0  MM:10,567  GG:5,765 G?:26,684  NM:191,897  DN:207,113 | 92.3815  IM:191,334  AM:0  MM:11,125  GG:9,301 G?:23,153  NM:191,334  DN:207,113 | 92.3544  IM:191,278  AM:0  MM:11,126  GG:9,382 G?:23,127  NM:191,278  DN:207,113 | 92.5688  IM:191,722  AM:0  MM:10,695  GG:9,941 G?:22,555  NM:191,722  DN:207,113 |
| 9: ECTV-Moscow  L:209,771  G:25,142  N:0  A:0 | 91.4783 IM:191,895  AM:0  MM:6,740  GG:10,034 G?:26,244  NM:191,895  DN:209,771 | 93.6030  IM:196,305  AM:47  MM:7,740  GG:8,377 G?:22,444  NM:196,352  DN:209,771 | 95.2796  IM:194,184  AM:5,685  MM:5,449  GG:6,221 G?:23,374  NM:199,869  DN:209,771 | 97.9950  IM:205,565  AM:0  MM:627  GG:23,053 G?:5,668  NM:205,565  DN:209,771 | 97.9215  IM:205,411  AM:0  MM:493  GG:24,519 G?:4,490  NM:205,411  DN:209,771 | 98.5532  IM:206,736  AM:0  MM:6  GG:25,127 G?:3,044  NM:206,736  DN:209,771 | 98.7949  IM:207,243  AM:0  MM:9  GG:24,911 G?:2,750  NM:207,243  DN:209,771 | 98.6285  IM:206,894  AM:0  MM:37  GG:24,960 G?:3,022  NM:206,894  DN:209,771 |  | 98.9741  IM:207,619  AM:0  MM:37  GG:24,755 G?:2,502  NM:207,619  DN:209,771 | 98.5651  IM:206,761  AM:0  MM:22  GG:25,080 G?:3,050  NM:206,761  DN:209,771 | 98.8597  IM:207,379  AM:0  MM:40  GG:24,860 G?:2,634  NM:207,379  DN:209,771 | 98.6948  IM:207,033  AM:0  MM:35  GG:24,860 G?:2,985  NM:207,033  DN:209,771 | 97.8801  IM:205,324  AM:0  MM:604  GG:23,642 G?:5,343  NM:205,324  DN:209,771 | 97.8982  IM:205,348  AM:14  MM:527  GG:24,524 G?:4,500  NM:205,362  DN:209,771 | 96.0071  IM:201,395  AM:0  MM:474  GG:24,652 G?:8,392  NM:201,395  DN:209,771 | 92.2597  IM:193,534  AM:0  MM:10,868  GG:5,045 G?:25,466  NM:193,534  DN:209,771 | 91.2619  IM:191,441  AM:0  MM:11,139  GG:6,764 G?:25,569  NM:191,441  DN:209,771 | 91.2929  IM:191,506  AM:0  MM:11,150  GG:6,976 G?:25,281  NM:191,506  DN:209,771 | 91.6700  IM:192,297  AM:0  MM:10,799  GG:7,962 G?:23,855  NM:192,297  DN:209,771 |
| 10: ECTV-MouKre  L:208,043  G:26,870  N:0  A:0 | 92.0598 IM:191,524  AM:0  MM:6,747  GG:11,398 G?:25,244  NM:191,524  DN:208,043 | 94.1767  IM:195,881  AM:47  MM:7,730  GG:9,671 G?:21,584  NM:195,928  DN:208,043 | 95.6879  IM:193,413  AM:5,659  MM:5,387  GG:7,090 G?:23,364  NM:199,072  DN:208,043 | 98.0278  IM:203,940  AM:0  MM:624  GG:23,153 G?:7,196  NM:203,940  DN:208,043 | 98.0648  IM:204,017  AM:0  MM:505  GG:24,865 G?:5,526  NM:204,017  DN:208,043 | 99.0564  IM:206,080  AM:0  MM:23  GG:26,216 G?:2,594  NM:206,080  DN:208,043 | 99.1747  IM:206,326  AM:0  MM:26  GG:25,739 G?:2,822  NM:206,326  DN:208,043 | 99.0848  IM:206,139  AM:0  MM:58  GG:25,954 G?:2,762  NM:206,139  DN:208,043 | 99.7962  IM:207,619  AM:0  MM:37  GG:24,755 G?:2,502  NM:207,619  DN:208,043 |  | 99.0862  IM:206,142  AM:0  MM:19  GG:26,186 G?:2,566  NM:206,142  DN:208,043 | 99.2785  IM:206,542  AM:0  MM:37  GG:25,748 G?:2,586  NM:206,542  DN:208,043 | 99.2857  IM:206,557  AM:0  MM:16  GG:26,093 G?:2,247  NM:206,557  DN:208,043 | 97.8591  IM:203,589  AM:0  MM:615  GG:23,646 G?:7,063  NM:203,589  DN:208,043 | 98.0461  IM:203,961  AM:17  MM:539  GG:24,880 G?:5,516  NM:203,978  DN:208,043 | 96.0532  IM:199,832  AM:0  MM:485  GG:24,828 G?:9,768  NM:199,832  DN:208,043 | 92.6232  IM:192,696  AM:0  MM:10,799  GG:5,866 G?:25,552  NM:192,696  DN:208,043 | 91.8603  IM:191,109  AM:0  MM:11,138  GG:8,159 G?:24,507  NM:191,109  DN:208,043 | 91.8940  IM:191,179  AM:0  MM:11,144  GG:8,371 G?:24,219  NM:191,179  DN:208,043 | 92.2530  IM:191,926  AM:0  MM:10,773  GG:9,293 G?:22,921  NM:191,926  DN:208,043 |
| 11: ECTV-Mp1  L:206,845  G:28,068  N:0  A:0 | 92.7168 IM:191,780  AM:0  MM:6,736  GG:12,841 G?:23,556  NM:191,780  DN:206,845 | 94.6612  IM:195,755  AM:47  MM:7,695  GG:10,708 G?:20,708  NM:195,802  DN:206,845 | 95.8626  IM:192,675  AM:5,612  MM:5,220  GG:7,336 G?:24,070  NM:198,287  DN:206,845 | 98.2383  IM:203,201  AM:0  MM:459  GG:23,447 G?:7,806  NM:203,201  DN:206,845 | 98.0986  IM:202,912  AM:0  MM:446  GG:24,899 G?:6,656  NM:202,912  DN:206,845 | 99.8719  IM:206,580  AM:0  MM:16  GG:27,907 G?:410  NM:206,580  DN:206,845 | 99.9376  IM:206,716  AM:0  MM:19  GG:27,320 G?:858  NM:206,716  DN:206,845 | 99.9488  IM:206,739  AM:0  MM:48  GG:27,742 G?:384  NM:206,739  DN:206,845 | 99.9594  IM:206,761  AM:0  MM:22  GG:25,080 G?:3,050  NM:206,761  DN:206,845 | 99.6601  IM:206,142  AM:0  MM:19  GG:26,186 G?:2,566  NM:206,142  DN:206,845 |  | 99.9647  IM:206,772  AM:0  MM:28  GG:27,167 G?:946  NM:206,772  DN:206,845 | 99.9787  IM:206,801  AM:0  MM:26  GG:27,545 G?:541  NM:206,801  DN:206,845 | 98.1576  IM:203,034  AM:0  MM:459  GG:24,133 G?:7,287  NM:203,034  DN:206,845 | 98.0734  IM:202,846  AM:14  MM:480  GG:24,901 G?:6,672  NM:202,860  DN:206,845 | 96.3620  IM:199,320  AM:0  MM:454  GG:25,483 G?:9,656  NM:199,320  DN:206,845 | 92.7569  IM:191,863  AM:0  MM:10,573  GG:6,005 G?:26,472  NM:191,863  DN:206,845 | 92.4837  IM:191,298  AM:0  MM:11,134  GG:9,542 G?:22,939  NM:191,298  DN:206,845 | 92.4567  IM:191,242  AM:0  MM:11,133  GG:9,621 G?:22,917  NM:191,242  DN:206,845 | 92.6728  IM:191,689  AM:0  MM:10,706  GG:10,187 G?:22,331  NM:191,689  DN:206,845 |
| 12: ECTV-Mp4  L:207,701  G:27,212  N:0  A:0 | 92.3597 IM:191,832  AM:0  MM:6,775  GG:12,076 G?:24,230  NM:191,832  DN:207,701 | 94.3183  IM:195,853  AM:47  MM:7,738  GG:9,993 G?:21,282  NM:195,900  DN:207,701 | 95.5990  IM:192,921  AM:5,639  MM:5,259  GG:6,792 G?:24,302  NM:198,560  DN:207,701 | 98.0785  IM:203,710  AM:0  MM:485  GG:23,126 G?:7,592  NM:203,710  DN:207,701 | 97.8922  IM:203,323  AM:0  MM:472  GG:24,480 G?:6,638  NM:203,323  DN:207,701 | 99.5027  IM:206,668  AM:0  MM:26  GG:27,149 G?:1,070  NM:206,668  DN:207,701 | 99.8455  IM:207,380  AM:0  MM:31  GG:27,140 G?:362  NM:207,380  DN:207,701 | 99.6143  IM:206,900  AM:0  MM:59  GG:27,058 G?:896  NM:206,900  DN:207,701 | 99.8450  IM:207,379  AM:0  MM:40  GG:24,860 G?:2,634  NM:207,379  DN:207,701 | 99.4420  IM:206,542  AM:0  MM:37  GG:25,748 G?:2,586  NM:206,542  DN:207,701 | 99.5527  IM:206,772  AM:0  MM:28  GG:27,167 G?:946  NM:206,772  DN:207,701 |  | 99.6784  IM:207,033  AM:0  MM:42  GG:26,937 G?:901  NM:207,033  DN:207,701 | 97.9981  IM:203,543  AM:0  MM:485  GG:23,812 G?:7,073  NM:203,543  DN:207,701 | 97.8681  IM:203,249  AM:24  MM:506  GG:24,484 G?:6,650  NM:203,273  DN:207,701 | 96.1652  IM:199,736  AM:0  MM:477  GG:25,066 G?:9,634  NM:199,736  DN:207,701 | 92.5301  IM:192,186  AM:0  MM:10,622  GG:5,521 G?:26,584  NM:192,186  DN:207,701 | 92.1459  IM:191,388  AM:0  MM:11,152  GG:8,794 G?:23,579  NM:191,388  DN:207,701 | 92.1608  IM:191,419  AM:0  MM:11,160  GG:8,969 G?:23,365  NM:191,419  DN:207,701 | 92.3635  IM:191,840  AM:0  MM:10,754  GG:9,530 G?:22,789  NM:191,840  DN:207,701 |
| 13: ECTV-Mp5  L:207,350  G:27,563  N:0  A:0 | 92.5078 IM:191,815  AM:0  MM:6,755  GG:12,390 G?:23,953  NM:191,815  DN:207,350 | 94.4567  IM:195,809  AM:47  MM:7,724  GG:10,286 G?:21,047  NM:195,856  DN:207,350 | 95.6904  IM:192,795  AM:5,619  MM:5,240  GG:6,978 G?:24,281  NM:198,414  DN:207,350 | 98.0892  IM:203,388  AM:0  MM:475  GG:23,145 G?:7,905  NM:203,388  DN:207,350 | 97.9503  IM:203,100  AM:0  MM:461  GG:24,597 G?:6,755  NM:203,100  DN:207,350 | 99.6764  IM:206,679  AM:0  MM:30  GG:27,515 G?:689  NM:206,679  DN:207,350 | 99.8245  IM:206,986  AM:0  MM:33  GG:27,099 G?:795  NM:206,986  DN:207,350 | 99.7656  IM:206,864  AM:0  MM:64  GG:27,378 G?:607  NM:206,864  DN:207,350 | 99.8471  IM:207,033  AM:0  MM:35  GG:24,860 G?:2,985  NM:207,033  DN:207,350 | 99.6176  IM:206,557  AM:0  MM:16  GG:26,093 G?:2,247  NM:206,557  DN:207,350 | 99.7352  IM:206,801  AM:0  MM:26  GG:27,545 G?:541  NM:206,801  DN:207,350 | 99.8471  IM:207,033  AM:0  MM:42  GG:26,937 G?:901  NM:207,033  DN:207,350 |  | 98.0087  IM:203,221  AM:0  MM:474  GG:23,830 G?:7,388  NM:203,221  DN:207,350 | 97.9257  IM:203,035  AM:14  MM:495  GG:24,600 G?:6,769  NM:203,049  DN:207,350 | 96.2194  IM:199,511  AM:0  MM:467  GG:25,182 G?:9,753  NM:199,511  DN:207,350 | 92.6024  IM:192,011  AM:0  MM:10,596  GG:5,671 G?:26,635  NM:192,011  DN:207,350 | 92.2966  IM:191,377  AM:0  MM:11,149  GG:9,131 G?:23,256  NM:191,377  DN:207,350 | 92.2821  IM:191,347  AM:0  MM:11,151  GG:9,239 G?:23,176  NM:191,347  DN:207,350 | 92.4837  IM:191,765  AM:0  MM:10,735  GG:9,787 G?:22,626  NM:191,765  DN:207,350 |
| 14: ECTV-Naval  L:207,428  G:27,485  N:0  A:0 | 92.0054 IM:190,845  AM:0  MM:6,292  GG:10,879 G?:26,897  NM:190,845  DN:207,428 | 94.1339  IM:195,213  AM:47  MM:7,271  GG:9,159 G?:23,223  NM:195,260  DN:207,428 | 95.9576  IM:193,403  AM:5,640  MM:4,988  GG:7,277 G?:23,605  NM:199,043  DN:207,428 | 99.3444  IM:206,068  AM:0  MM:253  GG:25,525 G?:3,067  NM:206,068  DN:207,428 | 99.2446  IM:205,861  AM:0  MM:167  GG:26,986 G?:1,899  NM:205,861  DN:207,428 | 97.8576  IM:202,984  AM:0  MM:442  GG:24,154 G?:7,333  NM:202,984  DN:207,428 | 98.0499  IM:203,383  AM:0  MM:449  GG:23,834 G?:7,247  NM:203,383  DN:207,428 | 97.9371  IM:203,149  AM:0  MM:463  GG:23,984 G?:7,317  NM:203,149  DN:207,428 | 98.9857  IM:205,324  AM:0  MM:604  GG:23,642 G?:5,343  NM:205,324  DN:207,428 | 98.1492  IM:203,589  AM:0  MM:615  GG:23,646 G?:7,063  NM:203,589  DN:207,428 | 97.8817  IM:203,034  AM:0  MM:459  GG:24,133 G?:7,287  NM:203,034  DN:207,428 | 98.1271  IM:203,543  AM:0  MM:485  GG:23,812 G?:7,073  NM:203,543  DN:207,428 | 97.9718  IM:203,221  AM:0  MM:474  GG:23,830 G?:7,388  NM:203,221  DN:207,428 |  | 99.2190  IM:205,784  AM:24  MM:204  GG:26,990 G?:1,911  NM:205,808  DN:207,428 | 97.4960  IM:202,234  AM:0  MM:50  GG:27,410 G?:5,219  NM:202,234  DN:207,428 | 92.9036  IM:192,708  AM:0  MM:10,372  GG:6,066 G?:25,767  NM:192,708  DN:207,428 | 91.8188  IM:190,458  AM:0  MM:10,618  GG:7,603 G?:26,234  NM:190,458  DN:207,428 | 91.8632  IM:190,550  AM:0  MM:10,638  GG:7,851 G?:25,874  NM:190,550  DN:207,428 | 92.1780  IM:191,203  AM:0  MM:10,388  GG:8,800 G?:24,522  NM:191,203  DN:207,428 |
| 15: ECTV-Shanghai  L:206,507  G:28,406  N:24  A:25 | 92.3925 IM:190,775  AM:22  MM:6,305  GG:11,765 G?:26,046  NM:190,797  DN:206,507 | 94.6094  IM:195,306  AM:69  MM:7,183  GG:10,107 G?:22,248  NM:195,375  DN:206,507 | 96.4558  IM:193,510  AM:5,678  MM:4,959  GG:8,314 G?:22,452  NM:199,188  DN:206,507 | 99.7269  IM:205,918  AM:25  MM:218  GG:26,286 G?:2,466  NM:205,943  DN:206,507 | 99.9748  IM:206,430  AM:25  MM:38  GG:28,372 G?:48  NM:206,455  DN:206,507 | 98.2359  IM:202,846  AM:18  MM:464  GG:24,977 G?:6,608  NM:202,864  DN:206,507 | 98.3565  IM:203,090  AM:23  MM:471  GG:24,507 G?:6,822  NM:203,113  DN:206,507 | 98.2538  IM:202,877  AM:24  MM:485  GG:24,679 G?:6,848  NM:202,901  DN:206,507 | 99.4455  IM:205,348  AM:14  MM:527  GG:24,524 G?:4,500  NM:205,362  DN:206,507 | 98.7753  IM:203,961  AM:17  MM:539  GG:24,880 G?:5,516  NM:203,978  DN:206,507 | 98.2340  IM:202,846  AM:14  MM:480  GG:24,901 G?:6,672  NM:202,860  DN:206,507 | 98.4340  IM:203,249  AM:24  MM:506  GG:24,484 G?:6,650  NM:203,273  DN:206,507 | 98.3255  IM:203,035  AM:14  MM:495  GG:24,600 G?:6,769  NM:203,049  DN:206,507 | 99.6615  IM:205,784  AM:24  MM:204  GG:26,990 G?:1,911  NM:205,808  DN:206,507 |  | 97.8131  IM:201,972  AM:19  MM:78  GG:28,116 G?:4,728  NM:201,991  DN:206,507 | 93.3712  IM:192,812  AM:6  MM:10,359  GG:7,084 G?:24,652  NM:192,818  DN:206,507 | 92.2153  IM:190,417  AM:14  MM:10,631  GG:8,510 G?:25,341  NM:190,431  DN:206,507 | 92.2603  IM:190,510  AM:14  MM:10,648  GG:8,756 G?:24,985  NM:190,524  DN:206,507 | 92.6429  IM:191,300  AM:14  MM:10,319  GG:9,763 G?:23,517  NM:191,314  DN:206,507 |
| 16: ECTV-WH  L:202,359  G:32,554  N:0  A:0 | 92.8192 IM:187,828  AM:0  MM:5,756  GG:12,395 G?:28,934  NM:187,828  DN:202,359 | 94.9471  IM:192,087  AM:47  MM:6,626  GG:10,457 G?:25,696  NM:192,134  DN:202,359 | 96.6965  IM:190,038  AM:5,636  MM:4,289  GG:8,278 G?:26,672  NM:195,674  DN:202,359 | 99.7554  IM:201,864  AM:0  MM:84  GG:26,221 G?:6,744  NM:201,864  DN:202,359 | 99.8429  IM:202,041  AM:0  MM:43  GG:28,111 G?:4,718  NM:202,041  DN:202,359 | 98.5027  IM:199,329  AM:0  MM:438  GG:25,564 G?:9,582  NM:199,329  DN:202,359 | 98.6262  IM:199,579  AM:0  MM:443  GG:25,093 G?:9,798  NM:199,579  DN:202,359 | 98.5185  IM:199,361  AM:0  MM:457  GG:25,259 G?:9,836  NM:199,361  DN:202,359 | 99.5236  IM:201,395  AM:0  MM:474  GG:24,652 G?:8,392  NM:201,395  DN:202,359 | 98.7512  IM:199,832  AM:0  MM:485  GG:24,828 G?:9,768  NM:199,832  DN:202,359 | 98.4982  IM:199,320  AM:0  MM:454  GG:25,483 G?:9,656  NM:199,320  DN:202,359 | 98.7038  IM:199,736  AM:0  MM:477  GG:25,066 G?:9,634  NM:199,736  DN:202,359 | 98.5926  IM:199,511  AM:0  MM:467  GG:25,182 G?:9,753  NM:199,511  DN:202,359 | 99.9382  IM:202,234  AM:0  MM:50  GG:27,410 G?:5,219  NM:202,234  DN:202,359 | 99.8181  IM:201,972  AM:19  MM:78  GG:28,116 G?:4,728  NM:201,991  DN:202,359 |  | 93.5733  IM:189,354  AM:0  MM:9,659  GG:7,068 G?:28,832  NM:189,354  DN:202,359 | 92.6373  IM:187,460  AM:0  MM:10,068  GG:9,124 G?:28,261  NM:187,460  DN:202,359 | 92.6739  IM:187,534  AM:0  MM:10,088  GG:9,354 G?:27,937  NM:187,534  DN:202,359 | 92.7283  IM:187,644  AM:0  MM:10,165  GG:10,087 G?:27,017  NM:187,644  DN:202,359 |
| 17: CPXV-BR  L:224,499  G:10,414  N:0  A:0 | 90.5042 IM:203,181  AM:0  MM:8,255  GG:8,107 G?:15,370  NM:203,181  DN:224,499 | 93.3581  IM:209,541  AM:47  MM:8,727  GG:7,872 G?:8,726  NM:209,588  DN:224,499 | 95.2361  IM:205,069  AM:8,735  MM:8,090  GG:8,069 G?:4,950  NM:213,804  DN:224,499 | 86.5162  IM:194,228  AM:0  MM:10,435  GG:6,796 G?:23,454  NM:194,228  DN:224,499 | 85.9024  IM:192,850  AM:0  MM:10,337  GG:7,074 G?:24,652  NM:192,850  DN:224,499 | 85.4632  IM:191,864  AM:0  MM:10,549  GG:6,070 G?:26,430  NM:191,864  DN:224,499 | 85.5376  IM:192,031  AM:0  MM:10,569  GG:5,531 G?:26,782  NM:192,031  DN:224,499 | 85.4779  IM:191,897  AM:0  MM:10,567  GG:5,765 G?:26,684  NM:191,897  DN:224,499 | 86.2071  IM:193,534  AM:0  MM:10,868  GG:5,045 G?:25,466  NM:193,534  DN:224,499 | 85.8338  IM:192,696  AM:0  MM:10,799  GG:5,866 G?:25,552  NM:192,696  DN:224,499 | 85.4627  IM:191,863  AM:0  MM:10,573  GG:6,005 G?:26,472  NM:191,863  DN:224,499 | 85.6066  IM:192,186  AM:0  MM:10,622  GG:5,521 G?:26,584  NM:192,186  DN:224,499 | 85.5287  IM:192,011  AM:0  MM:10,596  GG:5,671 G?:26,635  NM:192,011  DN:224,499 | 85.8391  IM:192,708  AM:0  MM:10,372  GG:6,066 G?:25,767  NM:192,708  DN:224,499 | 85.8881  IM:192,812  AM:6  MM:10,359  GG:7,084 G?:24,652  NM:192,818  DN:224,499 | 84.3451  IM:189,354  AM:0  MM:9,659  GG:7,068 G?:28,832  NM:189,354  DN:224,499 |  | 93.2672  IM:209,384  AM:0  MM:8,069  GG:6,909 G?:10,551  NM:209,384  DN:224,499 | 93.3202  IM:209,503  AM:0  MM:8,054  GG:7,149 G?:10,207  NM:209,503  DN:224,499 | 92.5924  IM:207,869  AM:0  MM:9,308  GG:7,315 G?:10,421  NM:207,869  DN:224,499 |
| 18: CPXV-GerMKY  L:220,958  G:13,955  N:0  A:0 | 91.7197 IM:202,662  AM:0  MM:8,622  GG:11,496 G?:12,133  NM:202,662  DN:220,958 | 94.3093  IM:208,337  AM:47  MM:9,149  GG:10,631 G?:6,749  NM:208,384  DN:220,958 | 94.5926  IM:200,744  AM:8,266  MM:8,722  GG:7,448 G?:9,733  NM:209,010  DN:220,958 | 86.1788  IM:190,419  AM:0  MM:10,615  GG:6,708 G?:27,171  NM:190,419  DN:220,958 | 86.1987  IM:190,463  AM:0  MM:10,609  GG:8,500 G?:25,341  NM:190,463  DN:220,958 | 86.5807  IM:191,307  AM:0  MM:11,113  GG:9,618 G?:22,875  NM:191,307  DN:220,958 | 86.6024  IM:191,355  AM:0  MM:11,123  GG:8,950 G?:23,485  NM:191,355  DN:220,958 | 86.5929  IM:191,334  AM:0  MM:11,125  GG:9,301 G?:23,153  NM:191,334  DN:220,958 | 86.6414  IM:191,441  AM:0  MM:11,139  GG:6,764 G?:25,569  NM:191,441  DN:220,958 | 86.4911  IM:191,109  AM:0  MM:11,138  GG:8,159 G?:24,507  NM:191,109  DN:220,958 | 86.5766  IM:191,298  AM:0  MM:11,134  GG:9,542 G?:22,939  NM:191,298  DN:220,958 | 86.6174  IM:191,388  AM:0  MM:11,152  GG:8,794 G?:23,579  NM:191,388  DN:220,958 | 86.6124  IM:191,377  AM:0  MM:11,149  GG:9,131 G?:23,256  NM:191,377  DN:220,958 | 86.1965  IM:190,458  AM:0  MM:10,618  GG:7,603 G?:26,234  NM:190,458  DN:220,958 | 86.1843  IM:190,417  AM:14  MM:10,631  GG:8,510 G?:25,341  NM:190,431  DN:220,958 | 84.8397  IM:187,460  AM:0  MM:10,068  GG:9,124 G?:28,261  NM:187,460  DN:220,958 | 94.7619  IM:209,384  AM:0  MM:8,069  GG:6,909 G?:10,551  NM:209,384  DN:220,958 |  | 99.3958  IM:219,623  AM:0  MM:760  GG:13,516 G?:1,014  NM:219,623  DN:220,958 | 96.5441  IM:213,322  AM:0  MM:5,026  GG:12,027 G?:4,538  NM:213,322  DN:220,958 |
| 19: CPXV-GerMygEK  L:220,822  G:14,091  N:0  A:0 | 91.7540 IM:202,613  AM:0  MM:8,598  GG:11,559 G?:12,143  NM:202,613  DN:220,822 | 94.3606  IM:208,322  AM:47  MM:9,128  GG:10,731 G?:6,685  NM:208,369  DN:220,822 | 94.6889  IM:200,828  AM:8,266  MM:8,724  GG:7,670 G?:9,425  NM:209,094  DN:220,822 | 86.2890  IM:190,545  AM:0  MM:10,628  GG:6,983 G?:26,757  NM:190,545  DN:220,822 | 86.2944  IM:190,557  AM:0  MM:10,626  GG:8,747 G?:24,983  NM:190,557  DN:220,822 | 86.6055  IM:191,244  AM:0  MM:11,116  GG:9,694 G?:22,859  NM:191,244  DN:220,822 | 86.6589  IM:191,362  AM:0  MM:11,130  GG:9,100 G?:23,321  NM:191,362  DN:220,822 | 86.6209  IM:191,278  AM:0  MM:11,126  GG:9,382 G?:23,127  NM:191,278  DN:220,822 | 86.7241  IM:191,506  AM:0  MM:11,150  GG:6,976 G?:25,281  NM:191,506  DN:220,822 | 86.5761  IM:191,179  AM:0  MM:11,144  GG:8,371 G?:24,219  NM:191,179  DN:220,822 | 86.6046  IM:191,242  AM:0  MM:11,133  GG:9,621 G?:22,917  NM:191,242  DN:220,822 | 86.6848  IM:191,419  AM:0  MM:11,160  GG:8,969 G?:23,365  NM:191,419  DN:220,822 | 86.6521  IM:191,347  AM:0  MM:11,151  GG:9,239 G?:23,176  NM:191,347  DN:220,822 | 86.2912  IM:190,550  AM:0  MM:10,638  GG:7,851 G?:25,874  NM:190,550  DN:220,822 | 86.2794  IM:190,510  AM:14  MM:10,648  GG:8,756 G?:24,985  NM:190,524  DN:220,822 | 84.9254  IM:187,534  AM:0  MM:10,088  GG:9,354 G?:27,937  NM:187,534  DN:220,822 | 94.8742  IM:209,503  AM:0  MM:8,054  GG:7,149 G?:10,207  NM:209,503  DN:220,822 | 99.4570  IM:219,623  AM:0  MM:760  GG:13,516 G?:1,014  NM:219,623  DN:220,822 |  | 96.6874  IM:213,507  AM:0  MM:4,995  GG:12,317 G?:4,094  NM:213,507  DN:220,822 |
| 20: CPXV-No-H2  L:220,276  G:14,637  N:0  A:0 | 90.9464 IM:200,333  AM:0  MM:10,058  GG:11,285 G?:13,237  NM:200,333  DN:220,276 | 93.7969  IM:206,565  AM:47  MM:10,614  GG:11,006 G?:6,681  NM:206,612  DN:220,276 | 94.2717  IM:199,432  AM:8,226  MM:10,035  GG:8,091 G?:9,129  NM:207,658  DN:220,276 | 87.0699  IM:191,794  AM:0  MM:10,297  GG:8,447 G?:24,375  NM:191,794  DN:220,276 | 86.8683  IM:191,350  AM:0  MM:10,291  GG:9,751 G?:23,521  NM:191,350  DN:220,276 | 87.0240  IM:191,693  AM:0  MM:10,688  GG:10,261 G?:22,271  NM:191,693  DN:220,276 | 87.0621  IM:191,777  AM:0  MM:10,716  GG:9,647 G?:22,773  NM:191,777  DN:220,276 | 87.0372  IM:191,722  AM:0  MM:10,695  GG:9,941 G?:22,555  NM:191,722  DN:220,276 | 87.2982  IM:192,297  AM:0  MM:10,799  GG:7,962 G?:23,855  NM:192,297  DN:220,276 | 87.1298  IM:191,926  AM:0  MM:10,773  GG:9,293 G?:22,921  NM:191,926  DN:220,276 | 87.0222  IM:191,689  AM:0  MM:10,706  GG:10,187 G?:22,331  NM:191,689  DN:220,276 | 87.0907  IM:191,840  AM:0  MM:10,754  GG:9,530 G?:22,789  NM:191,840  DN:220,276 | 87.0567  IM:191,765  AM:0  MM:10,735  GG:9,787 G?:22,626  NM:191,765  DN:220,276 | 86.8016  IM:191,203  AM:0  MM:10,388  GG:8,800 G?:24,522  NM:191,203  DN:220,276 | 86.8519  IM:191,300  AM:14  MM:10,319  GG:9,763 G?:23,517  NM:191,314  DN:220,276 | 85.1859  IM:187,644  AM:0  MM:10,165  GG:10,087 G?:27,017  NM:187,644  DN:220,276 | 94.3675  IM:207,869  AM:0  MM:9,308  GG:7,315 G?:10,421  NM:207,869  DN:220,276 | 96.8431  IM:213,322  AM:0  MM:5,026  GG:12,027 G?:4,538  NM:213,322  DN:220,276 | 96.9270  IM:213,507  AM:0  MM:4,995  GG:12,317 G?:4,094  NM:213,507  DN:220,276 |  |
|  | 1 | 2 | 3 | 4 | 5 | 6 | 7 | 8 | 9 | 10 | 11 | 12 | 13 | 14 | 15 | 16 | 17 | 18 | 19 | 20 |

Generated at
14:30:26 (UTC) on 2026-12-14

Command line:
 `/Users/terry/charite/ectv/.venv/bin/fasta-identity-table.py --addZeroes --digits 4 --footer --highlightBest --identityDenominator row --numberedColumns --percent --showAmbiguous --showGaps --showLengths --showNs --showNumerator --showDenominator --color '0.96 #DDD' --color '0.97 #CCC' --color '0.98 #BBB' --color '0.99 #AAA' --htmlFile whole-genome-ceir.html --textFile whole-genome-ceir.tsv`
