## Supplementary data files for "Orthopoxvirus in a Bronze Age human": whole-genome-eir.html

### Sequence versus sequence identity table

The table cells below show the nucleotide identity percent for the
sequences (in bold for the best value in each row).
The identity percent numerator is the sum of the number of identical nucleotides plus the number of ambiguously-matching nucleotides.
The number of non-gap non-no-coverage nucleotides found in the first sequence (that of the table row) is used as the denominator. This makes it possible to see the percentages of either A or B that are matched by comparing the value in row A / column B with that in row B /column A. The values will in general *not* be symmetric.

Key to abbreviations:

- L: sequence **L**ength.
- G: number of **G**aps in sequence.
- N: number of fully-ambiguous **N** characters in sequence.
- A: number of **A**mbiguous characters in sequence (including Ns).
- IM: **I**dentical nucleotide **M**atches.
- AM: **A**mbiguous nucleotide **M**atches.
- MM: Nucleotide **M**is**m**atches.
- GG: **G**ap/**G**ap matches
  (both sequences have gaps).
- G?: **G**ap/Non-gap mismatches (one sequence has
  a gap).
- NM: The **N**u**M**erator used to
  calculate the identity percent.
- DN: The **D**e**N**ominator used to
  calculate the identity percent.

|  |  |  |  |  |  |  |  |  |  |  |  |  |  |  |  |  |
| --- | --- | --- | --- | --- | --- | --- | --- | --- | --- | --- | --- | --- | --- | --- | --- | --- |
|  | 1 | 2 | 3 | 4 | 5 | 6 | 7 | 8 | 9 | 10 | 11 | 12 | 13 | 14 | 15 | 16 |
| 1: OPV-Abatino  L:213,743  G:17,295  N:0  A:0 |  | 99.2940 IM:212,187  AM:47  MM:1,134  GG:9,806 G?:7,864  NM:212,234  DN:213,743 | 97.9934  IM:201,183  AM:8,271  MM:3,750  GG:6,260 G?:11,574  NM:209,454  DN:213,743 | 89.2712  IM:190,811  AM:0  MM:6,303  GG:6,128 G?:27,796  NM:190,811  DN:213,743 | 89.2815  IM:190,833  AM:0  MM:6,284  GG:7,885 G?:26,036  NM:190,833  DN:213,743 | 89.7452  IM:191,824  AM:0  MM:6,711  GG:9,073 G?:23,430  NM:191,824  DN:213,743 | 89.7456  IM:191,825  AM:0  MM:6,732  GG:8,369 G?:24,112  NM:191,825  DN:213,743 | 89.7484  IM:191,831  AM:0  MM:6,717  GG:8,730 G?:23,760  NM:191,831  DN:213,743 | 89.7784  IM:191,895  AM:0  MM:6,740  GG:6,159 G?:26,244  NM:191,895  DN:213,743 | 89.6048  IM:191,524  AM:0  MM:6,747  GG:7,523 G?:25,244  NM:191,524  DN:213,743 | 89.7246  IM:191,780  AM:0  MM:6,736  GG:8,966 G?:23,556  NM:191,780  DN:213,743 | 89.7489  IM:191,832  AM:0  MM:6,775  GG:8,201 G?:24,230  NM:191,832  DN:213,743 | 89.7410  IM:191,815  AM:0  MM:6,755  GG:8,515 G?:23,953  NM:191,815  DN:213,743 | 89.2871  IM:190,845  AM:0  MM:6,292  GG:7,004 G?:26,897  NM:190,845  DN:213,743 | 89.2647  IM:190,775  AM:22  MM:6,305  GG:7,890 G?:26,046  NM:190,797  DN:213,743 | 87.8756  IM:187,828  AM:0  MM:5,756  GG:8,520 G?:28,934  NM:187,828  DN:213,743 |
| 2: OPV-Tuscany  L:220,857  G:10,181  N:52  A:52 | 96.0957 IM:212,187  AM:47  MM:1,134  GG:9,806 G?:7,864  NM:212,234  DN:220,857 |  | 97.8941  IM:207,850  AM:8,356  MM:3,853  GG:6,001 G?:4,978  NM:216,206  DN:220,857 | 88.6026  IM:195,638  AM:47  MM:7,161  GG:4,746 G?:23,446  NM:195,685  DN:220,857 | 88.4785  IM:195,364  AM:47  MM:7,158  GG:6,223 G?:22,246  NM:195,411  DN:220,857 | 88.6750  IM:195,798  AM:47  MM:7,670  GG:6,939 G?:20,584  NM:195,845  DN:220,857 | 88.6759  IM:195,800  AM:47  MM:7,701  GG:6,246 G?:21,244  NM:195,847  DN:220,857 | 88.6850  IM:195,820  AM:47  MM:7,678  GG:6,613 G?:20,880  NM:195,867  DN:220,857 | 88.9046  IM:196,305  AM:47  MM:7,740  GG:4,502 G?:22,444  NM:196,352  DN:220,857 | 88.7126  IM:195,881  AM:47  MM:7,730  GG:5,796 G?:21,584  NM:195,928  DN:220,857 | 88.6556  IM:195,755  AM:47  MM:7,695  GG:6,833 G?:20,708  NM:195,802  DN:220,857 | 88.6999  IM:195,853  AM:47  MM:7,738  GG:6,118 G?:21,282  NM:195,900  DN:220,857 | 88.6800  IM:195,809  AM:47  MM:7,724  GG:6,411 G?:21,047  NM:195,856  DN:220,857 | 88.4101  IM:195,213  AM:47  MM:7,271  GG:5,284 G?:23,223  NM:195,260  DN:220,857 | 88.4622  IM:195,306  AM:69  MM:7,183  GG:6,232 G?:22,248  NM:195,375  DN:220,857 | 86.9948  IM:192,087  AM:47  MM:6,626  GG:6,582 G?:25,696  NM:192,134  DN:220,857 |
| 3: OPV-RISE254  L:224,239  G:6,799  N:8,459  A:9,062 | 93.4066 IM:201,183  AM:8,271  MM:3,750  GG:6,260 G?:11,574  NM:209,454  DN:224,239 | 96.4177  IM:207,850  AM:8,356  MM:3,853  GG:6,001 G?:4,978  NM:216,206  DN:224,239 |  | 89.4314  IM:194,853  AM:5,687  MM:4,910  GG:3,968 G?:21,620  NM:200,540  DN:224,239 | 88.8454  IM:193,563  AM:5,663  MM:4,931  GG:4,429 G?:22,452  NM:199,226  DN:224,239 | 88.4378  IM:192,702  AM:5,610  MM:5,189  GG:3,543 G?:23,994  NM:198,312  DN:224,239 | 88.4940  IM:192,820  AM:5,618  MM:5,221  GG:2,975 G?:24,404  NM:198,438  DN:224,239 | 88.4521  IM:192,731  AM:5,613  MM:5,209  GG:3,239 G?:24,246  NM:198,344  DN:224,239 | 89.1321  IM:194,184  AM:5,685  MM:5,449  GG:2,346 G?:23,374  NM:199,869  DN:224,239 | 88.7767  IM:193,413  AM:5,659  MM:5,387  GG:3,215 G?:23,364  NM:199,072  DN:224,239 | 88.4266  IM:192,675  AM:5,612  MM:5,220  GG:3,461 G?:24,070  NM:198,287  DN:224,239 | 88.5484  IM:192,921  AM:5,639  MM:5,259  GG:2,917 G?:24,302  NM:198,560  DN:224,239 | 88.4833  IM:192,795  AM:5,619  MM:5,240  GG:3,103 G?:24,281  NM:198,414  DN:224,239 | 88.7638  IM:193,403  AM:5,640  MM:4,988  GG:3,402 G?:23,605  NM:199,043  DN:224,239 | 88.8284  IM:193,510  AM:5,678  MM:4,959  GG:4,439 G?:22,452  NM:199,188  DN:224,239 | 87.2614  IM:190,038  AM:5,636  MM:4,289  GG:4,403 G?:26,672  NM:195,674  DN:224,239 |
| 4: ECTV-C-Tan-GD01  L:208,281  G:22,757  N:0  A:0 | 91.6123 IM:190,811  AM:0  MM:6,303  GG:6,128 G?:27,796  NM:190,811  DN:208,281 | 93.9524  IM:195,638  AM:47  MM:7,161  GG:4,746 G?:23,446  NM:195,685  DN:208,281 | 96.2834  IM:194,853  AM:5,687  MM:4,910  GG:3,968 G?:21,620  NM:200,540  DN:208,281 |  | 98.9020  IM:205,994  AM:0  MM:181  GG:22,405 G?:2,458  NM:205,994  DN:208,281 | 97.4962  IM:203,066  AM:0  MM:443  GG:19,509 G?:8,020  NM:203,066  DN:208,281 | 97.7305  IM:203,554  AM:0  MM:450  GG:19,278 G?:7,756  NM:203,554  DN:208,281 | 97.6176  IM:203,319  AM:0  MM:463  GG:19,426 G?:7,830  NM:203,319  DN:208,281 | 98.6960  IM:205,565  AM:0  MM:627  GG:19,178 G?:5,668  NM:205,565  DN:208,281 | 97.9158  IM:203,940  AM:0  MM:624  GG:19,278 G?:7,196  NM:203,940  DN:208,281 | 97.5610  IM:203,201  AM:0  MM:459  GG:19,572 G?:7,806  NM:203,201  DN:208,281 | 97.8054  IM:203,710  AM:0  MM:485  GG:19,251 G?:7,592  NM:203,710  DN:208,281 | 97.6508  IM:203,388  AM:0  MM:475  GG:19,270 G?:7,905  NM:203,388  DN:208,281 | 98.9375  IM:206,068  AM:0  MM:253  GG:21,650 G?:3,067  NM:206,068  DN:208,281 | 98.8775  IM:205,918  AM:25  MM:218  GG:22,411 G?:2,466  NM:205,943  DN:208,281 | 96.9191  IM:201,864  AM:0  MM:84  GG:22,346 G?:6,744  NM:201,864  DN:208,281 |
| 5: ECTV-ERPV  L:206,527  G:24,511  N:0  A:0 | 92.4010 IM:190,833  AM:0  MM:6,284  GG:7,885 G?:26,036  NM:190,833  DN:206,527 | 94.6177  IM:195,364  AM:47  MM:7,158  GG:6,223 G?:22,246  NM:195,411  DN:206,527 | 96.4649  IM:193,563  AM:5,663  MM:4,931  GG:4,429 G?:22,452  NM:199,226  DN:206,527 | 99.7419  IM:205,994  AM:0  MM:181  GG:22,405 G?:2,458  NM:205,994  DN:206,527 |  | 98.2516  IM:202,916  AM:0  MM:430  GG:21,100 G?:6,592  NM:202,916  DN:206,527 | 98.3721  IM:203,165  AM:0  MM:437  GG:20,630 G?:6,806  NM:203,165  DN:206,527 | 98.2700  IM:202,954  AM:0  MM:451  GG:20,803 G?:6,830  NM:202,954  DN:206,527 | 99.4596  IM:205,411  AM:0  MM:493  GG:20,644 G?:4,490  NM:205,411  DN:206,527 | 98.7847  IM:204,017  AM:0  MM:505  GG:20,990 G?:5,526  NM:204,017  DN:206,527 | 98.2496  IM:202,912  AM:0  MM:446  GG:21,024 G?:6,656  NM:202,912  DN:206,527 | 98.4486  IM:203,323  AM:0  MM:472  GG:20,605 G?:6,638  NM:203,323  DN:206,527 | 98.3407  IM:203,100  AM:0  MM:461  GG:20,722 G?:6,755  NM:203,100  DN:206,527 | 99.6775  IM:205,861  AM:0  MM:167  GG:23,111 G?:1,899  NM:205,861  DN:206,527 | 99.9651  IM:206,430  AM:25  MM:38  GG:24,497 G?:48  NM:206,455  DN:206,527 | 97.8279  IM:202,041  AM:0  MM:43  GG:24,236 G?:4,718  NM:202,041  DN:206,527 |
| 6: ECTV-Hampstead  L:206,757  G:24,281  N:0  A:0 | 92.7775 IM:191,824  AM:0  MM:6,711  GG:9,073 G?:23,430  NM:191,824  DN:206,757 | 94.7223  IM:195,798  AM:47  MM:7,670  GG:6,939 G?:20,584  NM:195,845  DN:206,757 | 95.9155  IM:192,702  AM:5,610  MM:5,189  GG:3,543 G?:23,994  NM:198,312  DN:206,757 | 98.2148  IM:203,066  AM:0  MM:443  GG:19,509 G?:8,020  NM:203,066  DN:206,757 | 98.1423  IM:202,916  AM:0  MM:430  GG:21,100 G?:6,592  NM:202,916  DN:206,757 |  | 99.9686  IM:206,692  AM:0  MM:3  GG:23,493 G?:850  NM:206,692  DN:206,757 | 99.9555  IM:206,665  AM:0  MM:31  GG:23,864 G?:478  NM:206,665  DN:206,757 | 99.9898  IM:206,736  AM:0  MM:6  GG:21,252 G?:3,044  NM:206,736  DN:206,757 | 99.6726  IM:206,080  AM:0  MM:23  GG:22,341 G?:2,594  NM:206,080  DN:206,757 | 99.9144  IM:206,580  AM:0  MM:16  GG:24,032 G?:410  NM:206,580  DN:206,757 | 99.9570  IM:206,668  AM:0  MM:26  GG:23,274 G?:1,070  NM:206,668  DN:206,757 | 99.9623  IM:206,679  AM:0  MM:30  GG:23,640 G?:689  NM:206,679  DN:206,757 | 98.1752  IM:202,984  AM:0  MM:442  GG:20,279 G?:7,333  NM:202,984  DN:206,757 | 98.1171  IM:202,846  AM:18  MM:464  GG:21,102 G?:6,608  NM:202,864  DN:206,757 | 96.4074  IM:199,329  AM:0  MM:438  GG:21,689 G?:9,582  NM:199,329  DN:206,757 |
| 7: ECTV-Ishibashi  L:207,483  G:23,555  N:0  A:0 | 92.4534 IM:191,825  AM:0  MM:6,732  GG:8,369 G?:24,112  NM:191,825  DN:207,483 | 94.3918  IM:195,800  AM:47  MM:7,701  GG:6,246 G?:21,244  NM:195,847  DN:207,483 | 95.6406  IM:192,820  AM:5,618  MM:5,221  GG:2,975 G?:24,404  NM:198,438  DN:207,483 | 98.1064  IM:203,554  AM:0  MM:450  GG:19,278 G?:7,756  NM:203,554  DN:207,483 | 97.9189  IM:203,165  AM:0  MM:437  GG:20,630 G?:6,806  NM:203,165  DN:207,483 | 99.6188  IM:206,692  AM:0  MM:3  GG:23,493 G?:850  NM:206,692  DN:207,483 |  | 99.7026  IM:206,866  AM:0  MM:34  GG:23,342 G?:796  NM:206,866  DN:207,483 | 99.8843  IM:207,243  AM:0  MM:9  GG:21,036 G?:2,750  NM:207,243  DN:207,483 | 99.4424  IM:206,326  AM:0  MM:26  GG:21,864 G?:2,822  NM:206,326  DN:207,483 | 99.6303  IM:206,716  AM:0  MM:19  GG:23,445 G?:858  NM:206,716  DN:207,483 | 99.9504  IM:207,380  AM:0  MM:31  GG:23,265 G?:362  NM:207,380  DN:207,483 | 99.7605  IM:206,986  AM:0  MM:33  GG:23,224 G?:795  NM:206,986  DN:207,483 | 98.0239  IM:203,383  AM:0  MM:449  GG:19,959 G?:7,247  NM:203,383  DN:207,483 | 97.8938  IM:203,090  AM:23  MM:471  GG:20,632 G?:6,822  NM:203,113  DN:207,483 | 96.1905  IM:199,579  AM:0  MM:443  GG:21,218 G?:9,798  NM:199,579  DN:207,483 |
| 8: ECTV-Mill Hill  L:207,113  G:23,925  N:0  A:0 | 92.6214 IM:191,831  AM:0  MM:6,717  GG:8,730 G?:23,760  NM:191,831  DN:207,113 | 94.5701  IM:195,820  AM:47  MM:7,678  GG:6,613 G?:20,880  NM:195,867  DN:207,113 | 95.7661  IM:192,731  AM:5,613  MM:5,209  GG:3,239 G?:24,246  NM:198,344  DN:207,113 | 98.1681  IM:203,319  AM:0  MM:463  GG:19,426 G?:7,830  NM:203,319  DN:207,113 | 97.9919  IM:202,954  AM:0  MM:451  GG:20,803 G?:6,830  NM:202,954  DN:207,113 | 99.7837  IM:206,665  AM:0  MM:31  GG:23,864 G?:478  NM:206,665  DN:207,113 | 99.8807  IM:206,866  AM:0  MM:34  GG:23,342 G?:796  NM:206,866  DN:207,113 |  | 99.8943  IM:206,894  AM:0  MM:37  GG:21,085 G?:3,022  NM:206,894  DN:207,113 | 99.5297  IM:206,139  AM:0  MM:58  GG:22,079 G?:2,762  NM:206,139  DN:207,113 | 99.8194  IM:206,739  AM:0  MM:48  GG:23,867 G?:384  NM:206,739  DN:207,113 | 99.8972  IM:206,900  AM:0  MM:59  GG:23,183 G?:896  NM:206,900  DN:207,113 | 99.8798  IM:206,864  AM:0  MM:64  GG:23,503 G?:607  NM:206,864  DN:207,113 | 98.0861  IM:203,149  AM:0  MM:463  GG:20,109 G?:7,317  NM:203,149  DN:207,113 | 97.9663  IM:202,877  AM:24  MM:485  GG:20,804 G?:6,848  NM:202,901  DN:207,113 | 96.2571  IM:199,361  AM:0  MM:457  GG:21,384 G?:9,836  NM:199,361  DN:207,113 |
| 9: ECTV-Moscow  L:209,771  G:21,267  N:0  A:0 | 91.4783 IM:191,895  AM:0  MM:6,740  GG:6,159 G?:26,244  NM:191,895  DN:209,771 | 93.6030  IM:196,305  AM:47  MM:7,740  GG:4,502 G?:22,444  NM:196,352  DN:209,771 | 95.2796  IM:194,184  AM:5,685  MM:5,449  GG:2,346 G?:23,374  NM:199,869  DN:209,771 | 97.9950  IM:205,565  AM:0  MM:627  GG:19,178 G?:5,668  NM:205,565  DN:209,771 | 97.9215  IM:205,411  AM:0  MM:493  GG:20,644 G?:4,490  NM:205,411  DN:209,771 | 98.5532  IM:206,736  AM:0  MM:6  GG:21,252 G?:3,044  NM:206,736  DN:209,771 | 98.7949  IM:207,243  AM:0  MM:9  GG:21,036 G?:2,750  NM:207,243  DN:209,771 | 98.6285  IM:206,894  AM:0  MM:37  GG:21,085 G?:3,022  NM:206,894  DN:209,771 |  | 98.9741  IM:207,619  AM:0  MM:37  GG:20,880 G?:2,502  NM:207,619  DN:209,771 | 98.5651  IM:206,761  AM:0  MM:22  GG:21,205 G?:3,050  NM:206,761  DN:209,771 | 98.8597  IM:207,379  AM:0  MM:40  GG:20,985 G?:2,634  NM:207,379  DN:209,771 | 98.6948  IM:207,033  AM:0  MM:35  GG:20,985 G?:2,985  NM:207,033  DN:209,771 | 97.8801  IM:205,324  AM:0  MM:604  GG:19,767 G?:5,343  NM:205,324  DN:209,771 | 97.8982  IM:205,348  AM:14  MM:527  GG:20,649 G?:4,500  NM:205,362  DN:209,771 | 96.0071  IM:201,395  AM:0  MM:474  GG:20,777 G?:8,392  NM:201,395  DN:209,771 |
| 10: ECTV-MouKre  L:208,043  G:22,995  N:0  A:0 | 92.0598 IM:191,524  AM:0  MM:6,747  GG:7,523 G?:25,244  NM:191,524  DN:208,043 | 94.1767  IM:195,881  AM:47  MM:7,730  GG:5,796 G?:21,584  NM:195,928  DN:208,043 | 95.6879  IM:193,413  AM:5,659  MM:5,387  GG:3,215 G?:23,364  NM:199,072  DN:208,043 | 98.0278  IM:203,940  AM:0  MM:624  GG:19,278 G?:7,196  NM:203,940  DN:208,043 | 98.0648  IM:204,017  AM:0  MM:505  GG:20,990 G?:5,526  NM:204,017  DN:208,043 | 99.0564  IM:206,080  AM:0  MM:23  GG:22,341 G?:2,594  NM:206,080  DN:208,043 | 99.1747  IM:206,326  AM:0  MM:26  GG:21,864 G?:2,822  NM:206,326  DN:208,043 | 99.0848  IM:206,139  AM:0  MM:58  GG:22,079 G?:2,762  NM:206,139  DN:208,043 | 99.7962  IM:207,619  AM:0  MM:37  GG:20,880 G?:2,502  NM:207,619  DN:208,043 |  | 99.0862  IM:206,142  AM:0  MM:19  GG:22,311 G?:2,566  NM:206,142  DN:208,043 | 99.2785  IM:206,542  AM:0  MM:37  GG:21,873 G?:2,586  NM:206,542  DN:208,043 | 99.2857  IM:206,557  AM:0  MM:16  GG:22,218 G?:2,247  NM:206,557  DN:208,043 | 97.8591  IM:203,589  AM:0  MM:615  GG:19,771 G?:7,063  NM:203,589  DN:208,043 | 98.0461  IM:203,961  AM:17  MM:539  GG:21,005 G?:5,516  NM:203,978  DN:208,043 | 96.0532  IM:199,832  AM:0  MM:485  GG:20,953 G?:9,768  NM:199,832  DN:208,043 |
| 11: ECTV-Mp1  L:206,845  G:24,193  N:0  A:0 | 92.7168 IM:191,780  AM:0  MM:6,736  GG:8,966 G?:23,556  NM:191,780  DN:206,845 | 94.6612  IM:195,755  AM:47  MM:7,695  GG:6,833 G?:20,708  NM:195,802  DN:206,845 | 95.8626  IM:192,675  AM:5,612  MM:5,220  GG:3,461 G?:24,070  NM:198,287  DN:206,845 | 98.2383  IM:203,201  AM:0  MM:459  GG:19,572 G?:7,806  NM:203,201  DN:206,845 | 98.0986  IM:202,912  AM:0  MM:446  GG:21,024 G?:6,656  NM:202,912  DN:206,845 | 99.8719  IM:206,580  AM:0  MM:16  GG:24,032 G?:410  NM:206,580  DN:206,845 | 99.9376  IM:206,716  AM:0  MM:19  GG:23,445 G?:858  NM:206,716  DN:206,845 | 99.9488  IM:206,739  AM:0  MM:48  GG:23,867 G?:384  NM:206,739  DN:206,845 | 99.9594  IM:206,761  AM:0  MM:22  GG:21,205 G?:3,050  NM:206,761  DN:206,845 | 99.6601  IM:206,142  AM:0  MM:19  GG:22,311 G?:2,566  NM:206,142  DN:206,845 |  | 99.9647  IM:206,772  AM:0  MM:28  GG:23,292 G?:946  NM:206,772  DN:206,845 | 99.9787  IM:206,801  AM:0  MM:26  GG:23,670 G?:541  NM:206,801  DN:206,845 | 98.1576  IM:203,034  AM:0  MM:459  GG:20,258 G?:7,287  NM:203,034  DN:206,845 | 98.0734  IM:202,846  AM:14  MM:480  GG:21,026 G?:6,672  NM:202,860  DN:206,845 | 96.3620  IM:199,320  AM:0  MM:454  GG:21,608 G?:9,656  NM:199,320  DN:206,845 |
| 12: ECTV-Mp4  L:207,701  G:23,337  N:0  A:0 | 92.3597 IM:191,832  AM:0  MM:6,775  GG:8,201 G?:24,230  NM:191,832  DN:207,701 | 94.3183  IM:195,853  AM:47  MM:7,738  GG:6,118 G?:21,282  NM:195,900  DN:207,701 | 95.5990  IM:192,921  AM:5,639  MM:5,259  GG:2,917 G?:24,302  NM:198,560  DN:207,701 | 98.0785  IM:203,710  AM:0  MM:485  GG:19,251 G?:7,592  NM:203,710  DN:207,701 | 97.8922  IM:203,323  AM:0  MM:472  GG:20,605 G?:6,638  NM:203,323  DN:207,701 | 99.5027  IM:206,668  AM:0  MM:26  GG:23,274 G?:1,070  NM:206,668  DN:207,701 | 99.8455  IM:207,380  AM:0  MM:31  GG:23,265 G?:362  NM:207,380  DN:207,701 | 99.6143  IM:206,900  AM:0  MM:59  GG:23,183 G?:896  NM:206,900  DN:207,701 | 99.8450  IM:207,379  AM:0  MM:40  GG:20,985 G?:2,634  NM:207,379  DN:207,701 | 99.4420  IM:206,542  AM:0  MM:37  GG:21,873 G?:2,586  NM:206,542  DN:207,701 | 99.5527  IM:206,772  AM:0  MM:28  GG:23,292 G?:946  NM:206,772  DN:207,701 |  | 99.6784  IM:207,033  AM:0  MM:42  GG:23,062 G?:901  NM:207,033  DN:207,701 | 97.9981  IM:203,543  AM:0  MM:485  GG:19,937 G?:7,073  NM:203,543  DN:207,701 | 97.8681  IM:203,249  AM:24  MM:506  GG:20,609 G?:6,650  NM:203,273  DN:207,701 | 96.1652  IM:199,736  AM:0  MM:477  GG:21,191 G?:9,634  NM:199,736  DN:207,701 |
| 13: ECTV-Mp5  L:207,350  G:23,688  N:0  A:0 | 92.5078 IM:191,815  AM:0  MM:6,755  GG:8,515 G?:23,953  NM:191,815  DN:207,350 | 94.4567  IM:195,809  AM:47  MM:7,724  GG:6,411 G?:21,047  NM:195,856  DN:207,350 | 95.6904  IM:192,795  AM:5,619  MM:5,240  GG:3,103 G?:24,281  NM:198,414  DN:207,350 | 98.0892  IM:203,388  AM:0  MM:475  GG:19,270 G?:7,905  NM:203,388  DN:207,350 | 97.9503  IM:203,100  AM:0  MM:461  GG:20,722 G?:6,755  NM:203,100  DN:207,350 | 99.6764  IM:206,679  AM:0  MM:30  GG:23,640 G?:689  NM:206,679  DN:207,350 | 99.8245  IM:206,986  AM:0  MM:33  GG:23,224 G?:795  NM:206,986  DN:207,350 | 99.7656  IM:206,864  AM:0  MM:64  GG:23,503 G?:607  NM:206,864  DN:207,350 | 99.8471  IM:207,033  AM:0  MM:35  GG:20,985 G?:2,985  NM:207,033  DN:207,350 | 99.6176  IM:206,557  AM:0  MM:16  GG:22,218 G?:2,247  NM:206,557  DN:207,350 | 99.7352  IM:206,801  AM:0  MM:26  GG:23,670 G?:541  NM:206,801  DN:207,350 | 99.8471  IM:207,033  AM:0  MM:42  GG:23,062 G?:901  NM:207,033  DN:207,350 |  | 98.0087  IM:203,221  AM:0  MM:474  GG:19,955 G?:7,388  NM:203,221  DN:207,350 | 97.9257  IM:203,035  AM:14  MM:495  GG:20,725 G?:6,769  NM:203,049  DN:207,350 | 96.2194  IM:199,511  AM:0  MM:467  GG:21,307 G?:9,753  NM:199,511  DN:207,350 |
| 14: ECTV-Naval  L:207,428  G:23,610  N:0  A:0 | 92.0054 IM:190,845  AM:0  MM:6,292  GG:7,004 G?:26,897  NM:190,845  DN:207,428 | 94.1339  IM:195,213  AM:47  MM:7,271  GG:5,284 G?:23,223  NM:195,260  DN:207,428 | 95.9576  IM:193,403  AM:5,640  MM:4,988  GG:3,402 G?:23,605  NM:199,043  DN:207,428 | 99.3444  IM:206,068  AM:0  MM:253  GG:21,650 G?:3,067  NM:206,068  DN:207,428 | 99.2446  IM:205,861  AM:0  MM:167  GG:23,111 G?:1,899  NM:205,861  DN:207,428 | 97.8576  IM:202,984  AM:0  MM:442  GG:20,279 G?:7,333  NM:202,984  DN:207,428 | 98.0499  IM:203,383  AM:0  MM:449  GG:19,959 G?:7,247  NM:203,383  DN:207,428 | 97.9371  IM:203,149  AM:0  MM:463  GG:20,109 G?:7,317  NM:203,149  DN:207,428 | 98.9857  IM:205,324  AM:0  MM:604  GG:19,767 G?:5,343  NM:205,324  DN:207,428 | 98.1492  IM:203,589  AM:0  MM:615  GG:19,771 G?:7,063  NM:203,589  DN:207,428 | 97.8817  IM:203,034  AM:0  MM:459  GG:20,258 G?:7,287  NM:203,034  DN:207,428 | 98.1271  IM:203,543  AM:0  MM:485  GG:19,937 G?:7,073  NM:203,543  DN:207,428 | 97.9718  IM:203,221  AM:0  MM:474  GG:19,955 G?:7,388  NM:203,221  DN:207,428 |  | 99.2190  IM:205,784  AM:24  MM:204  GG:23,115 G?:1,911  NM:205,808  DN:207,428 | 97.4960  IM:202,234  AM:0  MM:50  GG:23,535 G?:5,219  NM:202,234  DN:207,428 |
| 15: ECTV-Shanghai  L:206,507  G:24,531  N:24  A:25 | 92.3925 IM:190,775  AM:22  MM:6,305  GG:7,890 G?:26,046  NM:190,797  DN:206,507 | 94.6094  IM:195,306  AM:69  MM:7,183  GG:6,232 G?:22,248  NM:195,375  DN:206,507 | 96.4558  IM:193,510  AM:5,678  MM:4,959  GG:4,439 G?:22,452  NM:199,188  DN:206,507 | 99.7269  IM:205,918  AM:25  MM:218  GG:22,411 G?:2,466  NM:205,943  DN:206,507 | 99.9748  IM:206,430  AM:25  MM:38  GG:24,497 G?:48  NM:206,455  DN:206,507 | 98.2359  IM:202,846  AM:18  MM:464  GG:21,102 G?:6,608  NM:202,864  DN:206,507 | 98.3565  IM:203,090  AM:23  MM:471  GG:20,632 G?:6,822  NM:203,113  DN:206,507 | 98.2538  IM:202,877  AM:24  MM:485  GG:20,804 G?:6,848  NM:202,901  DN:206,507 | 99.4455  IM:205,348  AM:14  MM:527  GG:20,649 G?:4,500  NM:205,362  DN:206,507 | 98.7753  IM:203,961  AM:17  MM:539  GG:21,005 G?:5,516  NM:203,978  DN:206,507 | 98.2340  IM:202,846  AM:14  MM:480  GG:21,026 G?:6,672  NM:202,860  DN:206,507 | 98.4340  IM:203,249  AM:24  MM:506  GG:20,609 G?:6,650  NM:203,273  DN:206,507 | 98.3255  IM:203,035  AM:14  MM:495  GG:20,725 G?:6,769  NM:203,049  DN:206,507 | 99.6615  IM:205,784  AM:24  MM:204  GG:23,115 G?:1,911  NM:205,808  DN:206,507 |  | 97.8131  IM:201,972  AM:19  MM:78  GG:24,241 G?:4,728  NM:201,991  DN:206,507 |
| 16: ECTV-WH  L:202,359  G:28,679  N:0  A:0 | 92.8192 IM:187,828  AM:0  MM:5,756  GG:8,520 G?:28,934  NM:187,828  DN:202,359 | 94.9471  IM:192,087  AM:47  MM:6,626  GG:6,582 G?:25,696  NM:192,134  DN:202,359 | 96.6965  IM:190,038  AM:5,636  MM:4,289  GG:4,403 G?:26,672  NM:195,674  DN:202,359 | 99.7554  IM:201,864  AM:0  MM:84  GG:22,346 G?:6,744  NM:201,864  DN:202,359 | 99.8429  IM:202,041  AM:0  MM:43  GG:24,236 G?:4,718  NM:202,041  DN:202,359 | 98.5027  IM:199,329  AM:0  MM:438  GG:21,689 G?:9,582  NM:199,329  DN:202,359 | 98.6262  IM:199,579  AM:0  MM:443  GG:21,218 G?:9,798  NM:199,579  DN:202,359 | 98.5185  IM:199,361  AM:0  MM:457  GG:21,384 G?:9,836  NM:199,361  DN:202,359 | 99.5236  IM:201,395  AM:0  MM:474  GG:20,777 G?:8,392  NM:201,395  DN:202,359 | 98.7512  IM:199,832  AM:0  MM:485  GG:20,953 G?:9,768  NM:199,832  DN:202,359 | 98.4982  IM:199,320  AM:0  MM:454  GG:21,608 G?:9,656  NM:199,320  DN:202,359 | 98.7038  IM:199,736  AM:0  MM:477  GG:21,191 G?:9,634  NM:199,736  DN:202,359 | 98.5926  IM:199,511  AM:0  MM:467  GG:21,307 G?:9,753  NM:199,511  DN:202,359 | 99.9382  IM:202,234  AM:0  MM:50  GG:23,535 G?:5,219  NM:202,234  DN:202,359 | 99.8181  IM:201,972  AM:19  MM:78  GG:24,241 G?:4,728  NM:201,991  DN:202,359 |  |
|  | 1 | 2 | 3 | 4 | 5 | 6 | 7 | 8 | 9 | 10 | 11 | 12 | 13 | 14 | 15 | 16 |

Generated at
14:30:17 (UTC) on 2026-12-14

Command line:
 `/Users/terry/charite/ectv/.venv/bin/fasta-identity-table.py --addZeroes --digits 4 --footer --highlightBest --identityDenominator row --numberedColumns --percent --showAmbiguous --showGaps --showLengths --showNs --showNumerator --showDenominator --color '0.96 #DDD' --color '0.97 #CCC' --color '0.98 #BBB' --color '0.99 #AAA' --htmlFile whole-genome-eir.html --textFile whole-genome-eir.tsv`
