## Supplementary data files for "Orthopoxvirus in a Bronze Age human": README.pdf

### Digital supplement zip file content

This is the README file for the paper *Orthopoxvirus in a Bronze Age human* by Jackson Emanuel, Barbara Mühlemann, Lasse Vinner, Derek Smith, Christian Drosten, Eske Willerslev, Martin Sikora, and Terry C. Jones.

The contents of the zip file containing this README are as follows:

- `alignments`: A directory containing two MAFFT alignments. One is whole genome and the other is the central 102 kb region. The aligned sequences are the 20 used for phylogenetic analysis:

```
C_AA104801.1
ECTV-Shanghai
JQ410350.1
KJ563295.1
KY554976.1
LR812035.1
LT896721.1
MN912466.1
NC_003663.2
NC_004105.1
NC_055231.1
OM460002.1
OPV-RISE254
OPV-Tuscany
OU343113.1
OU343155.1
OU343156.1
OU343157.1
OU343158.1
OU343159.1
```

- `nt-identity-tables`: A directory containing HTML and TSV files with pairwise nucleotide identity for whole genome and the 102 kb central region. All files contain pairwise comparisons between OPV-RISE254, OPV-Tuscany, OPV-Abatino, and 13 ECTV genomes. Files with “ceir” in their names also include matches against four CPXV sequences.

  The following accession numbers correspond to the short IDs of the sequences in the tables:

```
CPXV-BR              NC_003663.2
CPXV-GerMKY          LT896721.1
CPXV-GerMygEK        LR812035.1
CPXV-No-H2           OM460002.1
ECTV-C-Tan-GD01      C_AA104801.1
ECTV-ERPV            JQ410350.1
ECTV-Hampstead       KY554976.1
ECTV-Ishibashi       OU343113.1
ECTV-Mill Hill       OU343156.1
ECTV-Moscow          NC_004105.1
ECTV-MouKre          OU343159.1
```

```
ECTV-Mp1             OU343158.1
ECTV-Mp4             OU343157.1
ECTV-Mp5             OU343155.1
ECTV-Naval           KJ563295.1
ECTV-WH              MN912466.1
OPV-Abatino          NC_055231.1
```

- `BEAST2`: contains the output from running BEAST.

- `OPG-annotations`: TAB-separated value files describing OPG status in 29 OPV.
